# Systematic identification of cell-specific transcription factor activity and binding site mapping in 1644 human ENCODE chromatin accessibility datasets

**DOI:** 10.64898/2026.12.20.770038

**Authors:** Dustin Shigaki, Yunxiao Yang, Nicolas W. L. Eng, Michael A. Beer

## Abstract

Although the activity of regulatory DNA can be predicted with machine learning, identifying functional transcription factor binding sites (TFBS) within specific elements remains a significant challenge. We present a novel algorithm, gkmPWM, to extract TFBS from machine learning models trained on regulatory DNA sequence. We train gkm-SVM models and deep neural networks (DNNs) on the full set of ENCODE 4 chromatin accessibility and TF ChIP-seq data and show that gkmPWM identifies TFBS features predictive of expression and disease impact. While the comparable accuracy of gkm-SVM and DNNs implies that most TF cooperativity depends weakly on spacing and orientation of TFBS, we also introduce a novel gkm-DNN hybrid model which further improves performance. Finally, we generate nucleotide resolution genome-wide maps of predicted TFBS as a resource for future studies of regulatory elements. These features present a systematic combinatorial map of regulatory sequence features which are sufficient to predict cell/tissue-specific enhancer activity across all ENCODE samples, and support a flexible billboard model of enhancer function.

## INTRODUCTION

The tissue and cell specific expression of genes is controlled by *cis*-regulatory DNA elements (CREs) whose activity depends on the occupancy of cell-type specific transcription factor binding sites (TFBS). TF genes are themselves regulated by enhancers, and the TFBS within those TF enhancers specify the wiring of nonlinear gene regulatory networks which control the dynamics of cell-fate decisions, human development, and cellular responses to environmental stimuli. Genetic predisposition to common human disease is largely mediated by variants which alter the activity of these *cis*-regulatory elements (Manolio 2010; Gusev et al. 2014; Maurano et al. 2012). Many machine learning models have been developed to predict these elements (Ghandi et al. 2014a; Alipanahi et al. 2015) and the impact of regulatory sequence variation on chromatin accessibility (Lee et al. 2015) and gene expression (Shigaki et al. 2019). These models can be trained on DNA sequence alone, implying that learning the binding preferences of TFs is sufficient to accurately determine *cis*-regulatory activity (Ghandi et al. 2014a; Lee et al. 2015). However, in order to achieve high predictive power, these models must be complex enough to learn the binding preferences (or motifs) of multiple TFs, making it difficult to interpret predictive features. For example, support vector machines trained on gapped k-mer counts (gkm-SVM) require ∼10^6^ gapped k-mers to achieve high performance. Deep neural networks use even more parameters in multiple complex network layers and filters, where identifying the TFBS motifs learned by the models is more challenging, and can be more computationally intensive than training the model. Further investigation and interpretation of enhancer function requires reliable predictions of the locations of TFBS within the elements. While position weight matrix (PWM) models are compact and interpretable representations of TFBS, they are often experimentally derived from the strongest binding sites, and perform poorly relative to gkm-SVM and DNN models when predicting genomic TF binding (Yan et al. 2021; Patel and Hughes 2021). To better understand the mechanisms of enhancer activity, it is necessary to develop methods to extract TFBS motifs from complex machine learning models and map their multiple occurrences in promoters and enhancers.

An alternative and frequently used approach to identify TFBS is to build PWMs from a set of selected binding sites enriched in sequences of shared biological activity (e.g. cell specific ATAC-seq peaks or TF ChIP-seq peaks) (Heinz et al. 2010; Karnik and Beer 2015). This approach, exemplified by HOMER (Heinz et al. 2010), has been quite successful, and identifies many of the relevant factors. A downside of using enrichment is that it is unclear which binding sites are sufficient to predict the sequences, and it is difficult to assess the importance of weakly enriched TFBS. This is where discriminative machine learning can identify more compact sets of predictive TFBS and their quantitative contributions to the cis-regulatory elements in a specific cell/tissue type.

Here, we present gkmPWM, a method to computationally construct TFBS features through gapped k-mers. We demonstrate that gkmPWM, paired with gkm-SVM, is more sensitive and robust than other frequently used methods, and we extract TFBS from the full set of ENCODE ATAC/DNase/ChIP-seq datasets to learn cell-specific patterns of TFBS occurrences. We show that these combinations of TFBS are sufficient to predict the cell/tissue type of the experimental sample. We also present a method to map these TFBS to specific locations at nucleotide resolution within regulatory sequences. We systematically compare the predictive performance of gkm-SVM and DNNs on the entire set of ENCODE chromatin accessibility and TF ChIP-seq data. Lastly, we provide interactive and visually accessible genome-wide maps of the predicted TFBS in all ENCODE cell/tissue types.

## RESULTS

### Interpreting machine learning models with gapped k-mers

Sequence feature importance in a machine learning model is contained in the parameters of the decision function which predicts the score or class of each sequence. The principal idea behind the gkmPWM algorithm is to find the TFBS features which most accurately reproduce the decision function of the machine learning model. Our basic approach for extracting sequence features from a machine learning model is outlined in **Fig. 1a**, which can be applied to gkm-SVM or DNNs. As described previously (Shigaki et al. 2019; Beer et al. 2020), we begin with an experimentally defined positive set of putative CREs (e.g., ATAC-seq peaks in a tissue), and generate a GC and repeat matched negative set sampled from regions of the genome with low signal. This removes the influence of common repeats and GC content on the models. We then train gkm-SVM, a support vector machine that uses gapped k-mer counts as features, to classify the positive and negative sequences. The output of gkm-SVM is a weight vector which assigns a predictive value to each gapped k-mer. Gapped k-mers with large positive weights are predictive of the positive set, and large negative weights are predictive of the negative set (**Fig. 1a**). Gapped k-mers with large positive weights map to the binding sites of active TFs. One can usually recognize many TFBS by sorting the largest positive weights and exhaustively searching this list. However, due to the large number of gapped k-mers, it is impractical to identify all TFBS learned by the model from manual inspection of the gapped k-mer weight vector (**Fig. 1b**). Furthermore, it is non-trivial to combine these gapped k-mers to construct TFBS models. To overcome these difficulties, we developed gkmPWM, a computational method that efficiently extracts TFBS from machine learning models.

**Figure 1.**
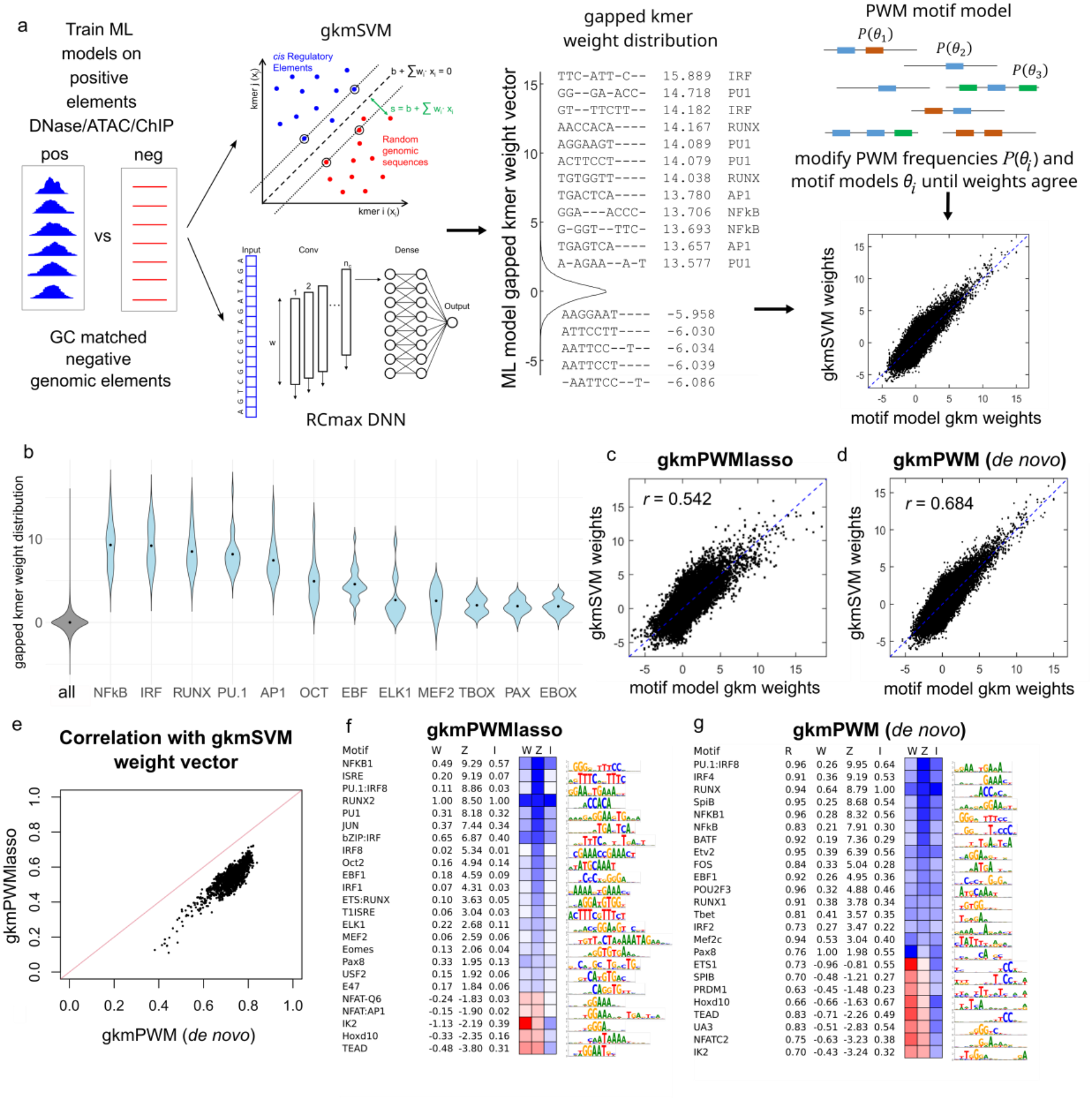
Overview of training gkm-SVM and extracting TFBS with gkmPWM. **(a**) A set of positive sequences are trained against matched background with gkm-SVM or a deep neural network (*e.g*, RCmax). Both models can be used to generate gapped kmer weights, and gapped k-mers in the positive tail of the distribution map to TFBS. PWM models and frequencies are learned to reproduce these weights. The weights of the top 30 gapped-kmers matching each PWM are shown in **(b)**. To extract TFBS learned by the model, we developed gkmPWMlasso and gkmPWM *de novo*, which find the combination of PWMs that produces an expected gapped k-mer distribution as close as possible to that learned by the gkm-SVM model. The correlation of gapped k-mer weights for gkmPWMlasso is shown in **(c)** which uses a known list of motifs. The correlation of gapped k-mer weights for gkmPWM *de novo* is shown in **(d)** which generates *de novo* motifs. **(e)** The *de novo* motifs from gkmPWM fit the gkm-SVM weight vector better than gkmPWMlasso over 1644 DNase/ATAC-seq distal enhancer models. Results from a model trained on distal GM12878 DNase peaks are shown in **(f)** using known motifs and **(g)** using *de novo* motifs. *W* is the estimated frequency of the PWM. *Z* is mean weight of the top gapped kmers for the given PWM, in units of standard deviation (z-score). *I* is the increase in error when the PWM is removed from the list. *R* is the correlation of each PWM learned by gkmPWM to a known motif. Color scales match respective columns to the left.

The fundamental idea of gkmPWM is to find the set of PWMs, and their frequencies of occurrence in the positive set sequences, that would generate the observed gapped-kmer weights of the gkm-SVM model, as shown schematically in **Fig. 1a**. We developed two versions of this method. One method, gkmPWMlasso, uses a fixed set of known PWM motifs. In this case, gkmPWMlasso learns the frequency of motif occurrence (*P*(*θ_i_*), the average number of times that the PWM *θ_i_* occurs per sequence). The second method, gkmPWM *de novo*, additionally modifies the motifs themselves, by learning the frequencies of A, C, G, and T at each position of the PWM matrix models, while simultaneously adjusting the frequencies of occurrence of each motif. Both algorithms calculate the expected gapped-kmer weight distribution that arises from embedding the PWMs in background genomic sequences (Methods). The algorithms learn the optimal frequency parameters by minimizing the error between the expected gapped k-mer weight vector generated by the motif model and the observed gapped k-mer weight vector from the trained gkm-SVM model (**Fig. 1acd**).

When using a list of known motifs, we use LASSO regression to extract a compact description of the model weight vector, whose tails typically have strong evidence for ∼10-15 known motifs (**Fig. 1b, f**). We refer to this method as gkmPWMlasso, and the agreement between gkm-SVM weights and those generated by gkmPWMlasso are shown in (**Fig. 1c**, *r*=0.542) for a gkm-SVM model trained on GM12878 DNase-seq distal enhancer accessible peaks (>2kb from an annotated Transcription Start Site (TSS), see Methods). When we simultaneously modify the PWMs and their frequencies of occurrence, we use Lagrange minimization (Methods and **Supplementary Note**). Lagrange minimization is a method to optimize a function under constraint. In our case we are optimizing PWM matrices under the constraint that the probabilities in each column sum to one and are each between 0 and 1. This approach is a convex optimization problem which implies exactly one minimum and guarantees fast convergence. We call this *de novo* method gkmPWM, and for the same GM12878 dataset, *de novo* motifs achieve higher correlation with the gkm-SVM weight vector (**Fig. 1d**, *r*=0.684). The overall fit increases with the parameter, *m*, the number of motifs reported, until saturating between *m*∼20-30 (**Supplemental Fig. S1a**). In addition to being able to find novel motifs, the primary advantage of gkmPWM *de novo* over gkmPWMlasso is that gkmPWM *de novo* more closely matches the gkm-SVM weight vector than gkmPWMlasso for all ENCODE DNase-Seq and ATAC datasets (**Fig. 1e**). Thus, while gkmPWMlasso and gkmPWM usually detect similar motifs, the differences between the known and gkmPWM *de novo* PWMs are quantitatively important for predicting the impact of variants. The detected motifs for GM12878 for both gkmPWMlasso and gkmPWM *de novo* are shown in **Fig. 1f** and **Fig. 1g** (see note on motif naming, Methods). We quantify the inferred activity of each motif with two related scores: *W* is the regression weight of the PWM and reflects the binding site’s frequency in the positive peaks. *Z* is the mean weight of the top gapped kmers matching the given PWM, in units of standard deviation (z-score). A third score, *I*, is a measure of motif redundancy in the extracted motif list, and is the increase in error when each PWM is individually removed from the list. Both gkmPWMlasso and gkmPWM methods are capable of learning not just the most strongly enriched motifs (AP1, NF-kB, RUNX1, PU1, and IRF), but also more weakly enriched co-factor TF motifs such as MEF2, EBF, Pax5, and Oct1/2, each with documented B-cell roles (Boller and Grosschedl 2014; Herglotz et al. 2016; Corcoran et al. 1993). *De novo* motifs more accurately describe the gkm-SVM weight vector, likely due to known motifs often being derived from and biased toward the strongest affinity binding sites. Except when needed for clarity, from this point on we will refer to the *de novo* method as gkmPWM.

### gkmPWM has stronger sensitivity than other motif extraction methods

We systematically compared gkmPWM to HOMER (Heinz et al. 2010) and tfmodisco-lite (Avsec et al. 2021b), popular motif finding tools. We created synthetic motif learning tasks of varying difficulty, inserting a set of motifs (**Fig. 2a**) with varying seeding frequency and combinatorial complexity (Methods, **Supplemental Fig. S1bc**). To assess each method, we report the correlation of the closest detected motif to each seeded motif. As shown in **Fig. 2b-e**, gkmPWM usually recovers more seeded motifs (higher correlation) than HOMER or tfmodisco-lite, especially when the motifs are seeded at low frequency. HOMER struggled to learn longer motifs such as CTCF and PU.1, while tfmodisco-lite consistently had difficulty learning RUNX1, NFY, ETS, and NFKB, all of which are shorter motifs (**Fig. 2e**).

**Figure 2.**
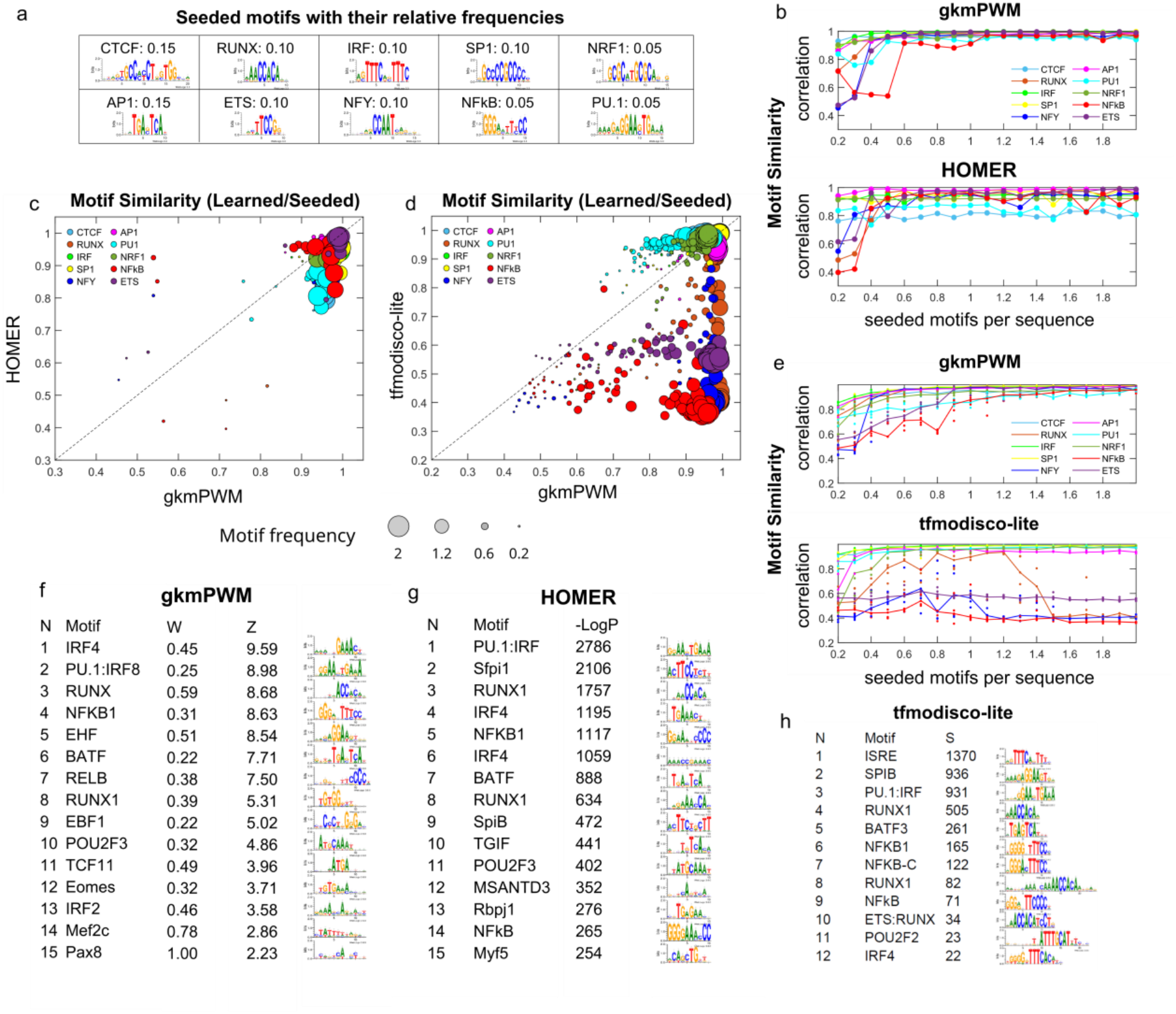
**gkmPWM has higher sensitivity to detect TFBS than alternative methods on synthetic and real datasets**. To compare to other PWM detection algorithms, we created synthetic sequences by inserting TFBS generated by PWMs into human genomic background. **(a)** When comparing to HOMER and tfmodisco-lite, we used 10 motifs with non-uniform motif frequencies to simulate real DHS data. **(b)** Performance of gkmPWM versus HOMER for learning motifs seeded at different frequencies (motifs per sequence). **(c)** Motif specific performance of gkmPWM and HOMER from (b). The size of the marker indicates the number of motifs per sequence, which reflects the difficulty of learning binding sites. HOMER does well, but learns only a portion of long motifs (CTCF, PU.1). **(d,e)** Comparison of gkmPWM and tfmodisco-lite shows that tfmodisco-lite is less sensitive for motifs with low seeded frequency and shorter length. On real lymphoblastoid data, we show motifs learned from gkm-SVM trained on distal GM12878 DHS peaks: **(f)** gkmPWM ranked by gkmPWMlasso weight, W, **(g)** HOMER, ranked by p-value, and **(h)** tfmodisco-lite ranked by S, number of seqlets. gkmPWM detects known lymphoblastoid motifs missed by HOMER and tfmodisco-lite (e.g. EBF1, MEF2).

We next applied all three methods to real DHS (DNase I Hypersensitive Site) distal enhancers from the lymphoblastoid cell line GM12878 (**Fig. 2f-h**). All models learn a subset of similar motifs, but HOMER and tfmodisco-lite do not detect the full set of motifs learned by gkmPWM *de novo*, all of which have literature and ChIP-seq support for being relevant in B-lymphoblasts (Boller and Grosschedl 2014; Herglotz et al. 2016; Corcoran et al. 1993). HOMER and tfmodisco-lite miss both EBF1 (Early B-cell Factor) and MEF2. All models detect some redundant motifs, which gkmPWM identifies with a low I score.

### gkmPWM motif features identify distinct patterns of TF binding in *cis* regulatory elements

We next applied gkmPWM to detect sequence features predictive of chromatin accessibility, TF binding, and enhancer activity in all tissue and cell-type datasets generated by ENCODE, and show that gkmPWM extracts features sufficient to characterize each cell/tissue type. We trained gkm-SVM models on all ENCODE(Moore et al. 2020; ENCODE Consortium 2026) DNase-seq (Meuleman et al. 2020; Vierstra et al. 2020; Thurman et al. 2012; ENCODE Consortium 2012; Roadmap Epigenomics Consortium et al. 2015), ATAC-seq (Buenrostro et al. 2013), and ChIP-seq (Partridge et al. 2020; Reddy et al. 2012) datasets. When training on chromatin accessibility datasets, we train separate gkm-SVM models on distal enhancer peaks (>2kb from TSS) and promoter peaks (<2kb from TSS, see Methods). We clustered the 1644 chromatin accessibility datasets by peak signal, into 53 tissue and cell-type specific clusters (**Fig. 3a**). We then clustered these datasets using their respective distal enhancer gkm-SVM model weight vector, which largely reproduces this clustering (**Fig. 3b**), demonstrating that the distal enhancer gkm-SVM weights are detecting TFBS whose differential activity is driving the cell/tissue differences in chromatin landscape. We then extracted 30 motifs from each dataset’s gkm-SVM model using gkmPWMlasso. We used only the extracted motifs in the clustering of (**Fig. 3c**), showing that the compact gkmPWMlasso motif sets are sufficient to distinguish the tissue or cell-type of each sample, and provide an interpretable and quantitative summary of each gkm-SVM model. Motifs extracted from promoter models were unable to preserve the cell-type clustering (**Supplemental Fig. S2a**). Cross-fold validation (CV) performance of all gkm-SVM models was high (median promoters = 0.933, distal = 0.897, ChIP-seq = 0.907, **Fig. 3d**). An interactive 3D map of the datasets is available at http://beerlab.org/gkmwtvec.

**Figure 3.**
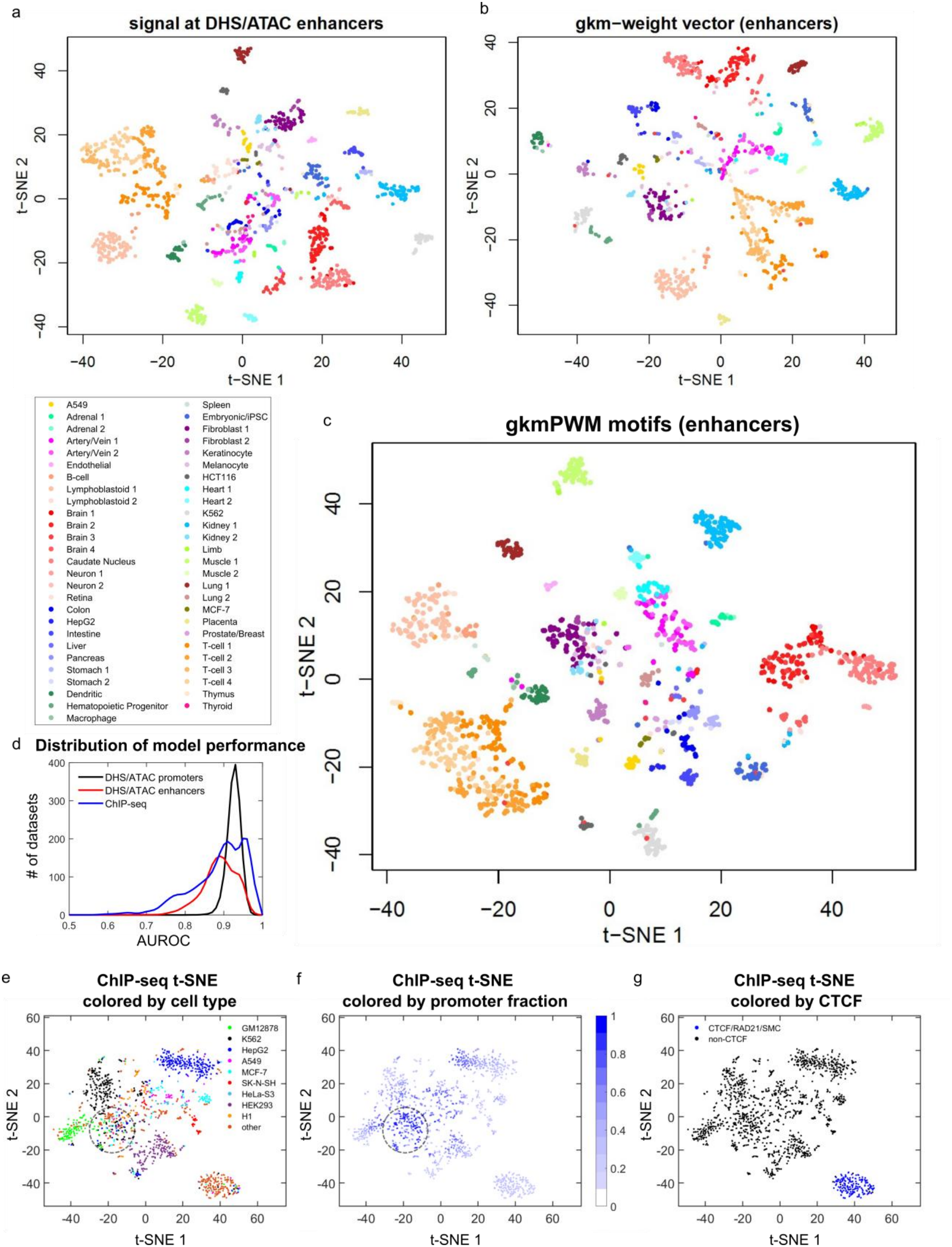
gkmPWM motif features correctly cluster similar ENCODE chromatin accessibility datasets and identify three distinct patterns of TF binding. We trained gkm-SVM models on 1270 DNase-seq, 374 ATAC-seq, and 2879 TF ChIP-seq ENCODE datasets. TSNE plots of DNase/ATAC-seq datasets using **(a)** DNase/ATAC-seq signal, **(b)** gkm-SVM k-mer weights, or **(c)** gkmPWMlasso motifs as features are all are consistent with cell/tissue cluster labels using chromatin accessibility signal. **(d)** gkm-SVM models trained on TF ChIP-seq, distal, or promoter DNase and ATAC-seq peaks all typically have high test set AUROC. **(e-g)** Show TSNE plots of ChIP-seq datasets using gkmPWMlasso motifs as features. There are three distinct types of clusters: cell-type dependent binding, cell-type independent binding, and promoter binding TFs (indicated by the dashed grey circle), Most TF ChIP-seq sets cluster by their cell-type, and are grouped into clusters of a single color in **(e)**, indicating combinatorial genomic occupancy dependent on cell-specific co-factors. In contrast, two clusters contain multiple cell-types (colors). One of these are mostly promoter TF motifs, highlighted by promoter fraction in **(f).** The other cell-type independent cluster consists of CTCF and cohesin (SMC3/RAD21) **(g).**

### TFs that target promoters and loop anchors bind independent of cell-type

We also clustered ENCODE TF ChIP-seq datasets using the gkmPWMlasso learned motifs. Most of the TF datasets clustered by their cell-type (**Fig. 3e**) (clusters of similar color), but there were two noticeable exceptions. One cell-type variable region (dashed circle, **Fig. 3f**) has a high promoter content and contains promoter specific TFs (discussed in the next section). The second variable region contains ChIP-seq for CTCF or cohesin subunits (RAD21, SMC1, SMC3) (**Fig. 3g**). Strong CTCF binding occupancy is mostly independent of cell type, but there is cell type specific variability in weaker CTCF peaks (Yang and Beer 2026). For promoter TF datasets, and for CTCF and cohesin datasets, the same motifs were extracted, independent of the cell-type of the experiment, while outside of these datasets, the motifs learned were cell-type dependent, indicating that TF binding locations are modulated by the activity of cell-specific cofactors.

### Transcription factor motifs in distal accessible regions are predictive of the cell-type

To more quantitatively assess the ability of gkmPWM features to predict cell type, we binarized the motif features and generated a Naïve Bayes (NB) classifier to predict the assigned cluster of each distal enhancer and promoter dataset using only gkmPWM derived motifs as features, using 5-fold CV sets. The combinations of features extracted from enhancer models (**Fig. 4a)** vary dramatically across cell/tissue types, while features extracted from promoter models (**Fig. 4b**) are much more uniform. The NB classifier was able to correctly classify 97% of the enhancer datasets correctly using only the gkmPWM *de novo* motifs. To reduce redundancy in the learned motifs, we iteratively removed the 10% least frequently learned motifs. The NB classification performance is consistently high until the total motif set is reduced to approximately 70 motifs (**Fig. 4c**), at which point the average number of motifs per cluster is about 8 motifs (**Fig. 4d**). The activity (**Fig. 4a**) of this compact set of ∼70 distal enhancer TFs is sufficient to distinguish the cell/tissues in our collection from each other, and shows that most human distal enhancer peaks are specified by a relatively small number of TFs, with some combination of the 8-10 core TFBS instances driving each accessible peak. Notably, some of the features in **Fig. 4a** have negative weight, and are cell-type specific repressive TFBS (TEAD, Zbtb7a, ZEB1, and the UA3 motif bound by GLI family members) (Craene and Berx 2013; Vandewalle et al. 2008; Lex et al. 2022, 2020; Liu et al. 2021).

**Figure 4.**
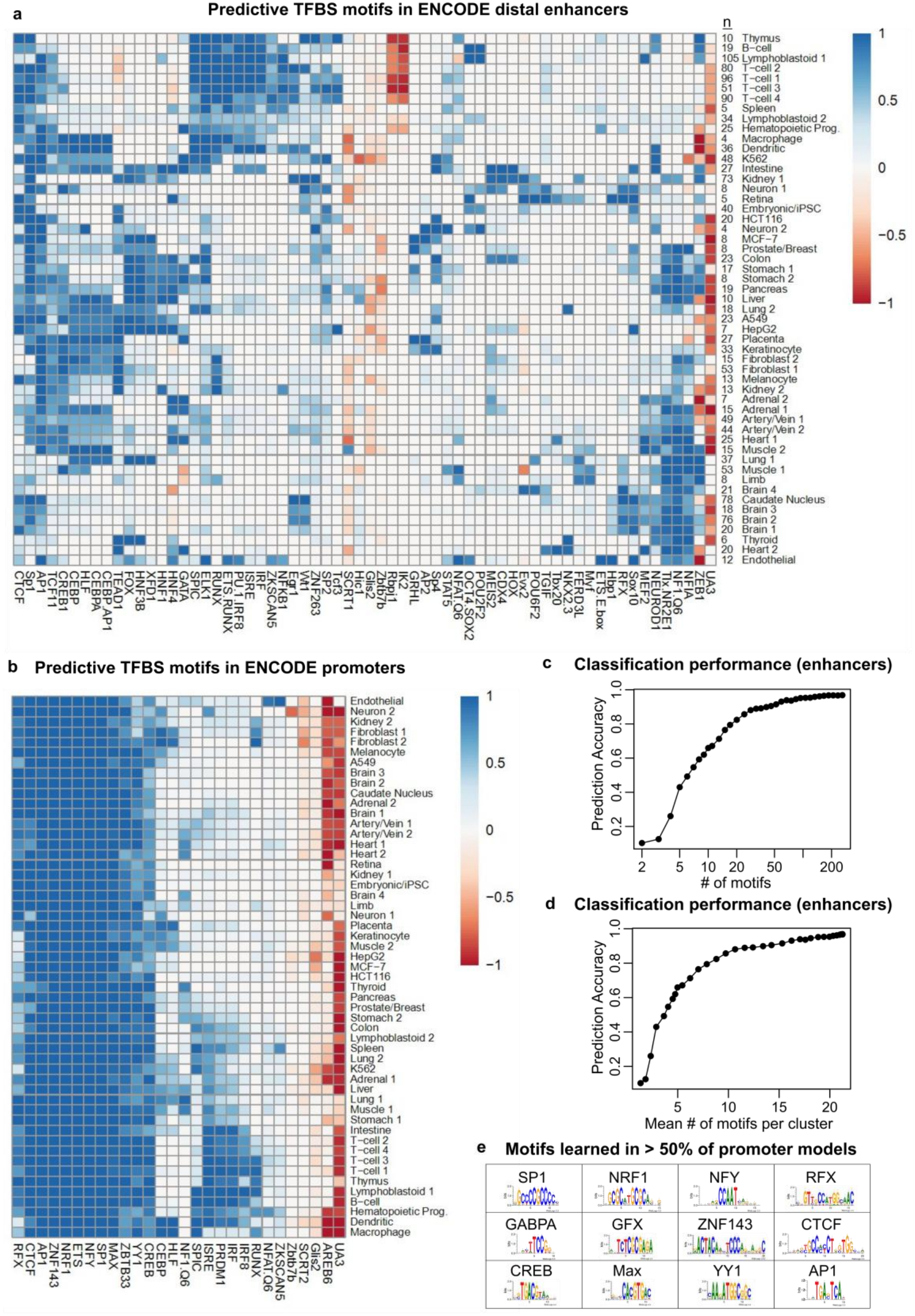
Distinct combinations of TFBS learned from distal enhancers are sufficient to predict cell-type, but promoter motifs are cell-type independent. We trained a distal enhancer and a promoter Naïve Bayes classifier using gkmPWM motifs as features to predict the cluster label from Fig. 3a. **(a)** The Naïve Bayes frequency matrix of each cluster (n = 53) and the most frequent motifs in distal enhancer datasets (# motifs = 64). **(b)** The Naïve Bayes frequency matrix for promoter datasets. **(c)** The performance of predicting the correct cluster assigned to each dataset by using a Naïve Bayes classifier with gkmPWM motifs as features. Distal enhancer motifs are able to classify 97% of the datasets correctly. **(d)** Performance as a function of learned motifs per cluster. **(e)** Most promoter motifs are detected in the majority of DNase/ATAC-seq promoter models.

We next perform the same analysis on the promoter DNase/ATAC-seq datasets. As expected, promoter activity and promoter regulatory vocabulary varies little across cell types, and the predictive performance is weaker than for distal enhancers (**Supplemental Fig. S2b,c**). This disparity (compared to enhancers) can be explained by the fact that very similar motifs are extracted from the vast majority of DNase/ATAC-seq promoter sets and are thus not predictive of any cluster (**Fig. 4b,e**). This is consistent with the high gkm-SVM weight vector correlation of all promoter models, especially compared to distal enhancer models (**Supplemental Fig. S2e**). In a previous study, we found that promoter models trained on any tissue/cell-type were equally predictive of saturation mutagenesis assays (Shigaki et al. 2019). Further, ChIP-seq sets with high promoter content clustered together in **Fig. 3f**. This analysis shows that human promoters are generally accessible across multiple cell-types and share a promoter specific regulatory vocabulary comprised of a relatively small set of TFBS (**Fig. 4e**).

To summarize, our analysis of 1644 ENCODE chromatin accessibility and 2879 ChIP-seq experiments shows that the majority of the strongest chromatin accessible and TF bound peaks fall into three classes of regulatory elements:

1. Distal cell-specific enhancers contain distinct sets of 8-10 TFBS which occur in combinations whose activity is sufficient to distinguish the cell-type.
2. Promoters contain similar promoter TF motifs and are active across multiple cell types.
3. CTCF (and cohesin) bound peaks contain CTCF motifs and are largely cell-type independent (**Supplemental Fig. S2f**).

### Mapping gkmPWM motifs onto enhancers and promoters at nucleotide resolution

Having identified the active TFs in a cell type, an important practical application is to identify the TFBS within a given enhancer sequence. Sequence-based models have been shown to be moderately successful in predicting variant effects on expression and accessibility (Alipanahi et al. 2015; Lee et al. 2015; Shigaki et al. 2019; Beer 2017; Kreimer et al. 2017; Kircher et al. 2019; Zhou and Troyanskaya 2015; Gate et al. 2018). Evaluation of these models is especially informative when blind predictions are evaluated by independent assessment (Shigaki et al. 2019; Kreimer et al. 2017; Jain et al. 2024). Though these evaluations are quantitative, interpreting methods like deltaSVM and DNNs is difficult because variants with large effects on expression do not always clearly map to a single disrupted TFBS. PWM scoring requires an arbitrary score threshold, and TFBS often occur by chance. gkmPWM can overcome these difficulties since it reduces the list of motifs to those most predictive of overall regulatory element activity.

To make TFBS predictions within enhancers at nucleotide resolution, we developed a method (mapTF) to identify gkmPWM motifs within sequences that incorporates predictive information from gkm-SVM (Methods). We use a Markov chain to find the TFBS instances (0 or 1) which maximize the probability that each sequence was generated by a combination PWMs, using the gkm-SVM weight vector (**Fig. 5a**). In this way, mapTF finds the highest scoring set of non-overlapping TFBS predictions within each DHS or ATAC peak.

**Figure 5.**
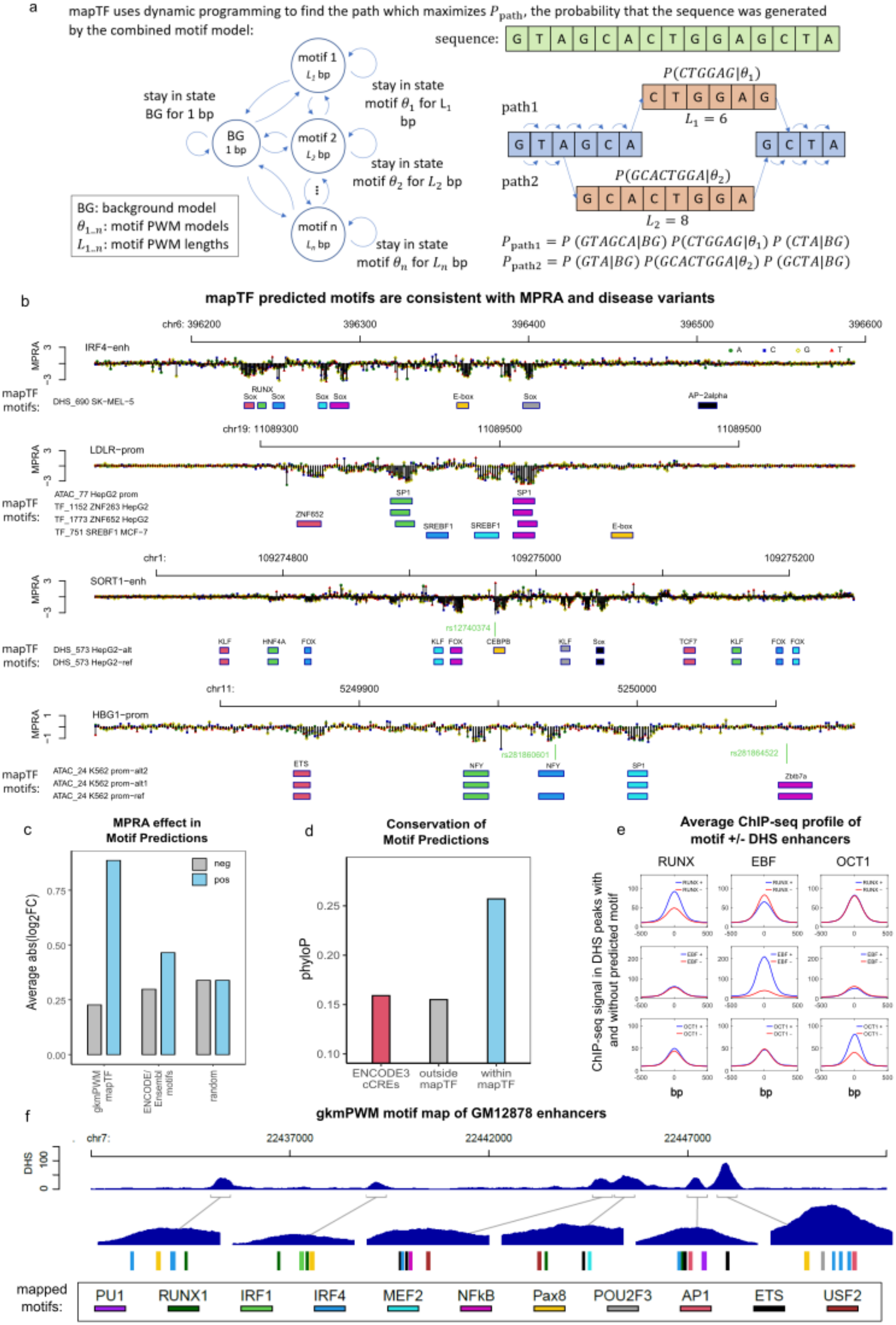
Mapped gkmPWM TFBS are predictive of TF binding in MPRA and ChIP-seq. **(a)** Overview schematic of mapTF algorithm, which uses dynamic programing to maximize the probability that the mapped PWM models generated the observed sequence. **(b)** mapTF motif prediction positions align with regions of large MPRA effect. Known disease associated SNPs within these intervals also alter the mapTF motif predicted for the disrupted TFBS. Models and sequences used (ref/alt) for each mapTF track are indicated at left. **(c)** For the elements tested in (b), bases within mapTF motif predictions (pos) have larger MPRA average expression change (abs(log_2_FC)) than positions outside mapTF predictions (neg) compared to other motif predictions or random controls. **(d)** Genome wide, mapTF predictions are more conserved than flanking regions of accessible peaks. **(e)** Average ChIP-seq profiles of motif positive DHS peaks against motif negative DHS peaks. **(f)** An example of predicted TFBS locations in a representative GM12878 DHS peak in an intron of STEAP1B.

### mapTF predicts variant impact in saturation mutagenesis assays

To assess the mapTF predictions, we utilize saturation mutagenesis data (Kircher et al. 2019) of disease associated promoters and enhancers. In (**Fig. 5b**) we compare mapTF predictions to Massively Parallel Reporter Assay (MPRA) expression impact in two enhancers (IRF4 and SORT1) and two promoters (LDLR and HBG1) with the clearest MPRA signal from (Kircher et al. 2019). In each case, mapTF predicts motif locations which align with TFBS scale (∼10bp) regions where clusters of mutations reduce reporter expression. For each element, we generated mapTF predictions using a gkm-SVM model trained on promoter or enhancer peaks from the cell-type of the MPRA experiment (SK-MEL-5 for IRF4, HepG2 for SORT1, and K562 for LDLR and HBG1). The mapTF predictions on the hg38 reference sequence are shown in boxes below each saturation mutagenesis track. For SORT1 and HBG1, we also generated mapTF predictions in sequences containing SNPs known to alter TF binding and cause disease. In the SORT1 enhancer, rs12740374 (green) is a G->T mutation that introduces a C/EBP binding site (Musunuru et al. 2010), increases expression in MPRA, and generates a mapTF binding site prediction for C/EBP which is absent when scoring the reference sequence (HepG2-alt vs HepG2-ref). Similarly, several mutations in the HBG1 promoter are associated with increased expression of HBG1 and Hereditary Persistence of Fetal Hemoglobin (HPFH) (Wienert et al. 2018). We show mapTF predictions in the HBG1 promoter for the reference and altered sequences containing rs28186061 and rs28164522. rs28186061 is a C->G mutation that disrupts an NFY binding site (Motum et al. 1994), present in mapTF predictions for K562-alt1 but absent in K562-ref. This NFY binding site is the target of HBG1 repression via BCL11a (Martyn et al. 2018), so while disruption of this binding site generally decreases expression in MPRA, its disruption increases HBG1 expression in HPFH patients. rs28164522 is a G->A mutation which disrupts a ZBTB7a repressive binding site (Martyn et al. 2018; Liu et al. 2021), and is also associated with HPFH (Amato et al. 2014; Wienert et al. 2018). In the HPFH sequence (K562-alt2) the repressive ZBTB7a binding site is not predicted by mapTF, while it is predicted with the other two sequences (K562-ref and K562-alt1), consistent with upregulation of HBG1 expression in the rs28164522 mutant allele. A higher resolution comparison of the MPRA experiments and mapTF predictions from DHS HepG2 cells in the SORT1 enhancer are shown in **Supplemental Fig. S2g**. The top two tracks show the mapTF predictions for ref and alt alleles of rs12740374. To quantify the agreement between predictions on the four elements shown in **Fig. 5b**, in **Fig. 5c** we compare the average MPRA signal change (abs(log_2_FC)) at each base within (pos) and outside of (neg) motif predictions, which shows that mapTF is more predictive of expression change than other TFBS predictions (Kircher et al. 2019; Kheradpour and Kellis 2014) or random controls. Further illustrative examples of mapTF predicted state (motif vs BG) on the human SNCA enhancer (McClymont et al. 2018) and sequence variants are shown in **Supplemental Fig. S3**. On the WT enhancer, mapTF predicts an Otx/Pitx motif (**Supplemental Fig. S3a**) which is disrupted by the Parkinson’s disease associated SNP rs2583969 (**Supplemental Fig. S3b**). To demonstrate the sensitivity of mapTF, we introduce a hypothetical 3bp inversion introducing an Otx/Pitx motif in (**Supplemental Fig. S3c**).

### mapTF predicts the ChIP-seq signal for the appropriate cell-type

Although distal enhancers evolve rapidly (Oh and Beer 2024), our fine-scale mapTF predictions are more enriched for conservation across vertebrates than ENCODE3 cCREs (Moore et al. 2020) or regions outside of mapTF predictions (**Fig 5d**, Methods). We next evaluate whether mapTF motifs are directly predictive of TF ChIP-seq data in GM12878, where we have TF binding data for six factors with motifs identified by gkm-SVM: RUNX1, EBF, OCT1, JUN (AP1), RELA (NFkB), and GABPA. We trained a GM12878 distal enhancer model, extracted motifs, and then mapped those motifs to the top 10,000 distal DHS peaks using mapTF. TF ChIP-seq signal in the mapTF predicted peaks for each factor (TF pos) is stronger than DHS peak regions lacking a mapTF motif prediction (TF neg) (**Supplemental Fig. S2h**), normalized to the peak signal. Thus, the mapTF motif predictions are correlated with an increased ChIP-seq signal at those locations, and the mapped motifs are also predictive of peak class (Methods, **Supplemental Fig. S2i**). The off-diagonal elements do not show ChIP-seq signal enrichment (**Fig. 5e, Supplemental Fig. S4a**). The ChIP-signal enrichment for these six TFs is summarized in **Supplemental Fig. S4b**, showing that mapTF predictions detect slightly more enrichment than known motifs with fixed score cutoff.

### mapTF predictions support a cooperative billboard model of distal enhancer regulatory logic

The average number of mapped gkmPWM motifs per DHS/ATAC peak is five (4.9±1.9) (**Supplemental Fig. S4c**), which is consistent with a biophysical model of cooperative TF binding in competition with nucleosomes (Mirny 2010). Matched negative 300bp sequences have fewer predicted motifs (2.4±1.6), and the distributions are distinct enough from positive sequences that an SVM using mapTF TFBS predictions as features can classify enhancers vs. non-enhancers in all DHS/ATAC experiments with a median AUROC=0.86, only slightly below 0.89 for gkm-SVM. For two mapTF motifs that occur within the same distal enhancer element, their distance distribution is only modestly enriched for nearby (<40bp) spacing between motifs, compared to random (**Supplemental Fig. S4d-f**), and the distance distribution (**Supplemental Fig. S4f**) is consistent with a mild preference for nearby spacing (or motif clustering), but is not consistent with a global prevalence of rigid spatial constraints or periodic spacing, which has been previously observed for a minority of specific TFs and for some promoters (Avsec et al. 2021b; Lee et al. 2011). When we find more rigid spacing constraints in distal enhancers, they are rigid spatial constraints within a single PWM for a TF heterodimer, such as PU.1-IRF or NFkB-p65 in **Fig. 2f**, or homodimers such as estrogen receptor binding sites (ERE) or GRHL2 in MCF-7 (ATAC_88), which both gapped-kmers and single PWMs can resolve. Outside of these dimer motifs, overall, we see no evidence for stereotypic combinatorial constraint. Also, the co-occurrence of specific pairs of mapTF predictions within peaks is comparable to the null distribution of motif co-occurrence when motifs are randomly shuffled among all peaks (**Supplemental Fig. S4h**, Methods). Thus, we do not find evidence that specific combinations of TFBSs are strongly favored within enhancers of the same cell-type, and our modelling is more consistent with a model that treats all TFs as roughly equivalent, and argues against a “pioneer” and a non-pioneer class of TFs (Hansen et al. 2022). We note that mapTF is mapping motif instances within distal enhancer peaks, and the predictive accuracy is coming from learning improved PWMs. These PWMs are simply mapped to the actual genomic sequences, thus, the mapTF predictions could have detected preferred spatial or stereotypic constraints between the TFBS in the genome if they existed, even if gkm-SVM cannot resolve the effects of spatial constraints directly in its scoring function. While the mapTF predictions show clustering of TFBS at the ∼300bp scale (enhancer peaks have higher motif density than non-peaks, and this clustering distinguishes enhancers from non-enhancers), the mapTF predictions do not show evidence of strong inter-motif spatial preferences within the ∼300bp enhancers, since actual and shuffled motifs within peaks have similar inter-motif distance distributions. Our findings thus support a billboard combinatorial model with only slight enrichment for flexible inter-motif spatial constraints (Arnosti and Kulkarni 2005) much more strongly than they support an enhanceosome model with rigid TF spatial constraints (Arnosti and Kulkarni 2005).

In the supplemental data at https://www.beerlab.org/gkmpwm and https://www.beerlab.org/gkmpwm/expt_table.html (**Supplemental Fig. S5a**) we provide mapTF predictions of binding sites (**Supplemental Fig. S5b**) for all 1644 DNase/ATAC-seq datasets and as interactive tracks using the IGV genome browser(Robinson et al. 2023) (**Supplemental Fig. S5c**). Example browser tracks are shown in **Fig. 5f** for multiple peaks in an intron of STEAP1B on chr7.

### Comparisons of linear SVM and non-linear DNN sequence-based models

#### 1. Development of a neural network optimized to detect cell-type specific features

Over the past several years, many nonlinear DNN models have been developed to relax the linearity assumption and to potentially detect complex spatial constraints (Zhou and Troyanskaya 2015; Alipanahi et al. 2015). When we have applied DNNs to chromatin accessibility data, we find that DNNs consistently predict class well, but occasionally fail to detect known and disease relevant motifs (Beer 2017). Here, we have presented gkmPWM, a method to interpret and identify TFBS within gkm-SVM and DNN models by robustly extracting PWMs, which utilizes linearity and achieves high sensitivity in recovering motifs. This tool provides an avenue to systematically compare the predictive power and motif detection sensitivity of alternative ML approaches. It is widely assumed that nonlinear DNN models will outperform linear models, but it is also acknowledged that they require more data to train. We hypothesize that there can often be too few active cell-type-specific distal enhancers in a given cell/tissue to optimize a DNN to the point where it detects all relevant motifs. While DHS/ATAC samples can sometimes detect over 100k accessible peaks, only a fraction of these are distal enhancers. Meanwhile, it is not clear that all weakly accessible peaks are functional. The ENCODE 4 compendium of chromatin accessibility data, encompassing a diverse range of samples, allows us to systematically assess this hypothesis. For a first pass comparison, we compared gkm-SVM to an in-house DNN model that is inspired by DeepSEA (Zhou and Troyanskaya 2015). We optimized model architecture and training regularization to achieve competitive performance for training on a single experiment, rather than 919 experiments simultaneously, and using 300bp input, rather than 1000bp (Methods). We call this model RCmax, because it first convolves both the forward and reverse-complement sequence and then sends the position-matched maximum of their scores to the next network layer, accounting for TFBSs that may occur in either orientation. The forward and reverse complement sequences represent the same double stranded molecule, so this loses no biological information, while reducing parameters.

#### 2. gkm-SVM and DNNs perform similarly but differ in sensitivity to detect TFBS features

We compared the performance of gkm-SVM and RCmax on all ENCODE 4 DNase-seq and ATAC-seq data, using the same distal enhancer training and test sets (Methods), and observed that RCmax performs similarly to gkm-SVM on most datasets (**Fig. 6a**), which implies that learning rigid TFBS spatial constraints is not required for high performance, consistent with other reports that gkm-SVM and DNNs have similar overall accuracy (Patel and Hughes 2021; Krützfeldt et al. 2020). This is consistent with previous observations that nonlinearity, introduced by a radial basis function (rbf) kernel, does not improve gkm-SVM performance (Lee 2016). To directly confirm the models’ ability to detect rigid spatial and orientation constraints, we generated synthetic test sets where class was only determined by spacing or orientation of two seeded motifs (**Supplemental Fig. S6a**). Only RCmax can detect spacing constraints if the motifs do not overlap, and gkm-SVM can only detect orientation constraints if some kmers can span the motif pair. These test results are added as green points (pos, co-ori) on **Fig. 6a**, and indicate how strongly a DNN could outperform gkm-SVM if rigid grammar were to dominate the ENCODE data. The fact that DNN and gkm-SVM perform comparably on most of the data suggests that learning combinatorial motif composition dominates performance, and that spatial and orientation constraints are not required to predict most enhancers. This finding further supports a billboard model of enhancer function (Arnosti and Kulkarni 2005). Additional work published while this paper was in review also found that combinations of motifs without rigid spatial constraints can predict cell-specific enhancer activity (Cornejo-Páramo et al. 2025). Further, while for most datasets DNN and gkm-SVM perform comparably, for more difficult datasets, DNN performance falls off rapidly, whereas gkm-SVM maintains reasonable predictive power (**Fig. 6a**).

**Figure 6.**
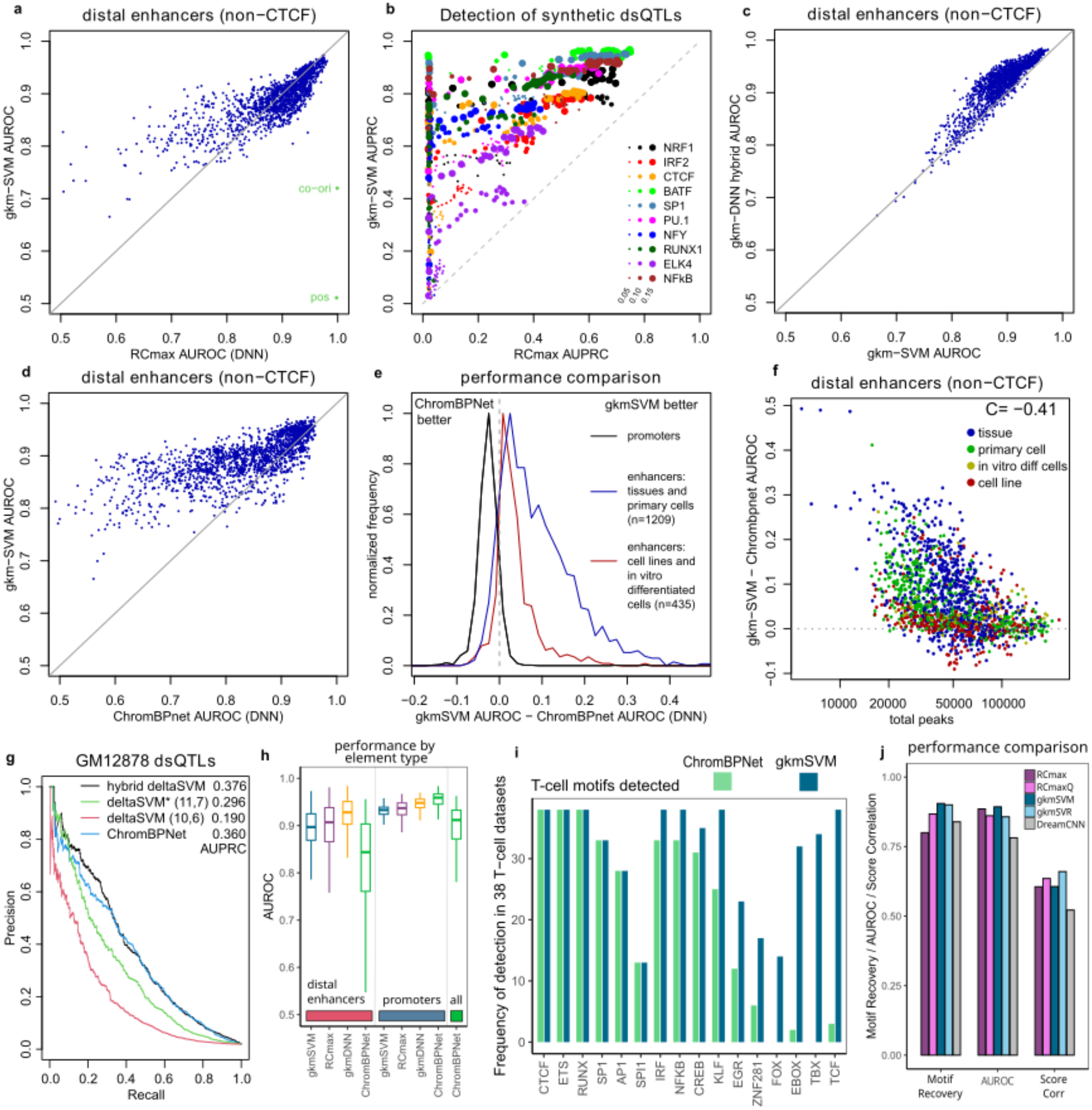
**gkm-SVM and DNNs learn different features, and gkm-DNN hybrid outperforms both**. **(a)** gkm-SVM outperforms DNN RCmax when predicting distal enhancers on difficult datasets. Also shown are synthetic tests to detect co-orientation and position (green), where the DNN dramatically outperforms gkm-SVM, supporting a billboard model of enhancer function. **(b)** gkm-SVM more robustly learns disruption of TFBS in synthetic dsQTL tests for a range of motifs and seeded frequencies (dot size indicates frequency per sequence). **(c)** Combining gkm-SVM and RCmax in a new gkm-DNN hybrid model produces a superior model for the vast majority of datasets. **(d)** gkm-SVM consistently outperforms ChromBPNet when predicting distal enhancers. **(e)** ChromBPNet modestly outperforms gkm-SVM predicting promoters, where both models are excellent. gkm-SVM significantly outperforms ChromBPnet on distal enhancers, especially on tissues and primary cells. **(f)** The performance improvement of gkm-SVM over ChromBPNet on distal enhancers depends on peak set size, especially for tissues and primary cells, but there is no range of peak set size where gkm-SVM does not consistently out-perform ChromBPNet on distal enhancer prediction in ENCODE chromatin accessibility datasets. **(g)** A logistic transformation of delta-SVM scores (delta-SVM*) improves performance in predicting real GM12878 dsQTLs, and gkm-DNN hybrid improves performance further. **(h)** Performance comparison by element type. All models perform well on promoters, but ChromBPNet struggles on distal enhancers. **(i)** Comparisons of motifs detected from a subset of 38 T-cell chromatin accessibility datasets indicates that ChromBPNet consistently fails to detect motifs for TFs with known function in T-cells: FOX, TBX, and TCF (T-Cell Factor). **(j)** gkm-SVM detects more consensus motifs (defined as detected by 2 of 5 methods) than other methods, and is comparable in classification (AUROC) and score correlation to RCmax (and regression methods gkm-SVR and RCmax-Q), which all outperform Dream-CNN on enhancers.

These observations are consistent with high throughput experiments (Yan et al. 2021) showing that gkm-SVM describes TF-DNA interactions, especially weaker TFBS, more accurately than PWM models. Since most current DNNs use PWMs in the first network layer, this may contribute to reported DNN difficulty in predicting eQTLs (Sasse et al. 2023; Huang et al. 2023). We can also use gkmPWM to extract motifs from RCmax or other DNN models by generating a gapped-kmer weight distribution which closely represents the score function of the DNN model. We do this by training a support vector regression model (Lee et al. 2021) on the RCmax score of each sequence and running gkmPWMlasso (or gkmPWM) on the weight vector from the regression model (Methods). The gkmPWMlasso output for RCmax trained on GM12878 DNase-seq enhancers is shown in **Supplemental Fig. S6b**, which shows that RCmax recovers most of the strongest motifs, but misses some weaker co-factors.

To investigate motif detection sensitivity, we designed synthetic sequence tests to assess each method’s ability to learn motifs by generating synthetic dsQTLs (dsQTLs are DNase I Hypersensitivity Quantitative Trait Loci, i.e. Single Nucleotide Polymorphisms (SNPs) or variants (SNVs) which disrupt a binding site and change chromatin accessibility signal, see Methods). We assessed detection by scoring the reference and mutant sequences within and without seeded motifs, and used the change in gkm-SVM score or final output layer score of RCmax (scoring procedure outlined in and **Supplemental Fig. S6c**). gkm-SVM scores these motif disruptions more accurately than RCmax (**Supplemental Fig. S6d,e**). At low motif frequency, this may be expected, as DNN models typically require more training data than SVM models. However, at high motif frequencies, the DNN also underperformed gkm-SVM to detect synthetic dsQTLs. We summarize results for various combinations and motif frequency in **Fig. 6b**. In all of these synthetic test cases, the dsQTL AUPRC of gkm-SVM is higher than that of RCmax when trained and tested on the same sequences.

To verify that this comparable classification performance is not specific to RCmax or our training setup, we also tested against three additional models regressing on quantitative signal instead of binary class labels: Dream-CNN (Rafi et al. 2025), RCmax-Q, a quantitative version of RCmax (Methods), and gkm-SVR (Lee 2016). For each model (gkm-SVM, gkm-SVR, RCmax, RCmax-Q, Dream-CNN) we calculated the AUROC for class prediction and the score Correlation with quantitative signal (**Supplemental Fig. S7a**) over all 1644 datasets. All models that achieve high AUROC also achieve high Correlation, but perform slightly better on the task (regression or classification) on which they were trained. Dream-CNN was designed for large MPRA promoter datasets, and might improve if it were optimized for distal enhancers, as RCmax was. We extracted motifs from each of these models with gkmPWM and generally found similar motifs (**Supplemental Fig. S7b,c**), but gkm-SVM detected more motifs found by at least two methods than the other four methods (gkm-SVR, RCmax, RCmax-Q, and Dream-CNN) (**Supplemental Fig. S7d**). These comparisons are summarized in **Fig. 6j**. The classification performance of gkm-SVM and the motifs detected by gkmPWM also do not change significantly if we train on larger sets of peaks, when available (**Supplemental Fig. S8a-f**). The classification performance of gkm-SVM and RCmax is also similar when trained on all ENCODE TF ChIP-seq data (gkm-SVM mean 0.89, RCmax mean 0.88), except RCmax struggles when the number of peaks is small (**Supplemental Fig. S8h**). Previous reports that DNNs dramatically outperform gkm-SVM on TF ChIP-seq were due to evaluating gkm-SVM on 100bp bins, while evaluating other methods on 1000bp bins (Avsec et al. 2019).

The complementary strengths of gkm-SVM and RCmax motivated a hybrid gkm-DNN model, which we designed by combining the scores after transforming the probability of the DNN to an unbounded score using an inverse logistic mapping (Methods). The hybrid gkm-DNN systematically outperforms both RCmax and gkm-SVM individually (**Fig. 6c**), implying that it effectively integrates distinct features from each model. To summarize, all methods perform similarly but gkm-SVM consistently detects TFBS motifs with greater sensitivity than DNNs.

#### 3. Score regression models trained on all peaks predict promoters more consistently than enhancers

Recently an alternative strategy has been promoted, ChromBPNet (Pampari et al. 2025), which trains on the base-pair resolution DHS and ATAC signal, rather than the unweighted peak sequence sets we used for gkm-SVM, RCmax, and hybrid gkm-DNN. We trained ChromBPNet on all of the DNase-seq and ATAC-seq ENCODE4 data, and generally obtained high quality models when evaluating the signal correlation across peaks (mean pearson signal correlation 0.76, consistent with ENCODE models (Pampari et al. 2025)). ChromBPNet trains on all peaks, but we assessed ChromBPNet’s ability to classify promoter and distal enhancer peak subsets separately (**Fig. 6d**). For each element type, we evaluated AUROC for classifying the peak subset against the same fraction of non-peaks. ChromBPNet predicts promoter sequences quite well (**Fig. 6eh**, **Supplemental Fig. S7g**), where the signal read density is high, but often struggles to predict enhancers (**Fig. 6d**) where the signal is lower. (The average chromatin accessibility signal at promoters is ∼2.5x stronger than at distal enhancers.) The performance is compared by element class and sample type in **Fig. 6eh** and **Supplemental Fig. S7e** which shows that ChromBPNet has a consistent modest improvement over gkm-SVM on promoters, while gkm-SVM has a modest improvement over ChromBPnet on enhancers of cell line and *in vitro* differentiated cells, and a consistent large improvement over ChromBPnet on enhancers of primary cells and tissue samples. The significant performance differences between ChromBPNet and gkm-SVM on distal enhancers depends on the number of peaks in the dataset (C=-0.41), **Fig. 6f**, but there is no peak set size range where ChromBPNet consistently outperforms gkm-SVM on distal enhancer prediction across cell/tissues, **Supplemental Fig. S7e**. A possible explanation for the superior performance of gkm-SVM on most distal enhancer tissue samples is that complex tissues require more peaks to train an accurate model, as shown by constructing a synthetic mixture of cell types in **Supplemental Fig. S8g**. The fact that ChromBPNet performs quite well on immortalized cell lines compared to primary cell lines and tissues may also be due to complexity. Immortalized cell lines may amplify the activity of a set TFs, making them easier to detect, while tissues and primary cells have more complex sets of weaker co-factor TFs that DNNs struggle to detect. Both gkm-SVM and hybrid gkm-DNN accurately predict both promoters and enhancers (**Fig. 6h**, **Supplemental Fig. S7fg**). Additionally, we compared ChromBPNet to gkm-SVM when predicting lymphoblastoid dsQTLs (Lee et al. 2015; Degner et al. 2012) (**Fig. 6g**). We made a significant improvement to delta-SVM to weigh the detectability of dsQTLs by taking the difference of the logistic transformations of the reference and alternate region gkm-SVM scores (Methods). This change, using gkm-SVM, significantly improves the performance of delta-SVM (labeled delta-SVM*), and using hybrid gkm-DNN improves performance further, which is now comparable to ChromBPNet (**Fig. 6g**) when trained on GM12878 ATAC-seq. ChromBPNet likely performs better on dsQTL prediction than distal enhancer prediction because promoters and CTCF peaks have stronger signal and together contribute a sizeable fraction of the dsQTLs. Finally, we extracted motifs from ChromBPNet using DeepShap+tfmodisco-lite (Pampari et al. 2025) for 50 datasets (38 T-cell and 12 other tissues, **Supplementary Table 1**). The motifs detected in the T-cell datasets by gkmPWM and ChromBPNet are summarized in **Fig. 6i**, which shows that ChromBPNet consistently misses FOX, EBOX, TBX, and TCF (T-cell Factor) motifs, all known to be important regulators of T-cell differentiation (Satpathy et al. 2019; Johnson et al. 2018). There are no distal enhancer motifs detected by ChromBPNet that are missed by gkmPWM. Consistent with these comparisons, the ENCODE 4 ChromBPnet models for heart DNase-seq (DHS_389, ENCSR305UJX and DHS_392, ENCSR536NGW) fail to detect GATA (our 6^th^ strongest motif shown in **Supplemental Fig. S5** and https://beerlab.org/expt_table.html) a well-established critical regulator of heart development (Evans 1997). While many shared motifs are detected by both ChromBPNet and gkm-SVM, these results suggest that in most human cell/tissue datasets, either gkm-SVM or gkm-DNN will be more accurate than ChromBPNet for predicting the impact of distal enhancer disruption, where the vast majority of disease associated sequence variants lie (Manolio 2010; Maurano et al. 2012). These comparisons are consistent with earlier more focused critiques of Enformer (Avsec et al. 2021a; Sasse et al. 2023; Huang et al. 2023; Karollus et al. 2023), and suggest that score regression models trained on all peaks predict promoters and CTCF peaks more accurately than distal enhancers, and fail to detect many weaker cofactor TFBS in distal enhancers. We also summarize the motif detection, classification accuracy, and score correlation of gkm-SVM, RCmax, gkm-SVR, RCmax-Q, and Dream-CNN on all 1644 datasets in **Fig. 6j**, where gkm-SVM has greater sensitivity to detect motifs and is comparable on other performance measures.

## DISCUSSION

We have presented a method to extract TF binding motifs from enhancer prediction models and showed that our method, gkmPWM, outperforms previous feature detection algorithms. We trained gkmPWM on all ENCODE 4 chromatin accessibility datasets, and the predictions for active TFs in each cell/tissue and nucleotide resolution genome-wide maps of predicted TFBS locations within each peak are provided at https://beerlab.org/gkmpwm/expt_table.html as an interactive resource for practical utility. Our method finds the embedded frequency of TFBS PWM motifs in a set of CRE and background sequences to reproduce the score function of the machine learning model. One potential advantage of this approach is that all TFBS are used to train a single PWM model for each TF, making the discrete binding predictions robust and interpretable. While gkmPWMlasso uses a known set of PWM motifs as input, we also presented an algorithm which learns *de novo* PWM motifs with Lagrange optimization. We demonstrated that gkmPWM identifies a compact set of cell-type specific core TFs which bind to distal elements, that can accurately classify the cell type and tissue of held out datasets. We also identified a common set of promoter motifs shared across all cell-types and tissues. We mapped gkmPWM motifs to accessible peaks at nucleotide resolution and showed that motifs are predictive of MPRA, conservation, ChIP-seq TF binding, and known disease-associated TFBS disruption. Comparisons of gkm-SVM and RCmax DNN enhancer prediction methods found that they are likely learning slightly different features, with gkm-SVM able to learn weaker motifs than nonlinear DNN methods. Finally, we developed a novel hybrid gkm-DNN model that outperforms both gkm-SVM and RCmax DNN on predicting distal enhancers. The modest performance differences between gkm-SVM and RCmax which were found in systematic comparisons over the full ENCODE datasets suggests that order and spacing constraints within a peak are secondary to simply having a sufficient number of core TFBS within an enhancer, consistent with previous modeling (Patel and Hughes 2021), and supporting a ‘billboard’ model of enhancer function (Arnosti and Kulkarni 2005). The number of TFBS that we detect per peak is consistent with a thermodynamic model of cooperative TF binding in competition with nucleosome binding (Mirny 2010). Cell specific modulation of enhancer activity is likely controlled by changes in TF expression, post-translational modifications, and nuclear localization, that together vary the activity of a small set (5-10) of cell-specific active TFs, whose binding sites can explain the activity of most chromatin accessible peaks (with AUROC∼0.9). Within any cell-specific peak set, however, we do not find evidence that specific combinations of TFBS from that cell’s active TF set are strongly favored, and our results argue against a “pioneer” and a non-pioneer class of TFs, in support of (Hansen et al. 2022). We assessed this by randomly shuffling the mapTF TFBS across all peaks in every cell/tissue, and found comparable rates of motif pair co-occurrence as in the actual mapTF predictions (**Supplemental Fig. S4h**). Thus, our modelling suggests that most TFs are roughly equivalent in their ability to contribute to open chromatin, but are modulated in their activity across cell types.

Our analysis supports an enhancer model with three separate scales: at the finest scale, local TF interactions—such as cooperative dimeric binding or occlusion—can occur over very short distances (∼5 bp) under strict spacing constraints. At the intermediate scale 10-300bp, TFBS locations show only a very modest preference for spatial clustering within the ∼300 bp enhancer, and suggests that their cooperative interactions are less dependent on spatial clustering. At the enhancer scale ∼300bp, TFBS are clearly more clustered within enhancers than their occurrences in non-active sequences. In this framework, the shortest-range TF interactions are often captured by heterodimeric or homodimeric binding sites represented by a single PWM or by sufficiently long kmers. For example, gkmPWM identifies a GATA monomer PWM in heart, but an inverted GATA dimer (Schwenger et al. 2001; Hasegawa et al. 2016) in MCF-7 and T47D breast cancer cell lines (**Supplemental Fig. S8i**). Likewise, gkmPWM detects stronger ISRE activation bound by IRF/STAT dimers in lymphoblastoid cell lines, and stronger NFkB activation bound by p50/RelA dimers in activated macrophages (**Supplemental Fig. S8j**). Overall, our comparisons suggest that, across a wide range of cell types and tissues, linear SVM models can detect and quantify changes in TF activity—through distal enhancer TFBS feature strength—with greater sensitivity and quantitative robustness than DNNs, particularly when the differences in activation are subtle. The ability to detect nonlinear constraints with DNNs comes with tradeoffs: DNNs have reduced sensitivity to detect motifs of less active TF co-factors, DNN convergence is more variable, and DNNs require more peaks to train. We therefore expect the main practical value of gkmPWM to be the sensitive detection of TF activity changes and mapping their binding locations within enhancers, enabling their local nonlinear combinatorial interactions to be investigated with more targeted experiments and modeling. While the analysis in this paper has focused on bulk assays, we expect that gkmPWM will also have advantages detecting more subtle regulatory programs in single cell chromatin accessibility atlases (Domcke et al. 2020; Li et al. 2023) with fewer peaks per cell type, an area for future application of this approach.

Another very practical application of our approach is to use gkmPWM to quantify changes in TF activity between developmentally related cell types, in response to drug treatment, in healthy vs. disease states, or in response to environmental stimuli. In these cases, the number of peaks whose activity changes can be small (a few 1000 peaks), and their quantitative signal changes can be modest (two-fold or less). gkm-SVM can be trained reliably on these small peak sets, and we have shown that gkmPWM inferred activity can detect TF activation in response to drug treatment (Kittane et al. 2026) or different cancer states (Razavi-Mohseni et al. 2024; Vulpescu et al. 2026). It is unclear how reliably DNNs can quantify feature contribution or importance in distal enhancers to detect these subtle changes in TF activity. We have focused on extracting TFBS rather than nucleotides, because identifying cell-type specific TFs and their binding sites within enhancers is essential for the development of predictive gene regulatory network models of cell state transitions (Luo et al. 2023; Razavi-Mohseni and Beer 2024; Beer et al. 2020). For example, cell-state transitions in development and cancer are likely driven by differential activation or repression of a set of TFs which alter the regulatory state of the cell (Ho et al. 2023; Sheng et al. 2021; Razavi-Mohseni et al. 2024; Xu et al. 2023; Vulpescu et al. 2026), through subtle modulations in the activity of relatively small sets of peaks (∼1000s). Because of its ability to robustly and quantitatively detect TF activity changes from these limited peak sets, we have effectively used gkmPWM as a critical component to model dysregulation in disease, in response to mutation, or developmental or environmental stimuli, and drug treatments (McClymont et al. 2018; Kittane et al. 2025; Razavi-Mohseni et al. 2024; Luo et al. 2023; Li et al. 2026; Luo et al. 2026). Altered TF activity in such situations can be identified by training gkm-SVM on differentially accessible ATAC-seq peaks of disease and healthy tissue, or treated and untreated samples, and comparing the quantitative inferred activity of the extracted gkmPWM motifs.

One drawback of our method is that we cannot distinguish between TFs within families with similar binding domains (e.g. GATA1 vs GATA2). However, this can be overcome in some cases by using RNA-seq (Reese et al. 2023) in parallel, or using additional tissue-specific biological knowledge. In other cases, the activity of the TF inferred by gkmPWM can reflect an active state of a TF (e.g. by phosphorylation) that is not detectable from mRNA levels.

Finally, we anticipate that gkmPWM will aid the construction of dynamic gene regulatory network models by identifying specific TFBS in enhancers regulating TF genes. These TFBS-enhancer-gene regulatory relationships specify the wiring of the genetic networks that generate stable cell states and mediate transitions in development and disease. Our gkmPWM predictions can learn the inputs to a particular enhancer, but do not necessarily specify its gene targets. However, much recent progress has been made in identifying mechanisms of enhancer-promoter interactions (Luo et al. 2023; Yao et al. 2024; Gschwind et al. 2023; Engreitz et al. 2024), and the observation that CTCF looping constrains these interactions (Luo et al. 2023; Xi and Beer 2018, 2021; Luo et al. 2026) considerably reduces this regulatory search space. As an example of gkmPWM’s utility, in our recent work, identification of endoderm specific TFBS in CRISPRi responsive enhancers identified that autoregulation is a key component of networks controlling the transition from embryonic stem cells to endoderm, and this autoregulatory gene regulatory network model explains the observed delayed phenotype, hysteresis, and transition restricted temporal effect of enhancer perturbation (Luo et al. 2023).

This type of gene regulatory network modeling may help identify how enhancers contribute to threshold dependent developmental and environmental cell-state transitions in other model systems, where similar nonlinear effects may explain much of the difficulty in validating disease associated regulatory variants in human disease models.

## METHODS

### Summary of the mathematical derivation of gkmPWM

Note: The full derivation of gkmPWM/gkmPWMlasso is contained in the Supplementary Note. A set of positive sequences, *S* = {*s_i_*_=1..*N*_}, that have regulatory activity will contain gapped k-mers that map to TFBS. We define the total length of a gapped k-mer, *l*, and the number ungapped positions, *k*. We typically consider all possible gapped k-mers, giving a total of 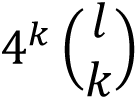 gapped k-mers. For an arbitrary sequence *s_i_*, we can count the number of occurrences of each gapped k-mer and store the values in a large vector, which we denote with ***G***(*s_i_*). In other words, ***G*** is the function that maps a sequence *s_i_* to its gapped kmer count vector. Taking the gapped k-mer counts over *S*, we can calculate the expected gapped k-mer distribution *E*[***G***(*S*)] for regulatory elements by summing over the products of the gapped k-mer counts ***G***(*s_i_*) and probability of occurrence *P*(*s_i_*) of all sequences.

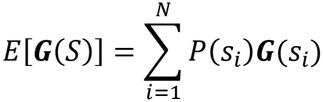

*E*[***G***(*S*)] is also the probability distribution of the gapped k-mers *P*(***g***|*S*) multiplied by the number of gapped k-mers in a sequence, where ***g*** is the vector of all gapped-kmers. For simplicity, we will hold the sequence length *L* constant, but this assumption is not required. Then,

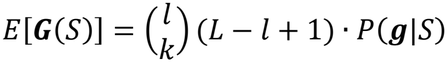

We model each *s_i_* as a sequence that only contains background DNA or TFBS models *θ_j_*_=1..*M*_. Thus, the probability of picking an arbitrary gapped kmer from a sequence in *S* from either the background *P*(*BG*) or one of the TFBS models *P*(*θ_j_*) must sum to 1. For convenience, we will drop the conditional on *S* because every term is conditional on *S*. For example, *P*(***g***|*S*) becomes *P*(***g***).

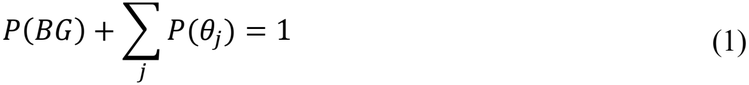

We can express *P*(***g***) in terms of the gapped k-mer distribution generated by the *θ_j_* and *BG*.

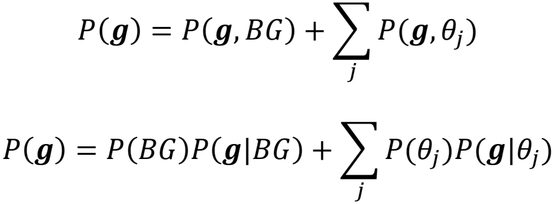

Using (1), we can eliminate *P*(*BG*) by substitution to yield

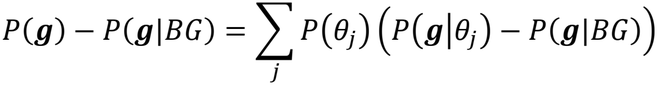

We now must choose how to model *P*(***g***|*θ_j_*) and *P*(***g***|*BG*). For *BG*, we model the gapped k-mer counts by using a 1^st^ order Markov distribution of the observed dinucleotide frequencies. This takes into account the unusually low frequency of the CpG dinucleotide. For TFBS *θ_j_*, we use position weight matrices (PWMs), since they are simple and compact representations of TFBS and generate k-mers in a straightforward calculation. Taking the expectation of each side yields

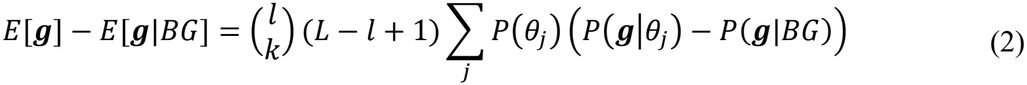

For each PWM *θ_j_*, we define the expected gapped k-mer counts *E*[***g***|*θ_j_*] as 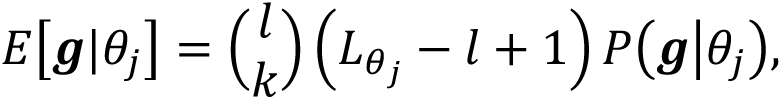 where *L_θj_* is the length of *θ_j_*. For *BG*, we define *E*[***g***|*BG*] as

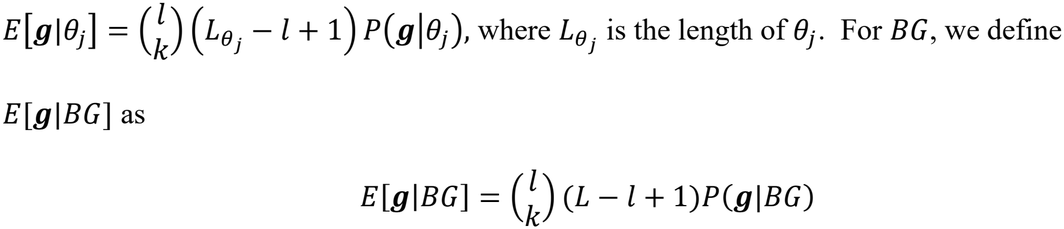

The procedure to construct *P*(***g***|*θ_j_*), the probability of generating each gapped kmer weight in ***g*** from the ACGT nucleotide frequencies in the PWM *θ_j_*, is described in the Supplementary Note, Section 3. Substituting this into (2) yields

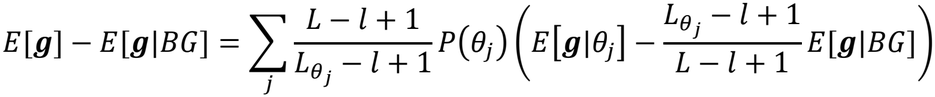

For convenience, we define *F*(*θ_j_*, *BG*) as the difference between the expected counts of the given PWM and the background, and *f*(*θ_j_*) as the frequency of the given PWM in a sequence of length *L*. This yields the PWM generated expected weight vector:

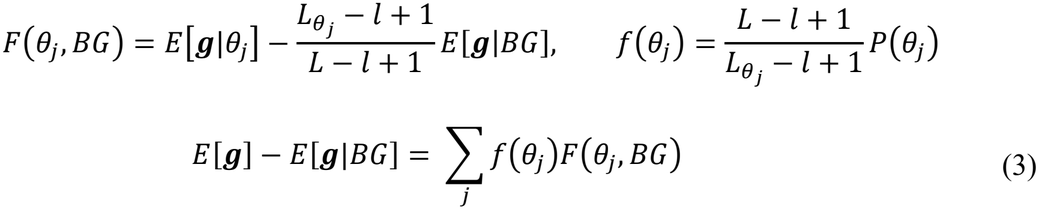

We now have a simple interpretation of the gapped k-mer counts of a collection of regulatory sequences, *S*. The difference of expected gapped k-mer counts between regulatory sequences and genomic background is a linear combination of the differences of the expected k-mer counts of a given PWM and the background. This takes the form of a linear regression problem, where the background distribution behaves like a “mean” and the regression coefficients are the PWM frequencies per sequence, *f*(*θ_j_*).

We next describe how to extract these frequencies from a machine learning model. gkm-SVM uses gapped k-mer counts of sequences as features. This model picks and weighs each sequence to define a weight vector that separates sequences with regulatory function and those from the background. The weight vector *w* is a linear combination of gapped k-mer counts of each sequence ***G***(*s_i_*), whose coefficient is a product of its Lagrange multiplier *α_i_* and class label (*y_i_* = ±1).

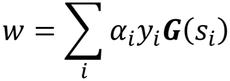

Recall that *E*[***g***] = ∑*_i_*_=1_ *P*(*s_i_*)***G***(*s_i_*). Letting *ρ* = ∑*_i_ α_i_***1**(*y_i_* > 0), where **1** is the indicator function. Then we can estimate the *P*(*s_i_*) by dividing the *α_i_* by *ρ*.

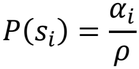

We can estimate *E*[***g***|*BG*] by taking the negative support vectors as ***G***(***s****_i_*), and see that ∑*_i_ α_i_***1**(*y_i_* < 0) = *ρ*, note that (∑*_i_ α_i_y_i_* = 0 for SVMs). Thus, our estimate of *E*[***g***] − *E*[***g***|*BG*] can be obtained by calculating the gkm-SVM weight vector.

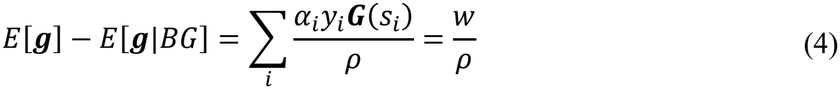

gkmPWM and gkmPWMlasso minimize the difference between the PWM model weight distribution Eq. (3) and the gkm-SVM model weight distribution Eq. (4). In gkmPWMlasso, we use a fixed list of known PWMs to find a subset of PWMs which most closely match the observed gkm-SVM weight vector. In gkmPWM, we simultaneously optimize the nucleotide frequencies in the *de novo* motif models, *θ_j_*, and their frequencies of occurrence, *f*(*θ_j_*), to find the set of *de novo* motif models that in combination most closely match the observed gkm-SVM weight vector. There are advantages to using either method. gkmPWMlasso requires ∼10 GB of memory, but is faster, taking only a few minutes to run, whereas gkmPWM takes 30-45 minutes with ∼1 GB of memory. In the output, *W* is the regression weight, *f*(*θ_j_*). *Z* is mean weight of the top gapped kmers for the given PWM (by default we use 30 gapped kmers, but this is an adjustable parameter). *I* is the increase in error when each PWM is individually removed from the list.

#### Synthetic tests of motif extraction

Current methods to construct PWMs from *cis*-regulatory elements are confounded by three problems. The first two originate from the assumption that there is zero or one TFBS per sequence (ZOOPS). Since it is very unlikely for a particular TF motif to be present in every sequence in the training set, algorithms which assume ZOOPS train PWMs with an arbitrary cutoff to determine whether a sequence contains a motif or not(Bailey and Elkan 1994; Heinz et al. 2010). Second, ZOOPS algorithms only pick one TFBS per sequence when building PWMs. The same TF often has multiple binding sites within the same sequence. This likely biases PWM training toward stronger TFBS matches to the PWM and leads to under-sampling of weaker affinity binding sites. gkmPWM alleviates these two problems by counting all of the gapped k-mers in each sequence, maximizing the representation of all binding sites in the TFBS model. The third problem many current methods face is that they have difficulty differentiating repetitive sequences from the background model, and report many repetitive and low complexity sequences, as will become evident when we compare methods in the next section.

We first performed a systematic comparison of gkmPWM to HOMER,(Heinz et al. 2010) a popular motif finding tool which uses hypergeometric enrichment of TFBS. We evaluate performance by creating synthetic motif learning tasks of varying difficulty (**Fig. 2a-c**) by seeding motifs of different length and frequency. We generate test sequences by inserting combinations of PWM instances into a set of neutral human sequences sampled from the genome). We vary the total size of the positive set, the total number of seeded motifs, and the number of motifs per sequence. Positive sequences contain motif insertions seeded into genomic background, and negative sequences do not. The size of the negative set was matched to the size of the positive set in all cases. We ran HOMER and gkm-SVM/gkmPWM on each set of synthetic sequences and evaluated their performance by calculating the fraction of the seeded motifs that were successfully learned. For all assessments, a motif was considered to be learned if it had a correlation of at least 0.9 with one of the PWMs detected the method. Both algorithms have a parameter, *m*, controlling the number of motifs to report, which we set to 25 for HOMER and 1.5 times the number of unique seeded motifs for gkmPWM. gkmPWM consistently learned a higher fraction of the motifs, whereas HOMER struggled to learn motifs, especially when the total number of unique motifs was high and the motifs per sequence was low (**Supplemental Fig. S1b**). To simulate more realistic data, we generated sequences with a diverse set of motifs seeded at variable frequencies, and we used frequencies of motifs learned from lymphoblastoid cell line (GM12878) DNase-seq gkm-SVM models.

We created 19 more synthetic datasets with ten total unique motifs where we varied the relative motif frequencies of each PWM, as shown in **Fig. 2b**. We chose a range of motifs per sequence from 0.2 to 2 in steps of 0.1 and seeded into 10000 sequences. The AUROCs of the gkm-SVM models over this range of motifs per sequence increased linearly from 0.5 to 0.85 (**Supplemental Fig. S1c**). **Fig. 2bc** shows the similarity (correlation) between the seeded and learned motifs, for both gkmPWM and HOMER. We examined the parameter sensitivity of gkmPWM and HOMER as motif seeding frequency is varied, without CV splitting, by varying gkmPWM parameters (*l*, *k*) and HOMER parameters (Length and number of mismatches) (**Supplemental Fig. S1de**). Over much of this range, HOMER struggled to learn longer motifs such as CTCF and PU.1. If the length of the motif is extended to recover these, sensitivity to detect shorter motifs (such as NFY, RUNX1, and ETS) is lost (**Supplemental Fig. S9a-d**). In contrast, gkmPWM only has difficulty detecting seeded motifs when the performance of the gkm-SVM model is low.

We next compared gkmPWM to tfmodisco-lite(Avsec et al. 2021b), an algorithm that can extract features from sequence-based models such as gkm-SVM. We used the same 19 synthetic datasets from **Fig. 2bc**. Since tfmodisco-lite requires a separate test set to extract importance score using gkmexplain(Shrikumar et al. 2019), we used cross validation using a 80-20 split for both gkmPWM and tfmodisco-lite. **Fig. 2de** shows the similarity (correlation) between the seeded and learned motifs, for both gkmPWM and tfmodisco-lite. We evaluated the parameter sensitivity of gkmPWM and tfmodisco-lite as motif seeding frequency is varied, with CV splitting **(Supplemental Fig. S1fg)**. For gkmPWM again we varied (*l*, *k*) and for tfmodisco-lite we varied the number of seqlets and the number of Leiden clusters. Similar to HOMER, tfmodisco-lite had a difficult time consistently learning RUNX1, NFY, ETS, and NFKB, all of which are shorter motifs.

#### HOMER and tfmodisco-lite training and comparisons

HOMER: We created 100 different training sets by seeding motifs at varying individual motif frequencies into random genomic background. Specific frequencies of seeding are given in **Fig. 2a**. We ran HOMER with the default parameters (length of PWM = 10, number of motifs = 25). In situations where we needed to learn longer motifs such as CTCF and PU1, we varied the length of the PWM from 8 to 16. We set gkmPWM to extract 15 motifs with positive seeding. Evaluation of performance was measured by taking the max correlation of the outputs of HOMER and gkmPWM with a seeded motif. The motif was considered to be learned if the max correlation was higher than 0.9.

tfmodisco-lite:(Avsec et al. 2021b) We downloaded tfmodisco-lite from https://github.com/jmschrei/tfmodisco-lite. We varied the overall motif frequencies from 0.2 to 2 per sequence in increments of 0.1 for a total of 19 different positive training sets. For each positive set, we then trained (11,7) gkm-SVM models (truncated filter) using the same negative set (random genomic background) across models. For tfmodisco-lite, which requires a testing set, we created 5 80-20 cross validation splits and trained gkm-SVM models with the same parameters for each. Since the SVM also finds gapped k-mers that are more predictive of genomic background, we set gkmPWM to find 15 positive motifs and 7 negative motifs, on the same CV sets used for tfmodisco-lite. Furthermore, we seeded the PWMs using 10mer weights by scoring every 12mer using gkmpredict in the lsgkm package. For tfmodisco-lite, we used the same parameter settings as given in the github, above. This required us to run gkmExplain, which generates importance scores and hypothetical importance scores for the test set. These were also run with their default settings.

We compared the quality of the PWM outputs by taking the correlation of the seeded PWMs with the outputs of gkmPWM and tfmodisco-lite. If the PWM was learned, then at least one of the PWM outputs would have a high correlation with it. We assigned the highest correlation to each seeded PWM and plotted the results. We assessed the quality of the gkm-SVM models trained on these synthetic sequence sets by taking the average AUROC of the CV split models used for both gkmPWM and tfmodisco-lite over multiple combinations of parameters in **Supplemental Fig. S1fg**. **Fig. 2de** shows the average over all combinations of parameters. The output of tfmodisco-lite did not vary much with different combinations of parameters.

#### ENCODE gkm-SVM models

Following our standard analysis pipeline(Shigaki et al. 2019; Beer et al. 2020) we called MACS2 peaks (with p=10^-9^, which improved mean model quality over the 1644 datasets) after combining replicates of ENCODE2(ENCODE Consortium 2012), ENCODE3(Moore et al. 2020), ENCODE4, and Roadmap(Roadmap Epigenomics Consortium et al. 2015) human and mouse(Yue et al. 2014) DNase, ATAC-seq, and TF data for hg38 and mm10 downloaded from www.encodeproject.org. For DNase and ATAC, we separated MACS2 peaks into enhancer (>2k from TSS) and promoter peak sets, and we removed ATAC datasets with fewer than 15,000 total MACS2 peaks. For the purposes of training distal enhancer specific models, all peaks within 2kb of a GENCODE TSS were defined promoters. The remaining peaks were defined as distal enhancers if they were called in less than 30% of the other DNase/ATAC-seq sets. The set of elements active in 30% or more experiments (ubiquitous peaks, https://beerlab.org/gkmpwm/hg38ubiq30.bed) are largely CTCF binding sites (**Supplemental Fig. S2f**), and 63% of the ubiquitous peaks overlap with one of the CTCF ChIP-seq peaks (**Supplemental Fig. S9e**).

All models were trained against GC and repeat matched genomic negative sequence sets. These genomic sequences exist in the nucleus yet are inactive, while nucleotide shuffled sequences do not exist in the nucleus and are easier to classify(Krützfeldt et al. 2020). We evaluated the performance of each model using the mean AUROC of 5-fold cross validation by splitting the peaks by chromosome. To define sequence sets, we extended +/−150 bp from each MACS2 summit, trained on 300 bp regions, and ran gkm-SVM or lsgkm using default parameters l=11 k=7 d=3 t=2) using the gkm-SVM R-package(Ghandi et al. 2016) and ls-gkm(Lee 2016) for large training sets. We used 5 similar sized chromosomal test-set splits (1,3,6; 2,8,9,16; 4,11,12,15,Y; 5,10,14,18,20,22; and 7,13,17,19,21,X). We restarted RCmax if training set AUROC was less than 0.8 to ensure proper convergence to a good model. All test set AUROCs were high (median >0.9). We combined the five CV models by averaging their weight vector, and extracted 30 motifs using gkmPWMlasso. CTCF is the only consistently extracted motif in CTCF or cohesin ChIP-seq datasets, and its PWM is very predictive of the strongest CTCF binding peaks.(Ghandi et al. 2014a)

#### Known motif PWM collection

For gkmPWMlasso, we used a list of known PWMs from three motif databases TRANSFAC,(Matys et al. 2003) JASPAR,(Castro-Mondragon et al. 2022) and UniPROBE,(Hume et al. 2015) and removed redundant motifs, resulting in a list of 1968 motifs (https://beerlab.org/gkmpwm/combined_db_v4.meme). While we removed clearly redundant motifs (C>0.9), there are still similar motifs as discussed below.

#### Note on motif naming

Many motifs in the known motif collection are quite similar, as multiple members of a TF family can bind a very similar motif, and even diverse TFs can have similar binding specificity. Many TF families have been studied in detail, in different cellular contexts, with many slightly different PWM motifs in the collection (*e.g*. there are still 129 Homeodomain motifs, 54 E-box motifs, and 39 AP-1 motifs on our “non-redundant” list). gkmPWMlasso produces two outputs, a text list of motifs, and a graphical table as shown in **Fig. 1fg**. In the text list we provide the name of all motifs in a cluster with similar expected gapped-kmer counts (parameter *CorrCutoff* in the algorithm, default 0.83), but on the graphical table we show only the optimal motif from that set. The name of the optimal motif may not match the name of the TF which actually binds the PWM in the relevant cell type. When we describe “motifs,” we are specifically referring to a PWM matrix, but to connect to biological mechanisms we refer to the motifs by their most likely relevant TF name. In some cases, this is not the optimal motif chosen for the graphical table, or matched by mapTF, but is in the list of matching motif names in the full text list of motifs. For example, in **Fig. 5a** the top motif in the LDLR promoter is labelled “GC” on our motif list, but within the same similar motif cluster is “SP1,” which is the promoter factor known to bind to this PWM. We have generated a list of the most likely human TF genes binding each matrix by similarity to the human TF database(Lambert et al. 2018) at https://beerlab.org/gkmpwm/motif_gene_list. This list should be used to find candidate relevant TF genes binding a PWM in different cellular contexts.

#### gkmPWMlasso PWM extraction

For each gkm-SVM model, we took the support weight vector and centered it by subtracting the expected gapped k-mer counts of a 1^st^ order Markov genomic background nucleotide frequency. We mapped the PWMs in combined_db_v4.meme (in github) to the (11,7) gapped k-mer space.(Ghandi et al. 2014b) We modeled the flanking positions of each PWM using a 1^st^ order Markov genomic background frequency. To prevent linear dependence in the regression step, we clustered the PWMs using pairwise Pearson correlations of the expected gapped k-mer counts. We used the matlab command “conncomp(graph(covar_matrix>r))”, which creates a graph, where two PWMs have an edge if their correlation is greater than r. Two PWMs are assigned to the same cluster if there exists a path that connects them. For each cluster, we select the motif with the highest correlation with the gkm-SVM weight vector to represent each cluster. We ran LASSO using the MATLAB lasso function.

#### gkmPWM seeding and training

Full mathematical details of gkmPWM are given in the Supplementary Note. To initialize gkmPWM, we seed the PWMs using k-mer weights generated by the gkmpredict function from the lsgkm package. We pick k-mer seeds based on their score from gkmpredict, and their uniqueness from other k-mer seeds. During the training process, gkmPWM will attempt to adjust the PWMs five times by either extending the PWMs or truncating them. In addition, if the correlation between two PWMs becomes too large, gkmPWM will reseed one of them to prevent linear dependence. gkmPWM will continue to optimize until its convergence criterion is met or the maximum number of iterations is met. Additional information on gkmPWM’s parameters that can be altered are described in the github documentation.

#### Dataset clustering

To test the predictive power of the gkmPWM motifs, we clustered all the human ENCODE chromatin accessibility data by the similarity of their accessibility profiles. We generated a consensus set of 972,649 peaks using 1D clustering to merge the top 15k enhancer and top 15k promoter peaks from each experiment, and mapped DNase/ATAC signal from 1644 experiments into these 300bp genomic bins (very similar clustering is obtained if we use 20k or 25k peaks from each experiment, yielding 1,151,183 or 1,295,206 peaks). We then generated 53 clusters of experiments with similar accessibility profiles using k-means in the space of a 3D UMAP. An interactive labelled projection of the full dataset in this space is available at http://beerlab.org/gkmwtvec. Experiment labels within each cluster are very consistent, and we assigned labels to each cluster according to its most prevalent cell-type.

We ran gkmPWMlasso on all ChIP-seq and DNase/ATAC-seq promoter and distal models. We created a condensed PWM list by clustering the PWMs by their (11,7) expected gapped kmer counts. PWMs that had a pairwise correlation of 0.9 were considered to be similar, unless they had similar names (e.g. GATA1 and GATA2), where the threshold was lowered to 0.80. This created a reduced list of 426 motifs. We selected a PWM to represent each cluster by the number of times gkmPWMlasso selected it when using combined_db_v4.meme as the motif list. We created unique lists for distal, promoter, and ChIP-seq models. We set gkmPWMlasso to learn 30 motifs from each model. We ran t-SNE using these 426 Boolean features, where a feature was given a 1 if the motif was learned with a positive regression weight, and a 0 otherwise. We used the Jaccard distance as a metric, and the default parameters for matlab’s tsne.m function. For ChIP-seq, since many datasets were derived from the same TF target and cell-type, redundant datasets were removed to prevent artificial clusters. In total, 1510 ChIP-seq datasets with unique TF targets and cell-types were clustered.

#### Predicting the cell-type using Bernoulli Naïve Bayes classification

Although most motifs learned from chromatin accessibility are consistent with known cell biology, their predictive power is far from obvious. Many TFs belong to a family of TFs whose members have similar sequence preferences and are active in distinct tissues. It is also not obvious which combinations of cofactors are required for cell specificity. Although our sequence models achieve high test set CV performance, we should only be able to determine the cell-type from these features alone if we are learning all the necessary cell-type specific TFBS.

To more quantitatively assess the tissue specificity of our extracted sequence features, we can use them to predict the tissue or cell-type of the dataset used to train the model, without any additional information. Since k-means often creates multiple clusters if there are many data points with similar features (*i.e*. the T-cell or brain derived datasets), we considered a dataset’s prediction to be correct if that dataset had an average correlation with the DNase/ATAC-seq distal signal profile of 0.4 or greater with all other datasets in the predicted cluster. We removed poorly clustered datasets (average correlation with the DNase/ATAC-seq distal signal of all other datasets assigned to the same cluster is less than 0.4, yielding 1579 chromatin accessibility datasets). The Naïve Bayes classifier was able to correctly classify 97% of the datasets correctly using the gkmPWM *de novo* motifs. Since there is significant redundancy in the immune, brain, and cancer/EBV transformed cell lines, the number of motifs that are shared amongst these clusters is large (**Fig. 4a**). However, although most motifs are detected in many clusters, datasets can be predicted with high accuracy with combinations of motifs. This is possible because of the overall sparsity of the motif frequency matrix.

We used a Bernoulli Naïve Bayes classifier using gkmPWM *de novo* motifs as features to predict the assigned cell/tissue type (cluster) of each dataset by using binary inputs of whether a motif was learned as a positive regulator or a negative regulator. We used the same 426 motifs in the t-SNE clustering as features. Since a motif can either be a positive or negative regulator, there is a potential for 2×426=852 total features. Motifs that were called in fewer than 6 of the datasets were removed from the feature list to reduce noise. For each dataset, a motif feature was set to 1 if had a correlation greater than 0.75 with one of the gkmPWM motifs and to 0 otherwise. Additionally, each motif was assigned as a positive or negative regulator by whether its gkmPWM z-score was greater or less than 0 respectively. A motif cannot simultaneously be a positive and negative regulator in one dataset. The likelihood function of generating ***x*** given cluster *C_k_* over *n* features is:

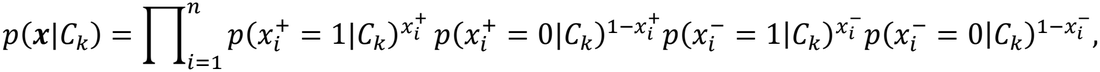

where *x^+^_i_* and *x^-^_i_* are Boolean features (0 or 1) indicating whether the motif *i* was learned in that dataset with positive or negative gkmPWM z-score, respectively. *p*(*x^+^_i_* =1|*C_k_*) is the fraction of datasets that learned motif *i* in cluster *C_k_* as a positive regulator. Since we are working with Boolean variables, *p*(*x^+^_i_* =0|*C_k_*)=1-*p*(*x^+^_i_* =1|*C_k_*). These probabilities are defined similarly for *x_i_*^-^. We used uniform priors (*p*(*C_k_*) = *p*(*C_k′_*) for all *k*, *k*′). We performed 5-fold cross validation and used the fraction correctly classified as our performance metric. The NB classifier was then iteratively rerun with 10% fewer motifs. Each round, the bottom 10% of motifs that had the lowest average z-score of all clusters were removed. This filtering was applied to remove the least predictive motifs from the list.

It might seem surprising that only *n* ≈ 70 motifs can predict 53 clusters when there are *m* ≈ 10 motifs per cluster, but since the number of unique combinations of motifs is 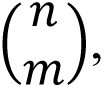 *n* does not need to be very large since small increases in *m* can drastically increase 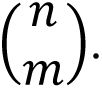

We repeated the Naïve Bayes classification by running HOMER on each of the 1644 datasets and used the resulting motif lists to perform the classification task. With a very large number of motifs, the HOMER motifs can also classify the datasets with high accuracy, but many of the HOMER motifs are much more redundant than the list generated by gkmPWMlasso, so more motifs per datasets are required to reach the accuracy of gkmPWMlasso with 10 motifs per dataset. We varied the size of the motif list in HOMER by adjusting the cutoff p-value. HOMER requires many more total motifs to achieve the NB classification accuracy achieved by gkmPWM **(Supplemental Fig. S2d).**

#### Mapping TFBS sites genome-wide (mapTF)

We use the gkm-SVM weight vector to identify high scoring regions of the sequence, and insert the best TF model into that position. The Markov chain resolves potentially overlapping TFBS within a high scoring region. In this way, mapTF is guaranteed to find a set of TFBS predictions within any high scoring enhancer, and because of the high AUROC of our gkm-SVM trained models, in practice all ATAC-seq and DHS-peaks get multiple non-overlapping TFBS predictions, with high score to the mapped TF, without requiring a single score threshold to assign TF binding. In other words, weak binding motifs that do not occlude stronger sites are predicted, which is exactly how we expect cooperative binding contributes to the cell-specific activity of enhancers. This method thus makes combinations of TFBS predictions in each high scoring DNase-seq or ATAC-seq peak.

The first step is to make a gkm-SVM probability profile using the model. The bulk of the distribution of the gapped kmer weights is approximately normal. Likewise, the kmer weight distribution (the sum of the weights of the gapped kmers that are contained in the full kmer) is approximately normal. Each kmer weight was transformed into a probability by fitting a gaussian model to the full kmer distribution to the kmer weights and taking the cumulative distribution function as the probability of a kmer contributing to regulatory activity. More concretely,

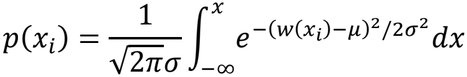

The mean is typically close to zero. *p*(*x_i_*) is the probability of being in the general TF state, indicating regulatory activity, and 1 − *p*(*x_i_*) is the probability of being in the genomic background state. To prevent instances of *p*(*x_i_*) = 1 which would force the chain into a TFBS state, even if neighboring *p*(*x_i_*) were very low, *p*(*x_i_*) was capped at 0.99.

To model the emission probabilities of each subPWM, we created a simple function to determine how well a kmer matched a particular subPWM. Define *t_m_*_,*n*_(*x_i_*) as the sum of the gapped kmer probabilities that are contained in kmer *x_i_* for subPWM *φ_m_*_,*n*_.

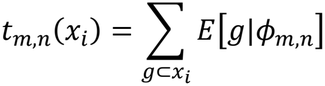

Here, *E*[*g*|*φ_m_*_,*n*_] is the expected gapped kmer count of *g* using *φ_m_*_,*n*_.

We define the probability that kmer *x_i_* fits *φ_mn_* as

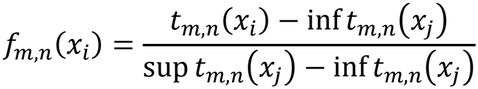

Where sup *t_m_*_,*n*_(*x_j_*) is the maximum value of *t_m_*_,*n*_(*x_j_*) over all possible kmers and inf *t_m_*_,*n*_(*x_j_*) is the minimum value of *t_m_*_,*n*_(*x_j_*) over all possible kmers. This approximates the cumulative distribution probability, since calculating the sum of gapped kmer probabilities for every kmer over all sub-PWMs would be too computationally burdensome.

Starting with the first kmer *x_i_*, we use dynamic programming to find the path between the states that maximize the probability of generating the sequence. The transition probability into a background state or remaining in a background state is always 1 − *p*(*x_i_*). The transition probability of entering the general TF state is *p*(*x_i_*). The first instance of entering any TF state must be one of the *φ_m_*_,1_. This state emits the probability of fit *f_m_*_,1_(*x_i_*). The process now must continue to enter successive sub-PWM states belong to the same PWM *θ_m_*. Until the process reaches 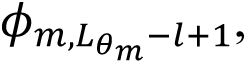 we must multiply by probability of being in a TF state *p*(*x_i_*), and the probability of fit *f_m_*_,*n*_(*x_i_*). Thus, the probability of being in *θ_m_* is

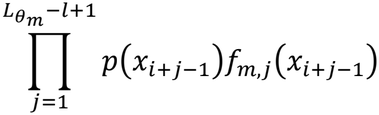

There are many different possible paths that propagate through the background and TF states in different orders and combinations. The probability of the path will be a product of a combination of 1 − *p*(*x_i_*) and *p*(*x_i_*)*f_m_*_,*n*_(*x_i_*) over *i* ∈ {1,2,…,*L* − *l* + 1}. For example, for the sake of simplicity, suppose all PWMs had 5 sub-PWMs. The path that goes through the background for 5 kmers, then into PWM *θ*_1_, then into the background for 3 kmers and finally PWM *θ*_2_ is

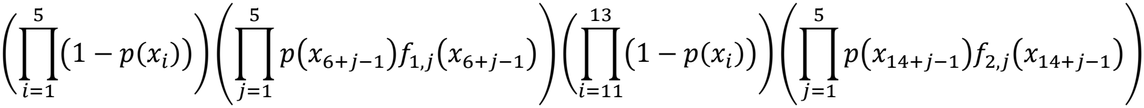

We pick the optimal path as the path that has the highest probability. To calculate the maximum probability, we can use dynamic programming in the same manner as Markov Chains. To summarize, one calculates maximal probability of ending up in all states up to kmer *x_i_* by using the information from calculating the maximal probability of ending up in all states up to kmer *x_i_*_−1_. For each state, the previous state in kmer *x_i_*_−1_ that maximizes the probability up to kmer *x_i_* is also stored. Once the end is reached, the state with the maximal probability is selected, and the optimal path is determined by backpropagating through the previous states that generated the largest probability of the next state.

#### Vertebrate conservation of mapTF predictions

We evaluated the conservation of ENCODE3 cCREs, the consensus set of 972,649 DHS/ATAC distal peaks described above, and the mapTF predictions within these peaks. To evaluate conservation, we removed ubiquitous peaks, promoter peaks, as described above, and exons. We calculated the average phyloP(Pollard et al. 2010) score for each element from https://hgdownload.soe.ucsc.edu/goldenPath/hg38/phyloP100way/hg38.phyloP100way.bw.

#### Classification of ChIP-seq peaks from mapTF predictions

To create a prediction task, we classified each DHS as positive for TF binding if it overlapped a TF ChIP-seq peak for that factor, and negative if it did not. Then, we generated a predicted TF binding score using the sum of mapTF occurrences within each peak and calculated the AUPRC for the mapTF score’s ability to predict TF ChIP-seq positive DHS peaks. The difference between the measured AUPRC and random assortment is shown in **Supplemental Fig. S2i**, and all diagonal terms show predictive power, while off diagonal terms (negative controls) do not, as motif predictions for one factor are not predictive of another factor’s ChIP-seq binding. Average ChIP-seq signal enrichment in mapTF positive vs negative peaks is stronger than using known motifs with fixed threshold, but comparable if the motif score threshold is optimized separately for each known motif (**Supplemental Fig. S4b**).

#### Spatial distribution of mapTF predictions

We generated the spatial distribution of neighboring pairs of motifs (from beginning-to-beginning of two mapTF predictions), after removing repeat-masked sequences and filtering out a small number of overlapping mapTF predictions. When we randomized positions, we also disallowed overlaps and mapped the same number of motifs. We plot both the average distance between motifs in a pair (**Supplemental Fig. S4de**) and the distance distribution between pairs (**Supplemental Fig. S4fg**) for actual and randomized motif positions. The distance distribution between actual motifs (mapTF) is slightly enriched for nearby clustering of motifs (<40bp) but we see no signature for periodic spacing at intervals of 10-11bp which in previous reports(Avsec et al. 2021b; Lee et al. 2011) may have been driven by repeats or may be specific to promoters or nucleosome positioning signals.

#### RCmax

We developed a DNN optimized to train on single datasets. We optimized network and regularization parameters of a DNN similar in structure to DeepSea, but we expanded the 1^st^ layer convolution filter kernel size to recover longer binding sites, and reduced the number of higher order convolution filters. Specifically, we changed the number of convolution filters from DeepSea’s (360,480,960) to (200,140,9), the kernel size from (8,8,8) to (13,10,10), the dense layer from 925 to 100 nodes, the output layer from 919 nodes to 1 node, dropout rates from (0.2,.0.2,0.5) to (0.3,0.3,0.5), the L2 regularization from 5^-7^ to 10^-9^ and the L1 regularization from 10^-8^ to 10^-9^. A grid search was used to optimize parameters, producing a systematic increase in performance over the DeepSEA network and parameter choices when trained on a single dataset. In the first convolution layer, we first convolve both the forward and reverse-complement sequences and then send the position-matched maximum of their scores to the next network layer.(Bartoszewicz et al. 2020; Onimaru et al. 2020; Mallet and Vert 2021) This is partly motivated to reduce the number of parameters and increase performance while training on distal enhancer datasets, because learning one motif for each strand is no longer obligatory. When orientation is needed, separate positive and negative strand motifs can still be learned. Because of this reverse complement, we call this algorithm RCmax. We performed the optimization on dsQTL AUPRC, as RCmax CV test set AUROC is quite insensitive to network parameters. The optimization on GM12878 dsQTLs increased AUPRC (the test of **Fig. 6f**) to 0.274 from the DeepSEA network architecture AUPRC of 0.190, confirming that the DeepSEA network architecture was suboptimal for training on our single experiment peak sets. The grid search over *λ*_1_ and *λ*_2_ is shown in **Supplemental Fig. S9f**. The code for RCmax is available at https://github.com/mbeer3/RCmax, and is a substantially modified version of the DanQ code.(Quang and Xie 2016) We also developed a slight modification of RCmax, RCmax-Q, which trains on quantitative signal instead of binary class. RCmax-Q retains the network structure of RCmax, but without the final sigmoidal node, and is trained to minimize the mean squared error between the predicted and actual quantitative signal of each sequence.

#### gkm-SVM and RCmax synthetic dsQTL evaluation

We generated motif disruption sequence sets by inserting the known motifs detected in GM12878 into human genomic sequence (our negative set for GM12878 DHS). We inserted 10 motifs at variable frequency, and trained gkm-SVM and DNN models on these sequence sets. Similar to the gkmPWM and tfmodisco-lite comparisons, we created multiple synthetic training sets with seeded PWMs. We then generated synthetic dsQTLs by disrupting the sequence of one of the seeded motifs at a position that significantly changes the motif score (positive set), and at a position where no motif was seeded (negative set). We scored these synthetic dsQTL sequences and calculated the AUPRC for each model using the absolute value of the change in score. The AUPRC reflects each model’s ability to score motif disruptions as more significant than sequence changes outside of motifs. We averaged the predictions for RCmax over 10 trained models, as each model may converge to different local minima. The solution space of gkm-SVM is convex, so for gkm-SVM all models converge to the same solution and model averaging is not required.

We created synthetic sequences whose positive class contained 22384 sequences with varying frequencies of motif density using the top ten GM12878 motifs found in regions with high chromatin accessibility. The negative class contained 44768 sequences that were CpG matched from random genomics background. We did not induce any spatial preferences of the motifs, since we only wished to evaluate the models’ ability to learn TFBS.

#### Extracting motifs from other machine learning models with gkmPWM

To extract motifs from other machine learning models (RCmax, RCmax-Q, Dream-CNN) with gkmPWM, we generate a gapped-kmer weight vector representative of that model’s score function by scoring all sequences (while in the test set) with the model, mapping the bounded probability, *p*, to an unbounded score, 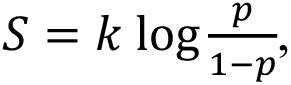 with *k* = 1/3, and running gkm-SVR on *S*, using `gkmtrain-svr -c 1` with regularization parameter *c* = 1 (Lee 2016; Lee et al. 2021). We then run gkmPWM on the gapped-kmer weight vector output of gkm-SVR. When systematically comparing motifs learned by each method, we used the less redundant list of 426 motifs described above (at http://beerlab.org/gkmpwm). We found that this two-step approach (method 1: training SVR regression model on the DNN scores and then extracting motifs from the regression model) generated a more reliable representation of the DNN score function and cleaner motifs than simpler approaches, such as generating an SVM model by setting the SVM *α_i_*’s equal to the DNN score for each sequence (method 2: “*α_i_*=DNN score”). The AUROC of the gkm-SVR model using method 1 is very similar to the DNN AUROC (**Supplemental Fig. S6f**) while the AUROC using method 2 is significantly lower (**Supplemental Fig. S6g**). In addition, the gkm-SVR scores of method 1 are more highly correlated with the DNN scores using method 2 (**Supplemental Fig. S6h**). Sequences with high repeat content produce extreme DNN scores and drive the differences between methods 1 and 2. PWMs extracted using method 2 often have repetitive PWMs with large scores. gkm-SVR is less susceptible to these extreme score sequences, more reliably reproduces the DNN score, and extracts TFBS more consistently across all DNN methods we tested (**Supplemental Fig. S7c**).

#### Hybrid gkm-DNN model

The hybrid gkm-DNN model combines predictions of gkm-SVM and RCmax trained independently using the same chromosomal CV splits as above 1,3,6; 2,8,9,16; 4,11,12,15,Y; 5,10,14,18,20,22; and 7,13,17,19,21,X), so that models can be combined without train-test leakage. We first transformed the RCmax output probability, *p*, to an unbounded score using a logistic mapping 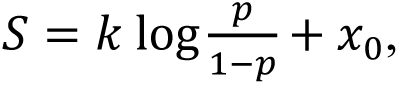 with *k* = 1/3 and *x*_0_ = 0 to scale to the gkm-SVM score distribution, and combined the two scores linearly.

#### ChromBPNet comparisons

We downloaded ChromBPNet code from https://github.com/kundajelab/chrombpnet and trained on each DHS and ATAC dataset. ChromBPNet trains on signal profiles within peaks. We used the recommended bias models for DHS and ATAC (ENCSR283TME and ENCSR868FGK). We found no systematic differences in AUROC using our trained models or those generated and provided at https://encodeproject.org. We scored all test set sequences and dsQTL sequences with bias factorized models (nobias). We found no systematic difference in our evaluations using all positive sequences used for training, or just the top 10k sequence sets used for gkm-SVM training and evaluation. We scored all sequences, and evaluated all sequences, or promoter and enhancer sequences separately, to evaluate the performance of the ChromBPNet model on the separate classes of regulatory elements. For the dsQTL calculation in **Fig. 6f**, we used the change in abs(log2FC(counts)) on GM12878 (ATAC_16, ENCSR095QNB) and evaluated all variants using the CV fold model in which the sequence is in the test set, to exclude the possibility of overfitting (this yields AUPRC=0.360). If we use all CV sets, the AUPRC goes up significantly, to 0.428, but may be subject to overfitting. If we further use Jensen-Shannon Divergence, the AUPRC increases modestly, to 0.433, and if we further average scores on both strands, AUPRC goes up to 0.435. For deltaSVM, we also evaluated all variants using the CV fold model in which the sequence is in the test set, to exclude the possibility of overfitting.

#### Improved dsQTL prediction

We made a significant improvement to delta-SVM to weigh dsQTLs by their detectability, using the prediction of overall accessibility change, by applying a logistic transformation to the reference and alternate 300bp sequences before taking the difference of the scores. This accounts for the fact that a mutation which lowers affinity for a binding site may not affect the detected accessibility at that site if the region is already inaccessible. delta-SVM is defined as the change in the gkm-SVM score *x* for the ref and alt alleles. The predicted change in detected accessibility, delta-SVM*, is the change in the probability of being accessible, 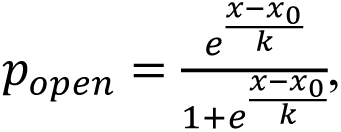 where *x* is the gkm-SVM score for each allele. The evaluated score delta-SVM* is the change in *p_open_* between the two alleles. When using gkm-SVM alone, we used *k* = 1 and *x*_0_ = 0. To similarly predict the accessibility change in the hybrid gkm-DNN model, we combined the scores using an inverse logistic function, as before, 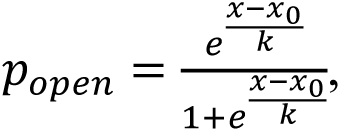 where *x* is the gkm-SVM or the inverse logistic RCmax model score described above, and (*x*_0_, *k*) = (1.25,0.5) for gkm-SVM and (*x*_0_, *k*) = (0.6,0.4) for RCmax, to match the score distributions, and for the combined predicted accessibility of each allele we used 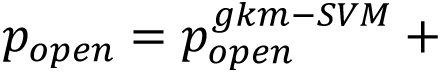 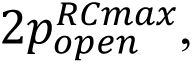 to match the transition in the probability distributions. Performance of this hybrid gkm-DNN model as a function of 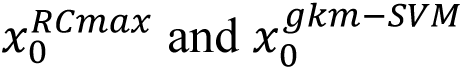 is shown in **Supplemental Fig. S9g**. Many dsQTLs disrupt promoter or CTCF TFBS, in addition to enhancer TFBS, so for this task we trained gkm-SVM and RCmax on a larger set of combined peaks (53392) from GM12878 ATAC-seq (ATAC_16) and averaged 10 models trained against different randomly sampled negative sets of equal size. We removed all peaks overlapping dsQTLs to be evaluated from the training sets. By predicting the change in probability of being accessible instead of the change in gkm-SVM score, the performance of delta-SVM* is improved relative to our original delta-SVM(Lee et al. 2015), and hybrid gkm-DNN performs comparably to ChromBPNet (**Fig. 6f**) when predicting dsQTLs when trained on ATAC-seq in GM12878.

## SOFTWARE AND DATA AVAILABILITY

gkmPWM software is available at https://github.com/shigakiD/gkmPWM. Additional files and interactive browser views for motifs and mapTF predictions in all ENCODE datasets are available at https://beerlab.org/gkmpwm/ and https://beerlab.org/gkmpwm/expt_table.html. Full models for all ENCODE DNase-seq, ATAC-seq, and TF ChIP-seq are available at https://encodeproject.org. Interactive clustering of DHS and ATAC datasets are available at https://beerlab.org/gkmwtvec. In addition to the github repositories, all code and data to reproduce every figure of the analysis is available at https://zenodo.org (access link).

## ACKNOWLEDGEMENTS

This work was supported by grants NIH R01HG012367, U01 HG009380, and U01 HG012051 to MAB. We thank all members of the Beer lab for useful comments and discussions. We thank the ENCODE consortium, especially the Stamatoyannopoulous, Greenleaf, and Myers labs, for providing the high quality datasets without which this work would not have been possible.

## Author Contributions

DS and MAB conceived of the project. DS developed the models and performed most of the analysis. DS and MAB wrote the paper. DS wrote the gkmPWM code, with contributions and optimization from YY, and contributions from MAB. DS designed and performed the motif detection analysis and trained gkm-SVR models. NE and MAB wrote the RCmax code and performed the synthetic dsQTL analysis. YY and MAB performed the ChromBPNet dsQTL analysis. MAB trained gkm-SVM, RCmax, and ChromBPNet models. YY trained Dream-CNN and RCmax-Q models. MAB directed the project.

