## Supplemental Figures for "Systematic identification of cell-specific transcription factor activity and binding site mapping in 1644 human ENCODE chromatin accessibility datasets"

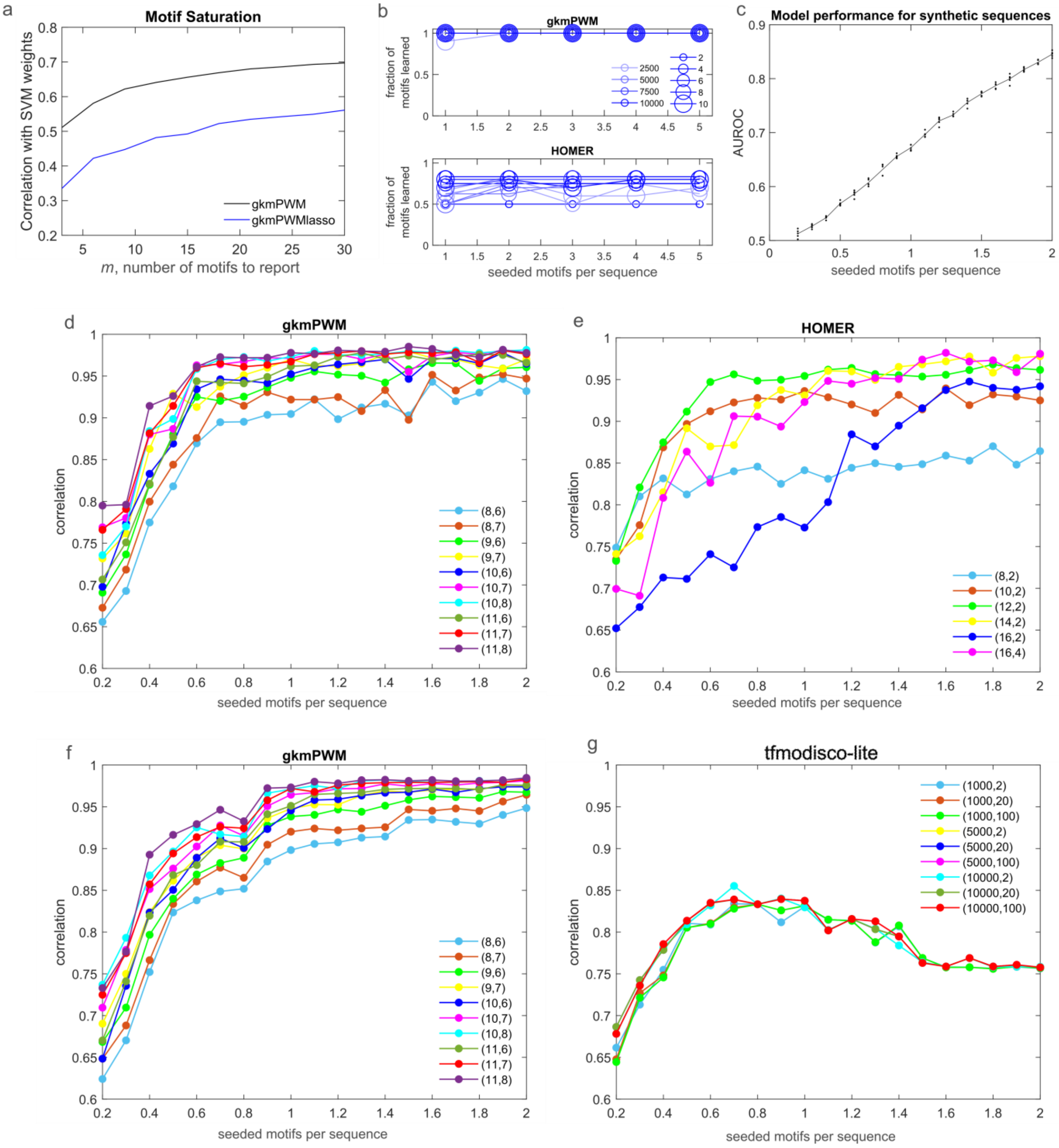



**Supplemental Figure S1**: **Synthetic tests of motif detection and parameter sensitivity. a)** On real data, the correlation of a GM12878 DNase-seq distal enhancer gkm-SVM weight vector and the expected gapped kmer counts of gkmPWM and gkmPWMlasso as a function of the algorithm parameter, $m$, the number of motifs to report. Both gkmPWM models fit better with increasing $m$, but saturate near $m=30$, but *de novo* gkmPWM motifs fit the gkm-SVM weight vector better than gkmPWMlasso. **b)** On synthetic data, gkmPWM recovers seeded motifs more consistently than HOMER over all synthetic datasets. The transparency of the marker indicates the size of the training set, and the size of the maker indicates the number of different seeded motifs. **c)** Performance of gkm-SVM models trained on synthetic sequences with varying seeded motif frequencies per sequence. gkmSVM AUROC performance is only low when seeding frequency is very low. (**d,e)** Parameter sensitivity of gkmPWM and HOMER as motif seeding frequency is varied, without CV splitting. gkmPWM only has difficulty detecting seeded motifs when the performance of the gkm-SVM model is low. Correlation is between seeded and learned motif. gkmPWM parameters: ($l$, $k$). HOMER parameters (Length, mismatches). (**f,g)** Parameter sensitivity of gkmPWM and tfmodisco-lite as motif seeding frequency is varied, with CV splitting (for both methods). gkmPWM parameters ($l, k$). tfmodisco-lite parameters (number of seqlets, number of Leiden clusters).

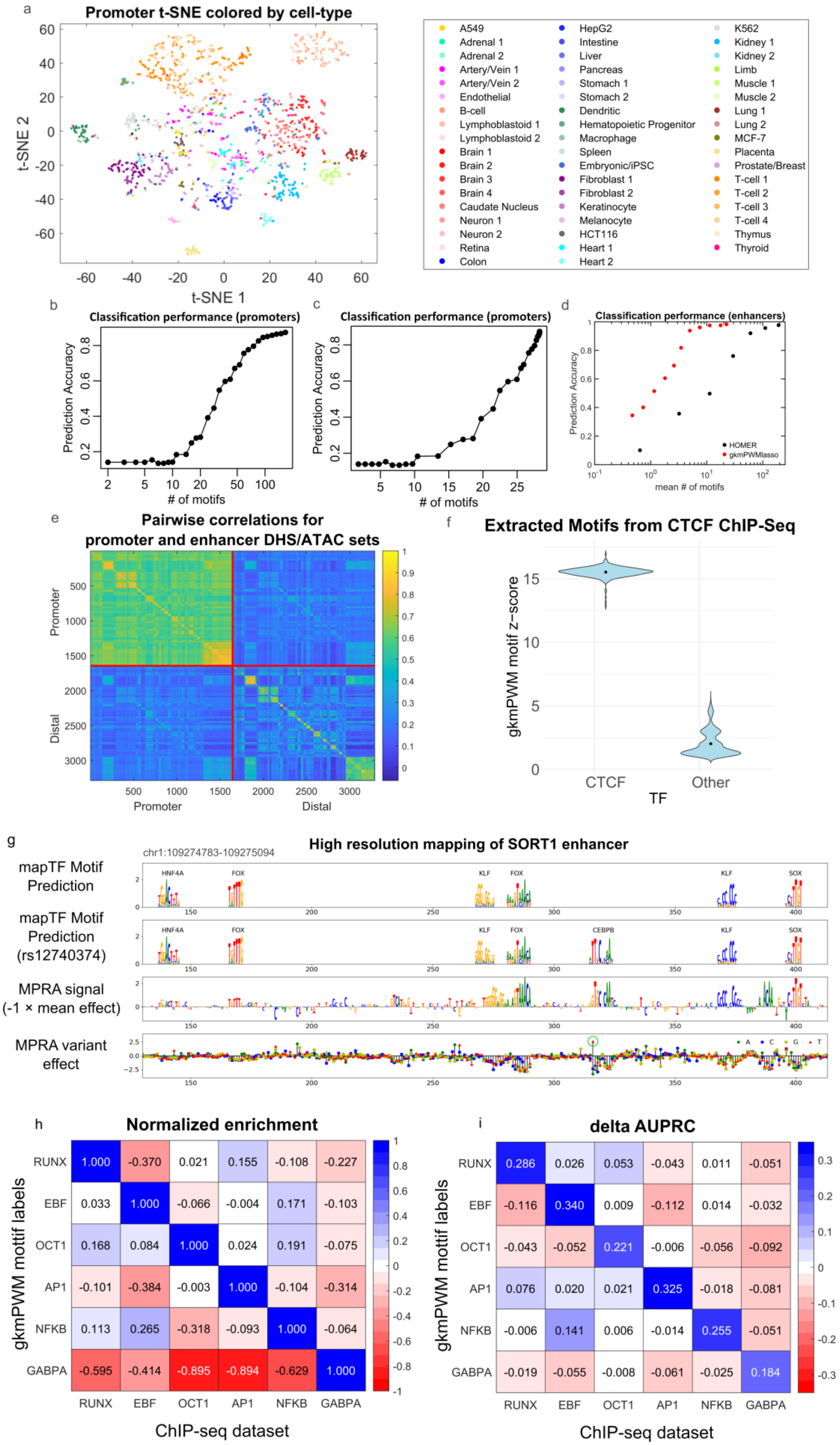

a
Promoter t-SNE colored by cell-type
t-SNE 2
60
40
20
0
-20
-40
-60
-60
-40
-20
0
20
40
60
t-SNE 1
A549
Adrenal 1
Adrenal 2
Artery/Vein 1
Artery/Vein 2
Endothelial
B-cell
Lymphoblastoid 1
Lymphoblastoid 2
Brain 1
Brain 2
Brain 3
Brain 4
Caudate Nucleus
Neuron 1
Neuron 2
Retina
Colon
HepG2
Intestine
Liver
Pancreas
Stomach 1
Stomach 2
Dendritic
Hematopoietic Progenitor
Macrophage
Spleen
Embryonic/iPSC
Fibroblast 1
Fibroblast 2
Keratinocyte
Melanocyte
HCT116
Heart 1
Heart 2
K562
Kidney 1
Kidney 2
Limb
Muscle 1
Muscle 2
Lung 1
Lung 2
MCF-7
Placenta
Prostate/Breast
T-cell 1
T-cell 2
T-cell 3
T-cell 4
Thymus
Thyroid
b
Classification performance (promoters)
Prediction Accuracy
0.8
0.6
0.4
0.2
2
5
10
20
50
100
# of motifs
c
Classification performance (promoters)
Prediction Accuracy
0.8
0.6
0.4
0.2
5
10
15
20
25
# of motifs
d
Classification performance (enhancers)
Prediction Accuracy
1
0.8
0.6
0.4
0.2
0
$10^{-1}$
$10^0$
$10^1$
$10^2$
mean # of motifs
HOMER
gkmPWMlasso
e
Pairwise correlations for
promoter and enhancer DHS/ATAC sets
Promoter
Distal
500
1000
1500
2000
2500
3000
500
1000
1500
2000
2500
3000
Promoter
Distal
1
0.9
0.8
0.7
0.6
0.5
0.4
0.3
0.2
0.1
0
f
Extracted Motifs from CTCF ChIP-Seq
gkmPWM motif z−score
15
10
5
0
CTCF
Other
TF
g
High resolution mapping of SORT1 enhancer
chr1:109274783-109275094
mapTF Motif Prediction
HNF4A
FOX
KLF
FOX
KLF
SOX
2
0
150
200
250
300
350
400
mapTF Motif Prediction (rs12740374)
HNF4A
FOX
KLF
FOX
CEBPB
KLF
SOX
2
0
150
200
250
300
350
400
MPRA signal (-1 × mean effect)
2
0
150
200
250
300
350
400
MPRA variant effect
2.5
0.0
−2.5
A
C
G
T
150
200
250
300
350
400
h
Normalized enrichment
gkmPWM mottif labels
RUNX 1.000 -0.370 0.021 0.155 -0.108 -0.227
EBF 0.033 1.000 -0.066 -0.004 0.171 -0.103
OCT1 0.168 0.084 1.000 0.024 0.191 -0.075
AP1 -0.101 -0.384 -0.003 1.000 -0.104 -0.314
NFKB 0.113 0.265 -0.318 -0.093 1.000 -0.064
GABPA -0.595 -0.414 -0.895 -0.894 -0.629 1.000
RUNX EBF OCT1 AP1 NFKB GABPA
ChIP-seq dataset
1
0.8
0.6
0.4
0.2
0
-0.2
-0.4
-0.6
-0.8
-1
i
delta AUPRC
gkmPWM mottif labels
RUNX 0.286 0.026 0.053 -0.043 0.011 -0.051
EBF -0.116 0.340 0.009 -0.112 0.014 -0.032
OCT1 -0.043 -0.052 0.221 -0.006 -0.056 -0.092
AP1 0.076 0.020 0.021 0.325 -0.018 -0.081
NFKB -0.006 0.141 0.006 -0.014 0.255 -0.051
GABPA -0.019 -0.055 -0.008 -0.061 -0.025 0.184
RUNX EBF OCT1 AP1 NFKB GABPA
ChIP-seq dataset
0.3
0.2
0.1
0
-0.1
-0.2
-0.3

**Supplemental Figure S2: Promoter and enhancer gkm-SVM weight similarity and ChIP-seq validation of mapTF predictions.** **a)** t-SNE clustering (with Jaccard distance) of promoter datasets using gkmPWMlasso motifs as binary features. Datasets somewhat cluster by cell-type, but not nearly to the degree of the distal enhancer datasets. **b)** The performance of the Bernoulli Naïve Bayes Classifier on predicting the cell/tissue cluster of the dataset using promoter motifs. Promoter prediction accuracy is low because promoter sequences are very similar across tissues. **c)** Same plot as (b) but plotted against the average number of motifs per cluster (a motif was considered to be in a cluster if at least half of the models in learned that motif). **d)** Classification performance using HOMER motifs instead of gkmPWM (as in **Fig. 4d**) requires many more motifs to achieve the same accuracy, because of the redundancy of HOMER reported motifs. **e)** All pairwise Pearson correlation of all promoter and enhancer gkm-SVM model gkm-SVM gapped kmer weights (11,7). Datasets are ordered by their assigned cluster. Promoter models across all cell-types are considerably more similar (mean pairwise correlation = 0.604) compared to enhancers (mean pairwise correlation = 0.243). **f)** A violin plot of the gkmPWM motif z-score of the CTCF motif versus all other motifs in every CTCF ChIP-Seq dataset. The CTCF motif is by far the most predictive motif in each CTCF ChIP-Seq dataset. **g)** Saturation mutagenesis of the SORT1 enhancer and the predicted TFBS. A gkm-SVM model trained on HepG2 was used for the mapTF predictions. The rs12740374 G->T mutation which creates a predicted CEBP binding site is shown with the green circle. **h)** We trained a GM12878 distal enhancer model, extracted motifs, and then mapped those motifs to the top 10,000 distal DHS peaks using mapTF. The normalized difference in average read counts of mapTF motif positive DHS peaks and motif negative DHS peaks is shown. **i)** For the same GM12878 model and mapTF motif predictions in **(h)**, we classified each DHS as positive for TF binding if it overlapped a TF ChIP-seq peak for that factor, and negative if it did not. We generated a predicted TF binding score using the sum of mapTF occurrences within each peak and calculated the AUPRC for the mapTF score’s ability to predict TF ChIP-seq positive DHS peaks. The heatmap shows the normalized difference between the measured AUPRC and the AUPRC of random assortment (delta AUROC). The difference was normalized by dividing by one minus the AUPRC of random assortment (the maximum possible gain in AUPRC).

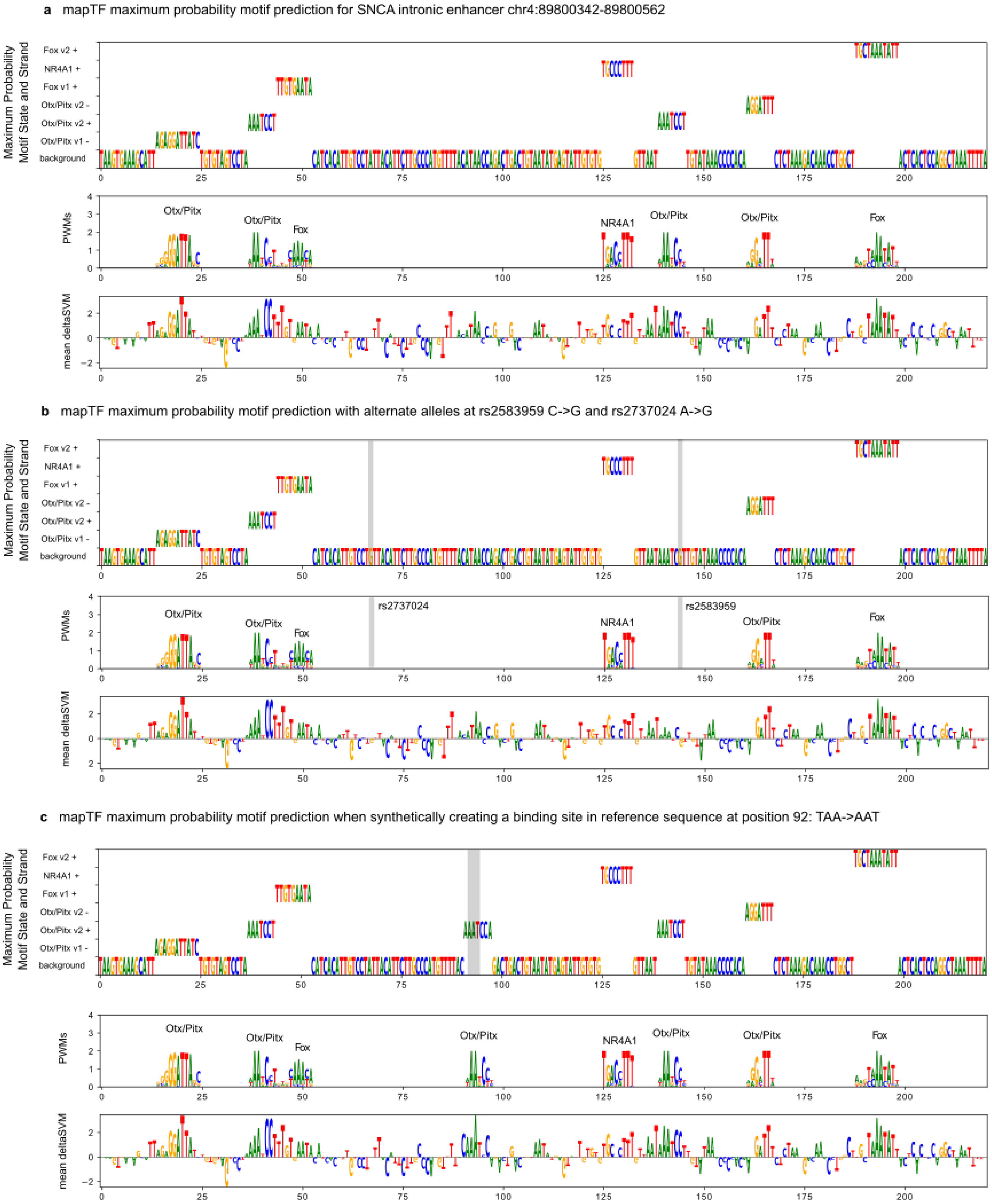


**Supplemental Figure S3: Examples of mapTF predictions in the human intronic SNCA enhancer**. mapTF predicted state (motif vs BG) on the human SNCA enhancer and sequence variants. **a)** On the WT enhancer mapTF predicts an Otx/Pitx motif, which is **b)** disrupted by the Parkinson’s disease associated SNP rs2583969. The linked (LD) SNP rs2737024 is not predicted to alter TF binding. **c)** To demonstrate the sensitivity of mapTF, we introduce a hypothetical 3bp inversion introducing an Otx/Pitx motif. Models were trained on mouse midbrain ATAC.[44]

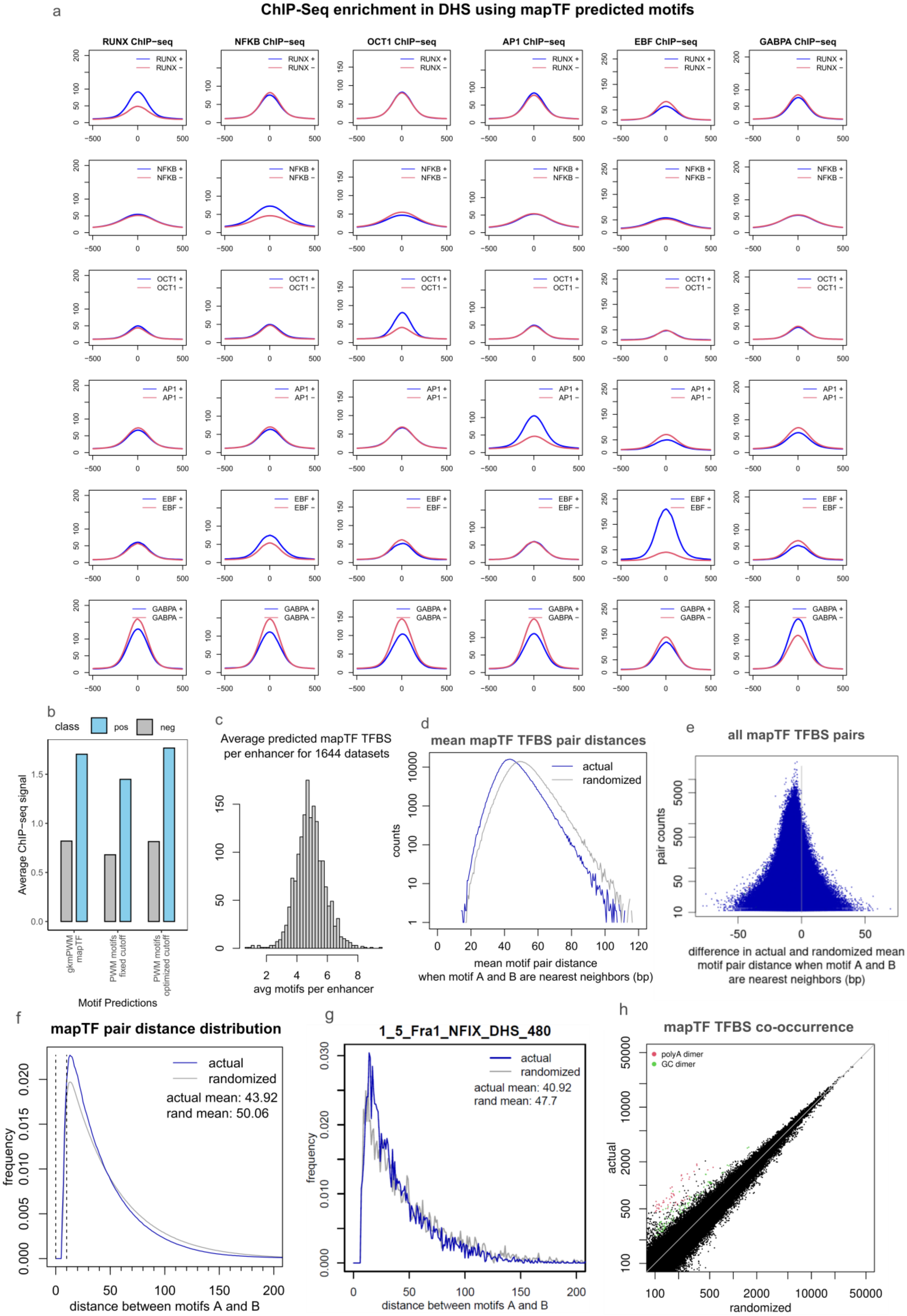

a
ChIP-Seq enrichment in DHS using mapTF predicted motifs
RUNX ChIP−seq
NFKB ChIP−seq
OCT1 ChIP−seq
AP1 ChIP−seq
EBF ChIP−seq
GABPA ChIP−seq
RUNX +
RUNX −
NFKB +
NFKB −
OCT1 +
OCT1 −
AP1 +
AP1 −
EBF +
EBF −
GABPA +
GABPA −
−500 0 500
b
class pos neg
Average ChIP−seq signal
0.0 0.5 1.0 1.5
gkmPWM mapTF
PWM motifs fixed cutoff
PWM motifs optimized cutoff
Motif Predictions
c
Average predicted mapTF TFBS per enhancer for 1644 datasets
0 50 100 150
2 4 6 8
avg motifs per enhancer
d
mean mapTF TFBS pair distances
actual
randomized
counts
1 10 100 1000 10000
0 20 40 60 80 100 120
mean motif pair distance when motif A and B are nearest neighbors (bp)
e
all mapTF TFBS pairs
pair counts
10 50 500 5000
-50 0 50
difference in actual and randomized mean motif pair distance when motif A and B are nearest neighbors (bp)
f
mapTF pair distance distribution
actual
randomized
actual mean: 43.92
rand mean: 50.06
frequency
0.000 0.005 0.010 0.015 0.020
0 50 100 150 200
distance between motifs A and B
g
1_5_Fra1_NFIX_DHS_480
actual
randomized
actual mean: 40.92
rand mean: 47.7
frequency
0.000 0.010 0.020 0.030
0 50 100 150 200
distance between motifs A and B
h
mapTF TFBS co-occurrence
polyA dimer
GC dimer
actual
100 500 2000 10000 50000
100 500 2000 10000 50000
randomized

**Supplemental Figure S4: mapTF validation with ChIP-seq and Enhancer TFBS properties. a)** For the GM12878 model and mapTF predictions described in Supplemental Fig. 2gh, the average ChIP-seq signal (columns) over DHS peaks that were positive or negative for each gkmPWM mapTF motif prediction (rows) are shown. The diagonal elements where the mapTF motif matches the ChIP-seq factor show greatest enrichment. **b**) To quantify this signal enrichment, we calculated the mean matched ChIP-seq TF signal when mapTF motif predictions are present or absent, and compared this signal difference to known PWM motif scores, which require a threshold to predict presence or absence of the motif. For a fixed threshold, mapTF enrichment is greater, but when the threshold is optimized separately for each motif, the PWM enrichment is comparable to mapTF. **c)** The number of motifs mapped per sequence for all 1644 distal enhancer DNase/ATAC-seq datasets (mean = 4.90, std = 0.974). **d)** Mean distribution of distances between pairs (A and B) of distal enhancer mapTF motif predictions when A and B are nearest neighbors, over all 1644 datasets, including all homo- and heterodimer motif pairs. The null distance distribution in blue was generated by randomizing the mapTF motif positions within each sequence, preserving motif combinatorial composition, removing repeats and motifs that overlapped, and disallowing overlap while randomizing positions. Low information overlapping motifs predicted within repetitive polyA and poly GC sequences often have lower than expected mean inter-motif distance and were removed. **e)** Scatterplot of mean motif distance for all pairs. While less frequently co-occurring pairs are noisy, there is a modest shift toward motif clustering compared to random. Each dot is a motif pair in one experiment. **f)** The distribution of actual motif pair distances averaged over all pairs. There is a modest enrichment for motif pairs to be close (<40bp) compared to randomized positions. **g)** Example of actual motif pair distance and randomized distance distributions for a frequently occurring motif pair (Fra1 (AP-1) and NFIX (half-site)). **h)** Actual co-occurrence of mapTF motif predictions within peaks is comparable to motif co-occurrence if motifs are randomly shuffled among peaks in one experiment. For both the actual (x-axis) mapTF predictions and randomized (y-axis) assignment of the same number of motifs to any peak in the set, we counted the number of instances of peaks that had a predicted instance of both motif A and motif B. Since the points fall along the diagonal, there are very few pairs of motifs in one experiment that occur together more than expected by chance. The only motifs that co-occur in the same peaks more than random chance are repetitive polyA and GC sequences. Each dot is a motif pair in one experiment.

a https://beerlab.org/gkmpwm/expt_table.html

**TFBS predictions in 1644 experiments**

| expt | cluster | ENCODE_link | AUROC | gkmPWMlasso ouput | gkmPWM ouput | TFBS_predictions | name |
|---|---|---|---|---|---|---|---|
| DHS_1065 | T-cell 2 | ENCSR478SWA | 0.8855 | DHS_1065 gkmPWMlasso output | DHS_1065 gkmPWM output | DHS_1065 TFBS tracks | activated_CD4_positive,_naive_ |
| DHS_1212 | T-cell 2 | ENCSR935HEI | 0.8859 | DHS_1212 gkmPWMlasso output | DHS_1212 gkmPWM output | DHS_1212 TFBS tracks | activated_CD4-positive,_alpha- |
| DHS_389 | Heart 1 | ENCSR305UJX | 0.9048 | DHS_389 gkmPWMlasso output | DHS_389 gkmPWM output | DHS_389 TFBS tracks | heart |
| ATAC_170 | Heart 1 | ENCSR710SMN | 0.8714 | ATAC_170 gkmPWMlasso output | ATAC_170 gkmPWM output | ATAC_170 TFBS tracks | heart_right_ventricle |
| ATAC_180 | Heart 1 | ENCSR177JWR | 0.9012 | ATAC_180 gkmPWMlasso output | ATAC_180 gkmPWM output | ATAC_180 TFBS tracks | right_cardiac_atrium |
| ATAC_181 | Heart 1 | ENCSR053SGP | 0.8988 | ATAC_181 gkmPWMlasso output | ATAC_181 gkmPWM output | ATAC_181 TFBS tracks | heart_right_ventricle |
| ATAC_184 | Heart 1 | ENCSR074WMH | 0.8974 | ATAC_184 gkmPWMlasso output | ATAC_184 gkmPWM output | ATAC_184 TFBS tracks | Right_ventricle_myocardium_sup |
| ATAC_185 | Heart 1 | ENCSR563ZNI | 0.9060 | ATAC_185 gkmPWMlasso output | ATAC_185 gkmPWM output | ATAC_185 TFBS tracks | heart_right_ventricle |

b **DHS_389 gkmPWMlasso output**

| N | ID | Motif | W | Z | I |
|---|---|---|---|---|---|
| 1 | 84 | MEF2 | 0.32 | 9.48 | 0.52 |
| 2 | 1619 | NFIA | 0.30 | 8.78 | 0.10 |
| 3 | 1079 | Tcf12 | 0.33 | 8.19 | 0.16 |
| 4 | 929 | NF1 | 1.00 | 6.97 | 1.00 |
| 5 | 1119 | Tbx20 | 0.39 | 5.43 | 0.30 |
| 6 | 963 | Gata1 | 0.34 | 5.39 | 0.24 |
| 7 | 1068 | GRE | 0.42 | 4.82 | 0.28 |
| 8 | 1882 | TFAP4 | 0.05 | 4.36 | 0.01 |
| 9 | 1359 | FERD3L | 0.01 | 4.22 | 0.00 |
| 10 | 1526 | JUND | 0.07 | 4.08 | 0.02 |
| 11 | 1273 | CEBPA | 0.12 | 3.67 | 0.03 |
| 12 | 1751 | Rarg | 0.05 | 3.12 | 0.02 |
| 13 | 10 | MEF2 | 0.03 | 3.11 | 0.03 |
| 14 | 1747 | Rarb | 0.01 | 3.09 | 0.01 |
| 15 | 1897 | THRB | 0.07 | 3.03 | 0.02 |
| 16 | 825 | EBF1 | 0.11 | 2.88 | 0.04 |
| 17 | 1455 | HLF | 0.11 | 2.85 | 0.03 |
| 18 | 1194 | ZBTB18 | 0.14 | 2.79 | 0.05 |
| 19 | 1015 | NF1:FOXA1 | 0.17 | 2.75 | 0.07 |
| 20 | 8 | NR1H2:RXRA | 0.01 | 2.72 | 0.00 |
| 21 | 289 | Stat3 | 0.11 | 2.49 | 0.05 |
| 22 | 309 | Nkx2-2 | 0.20 | 2.44 | 0.09 |
| 23 | 1905 | USF1 | 0.13 | 2.34 | 0.06 |
| 24 | 409 | ATF | 0.14 | 2.15 | 0.04 |
| 25 | 421 | Zfp281 | -0.35 | -2.48 | 0.25 |
| 26 | 426 | Zbtb7b | -0.30 | -2.51 | 0.18 |
| 27 | 640 | DELTAEF1 | -0.71 | -4.41 | 0.27 |
| 28 | 155 | E47 | -0.14 | -4.52 | 0.04 |
| 29 | 339 | AREB6 | -0.28 | -5.09 | 0.11 |
| 30 | 251 | AREB6 | -0.19 | -5.47 | 0.07 |

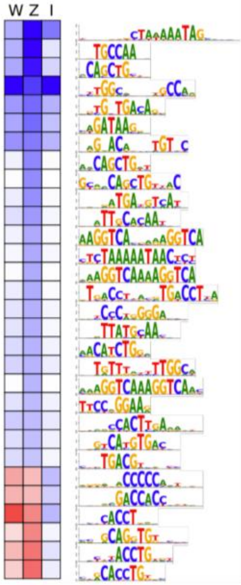


c **TFBS prediction tracks for DHS_389 heart**

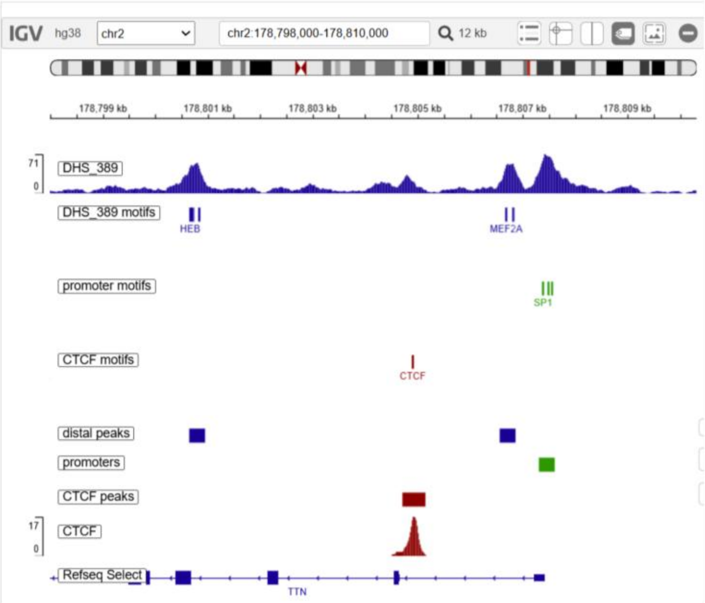


**Supplemental Figure S5: gkmPWM predictions and motif mapping for all 1644 ENCODE chromatin accessibility datasets. a)** All gkmPWM motif predictions are accessible from https://beerlab.org/gkmpwm/expt_table.html and are also available on the ENCODE portal. b) gkmPWMlasso and gkmPWM motif predictions. **c)** Interactive IGV browser with mapTF motif predictions and signal tracks in all chromatin accessible peaks in all ENCODE cell/tissues.

a

Synthetic tests of ability to detect position and orientation constraints between seeded motifs

I: IRF

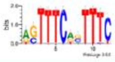

R: RUNX

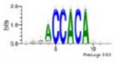

| Seed two motifs in background sequence and select for constraint | | | test set AUROC | |
|---|---|---|---|---|
| Type of test | Positive set | Negative set | RCmax | gkm-SVM |
| Presence | I & R | no I & no R | 1.0 | 1.0 |
| Position | 20<I<80 & 120<R<180 | I & R & not in pos set | 0.996 | 0.503 |
| Relative Position | I & R dist <= 50 | I & R dist >= 100 | 0.998 | 0.511 |
| Orientation | I+ & R+ dist <= 20* | I- & R- dist <= 20 | 1.0 | 0.503** |
| Co-orientation | I+ & R+ dist <= 20 | I+ & R- dist <= 20 | 0.999 | 0.720† |

* +/- indicates strand orientation of motif, e.g. I+ = TTTC--TTTC, I- = GAAA--GAAA, R+ = ACCACA, R- = TGTGGT

** gkm-SVM AUROC is 1.0 if we set the parameter addRC=FALSE (e.g. for RNA), default is TRUE (for DNA)

† gkm-SVM learns spanning kmers ACCACAGTTTC, CCACAAGTTTC, etc. with positive weights and AAACTACCACA, ACCACATGAAA etc. with negative weights

b

**RCmax extracted motifs (gkmPWMlasso)**

| N | ID | Motif | W | Z | I |
|---|---|---|---|---|---|
| 1 | 1091 | ISRE | 0.38 | 11.43 | 0.17 |
| 2 | 844 | NFKB1 | 0.67 | 11.33 | 0.62 |
| 3 | 1217 | PU.1:IRF8 | 0.19 | 10.42 | 0.04 |
| 4 | 853 | PU1 | 0.44 | 9.56 | 0.31 |
| 5 | 1522 | JUN | 0.54 | 8.54 | 0.47 |
| 6 | 1825 | SPIC | 0.24 | 8.43 | 0.03 |
| 7 | 998 | RUNX | 1.00 | 8.40 | 1.00 |
| 8 | 955 | bZIP:IRF | 0.82 | 7.89 | 0.35 |
| 9 | 1513 | IRF9 | 0.06 | 7.45 | 0.03 |
| 10 | 1503 | IKZF1 | 0.22 | 4.89 | 0.03 |
| 11 | 942 | ETS:RUNX | 0.17 | 3.67 | 0.08 |
| 12 | 1074 | T1ISRE | 0.08 | 3.67 | 0.03 |
| 13 | 825 | EBF1 | 0.08 | 3.26 | 0.01 |
| 14 | 86 | ELK1 | 0.11 | 2.96 | 0.01 |
| 15 | 279 | Eomes | 0.14 | 1.80 | 0.03 |
| 16 | 1579 | MITF | 0.11 | 1.40 | 0.03 |
| 17 | 500 | Hoxd10 | -0.29 | -1.45 | 0.07 |
| 18 | 176 | Zfp410 | -0.23 | -1.46 | 0.10 |
| 19 | 1922 | ZBTB26 | -0.28 | -1.57 | 0.06 |
| 20 | 1261 | BCL6B | -0.00 | -1.65 | 0.00 |
| 21 | 599 | NFAT-Q6 | -0.81 | -2.06 | 0.24 |
| 22 | 1150 | TEAD | -0.62 | -2.72 | 0.27 |

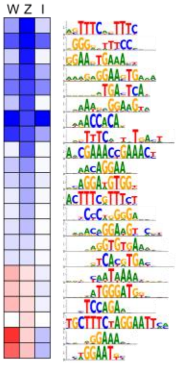


c

1) Insert PWM instances at random positions into hg38 negative sequence

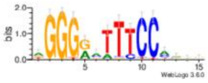


NFKB

ref: ..GAGGCTTACAGAAGTGTTT**TGGGGATTTCCAGGC**AGAAGTGAAAGGTGTTTTAGACACCA..
pos alt: ..GAGGCTTACAGAAGTGTTT**TGGCGATTTCCAGGC**AGAAGTGAAAGGTGTTTTAGACACCA..

2) Disrupt bases within motifs to generate positive dsQTLs

ref: ..GAGGCTTACAGAAGTGTTT**TGGGGATTTCCAGGC**AGAAGTGAAAGGTGTTTTAGACACCA..
neg alt: ..GAGGCTTACAGAAGTGTTT**TGGCGATTTCCAGGC**AGAAGTGAAAGGTGTTTT**C**GACACCA..

3) Disrupt bases outside of motifs to generate negative dsQTLs

4) Score (ref, pos alt, neg alt) sequences with full gkm-SVM model (SVM score)

5) Score (ref, pos alt, neg alt) sequences with full RCmax DNN model (Final layer positive class probability)

6) Calculate positive dsQTL score distribution: |Score(ref)-Score(pos alt)| positive dsQTLs

7) Calculate negative dsQTL score distribution: |Score(ref)-Score(neg alt)| negative dsQTLs

8) Calculate AUPRC for gkm-SVM scores on positive and negative class

9) Calculate AUPRC for RCmax scores on positive and negative class

d

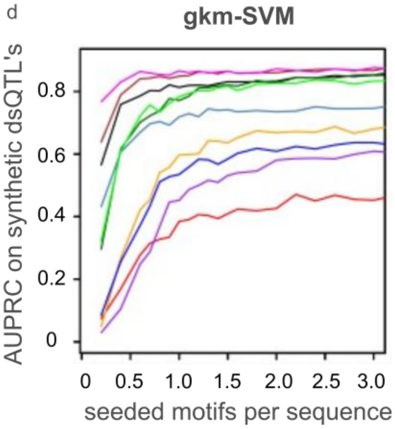


e

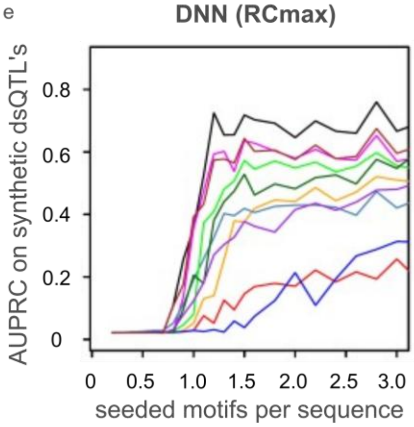


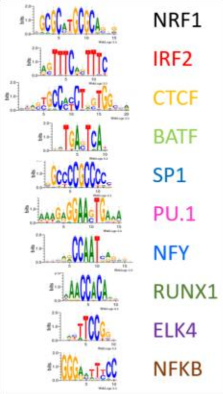


f

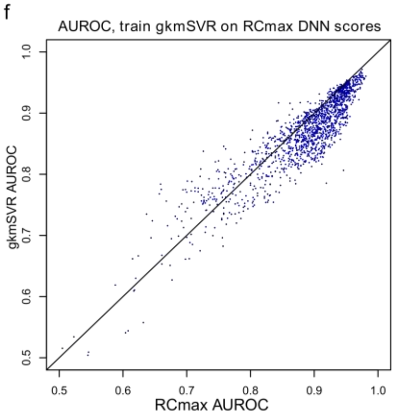


g

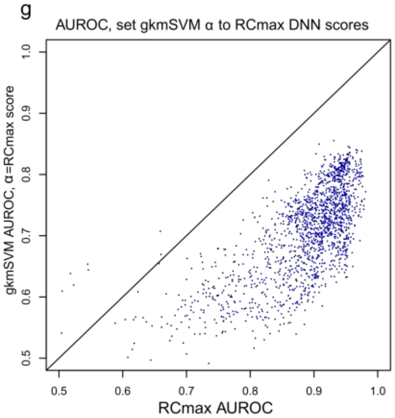


h

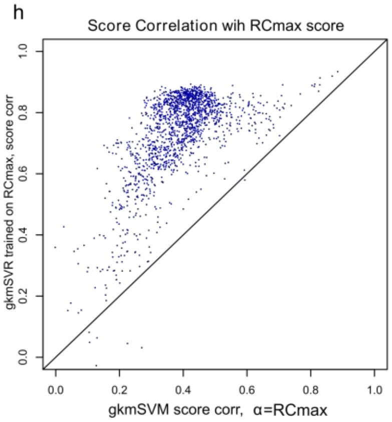

**Supplemental Figure S6: Synthetic dsQTL evaluation and gkmPWM applied to DNN. (a)** We performed synthetic tests with positive and negative sets determined by rigid spatial and orientation constraints between two seeded motifs. In all cases RCmax can perfectly learn these constraints, while gkm-SVM can only detect the combined presence of motifs, and co-orientation when the two motifs are close enough that some gapped-kmers can span the pair of motifs. **(b)** Extracted motifs with gkmPWMlasso on a GM12878 distal enhancer RCmax (DNN) model. We train a gkm-SVR support vector regression model on the RCmax score of each sequence to generate a gapped k-mer weight vector corresponding to the RCmax score function, and then run gkmPWMlasso on this gkm-SVR weight vector to extract motifs. **(c)** Schematic of method to generate synthetic dsQTLs and evaluate their detection by gkmSVM and the DNN RCmax. **(d,e)** Training on synthetic sequences varying the number of seeded motifs per sequence and evaluating the AUPRC of predicting disruption of a motif (synthetic dsQTL). For a wide range of difficulty, gkm-SVM **(d)** more sensitively detects motifs and predicts motif disruption compared to RCmax **(e)**, especially when the motifs are less frequent. Shown is the AUPRC for model score changes induced by a one base mutation disrupting exactly one seeded motif (averaging over 1000 examples for each) from each model, vs. mutations which do not disrupt a seeded motif. **(f-h)** To apply gkmPWM to DNN models, we compare two methods to extract gapped-kmer weight vector from a DNN model. Method 1 (training a gkm-SVR regression model on the DNN scores and then extracting motifs from the regression model weight vector) generates a more reliable representation of the DNN score function than Method 2: a simpler approach, generating an SVM model by setting the SVM $\alpha_i$’s equal to the DNN score for each sequence (method 2: “$\alpha_i$=DNN score”). **(f)** The AUROC of the gkm-SVR model using method 1 is very similar to the DNN AUROC, while **(g)** the AUROC using method 2 is significantly lower**.** **(h)** In addition, the gkm-SVR scores of method 1 (y-axis) are more highly correlated with the DNN scores than using method 2 (x-axis).

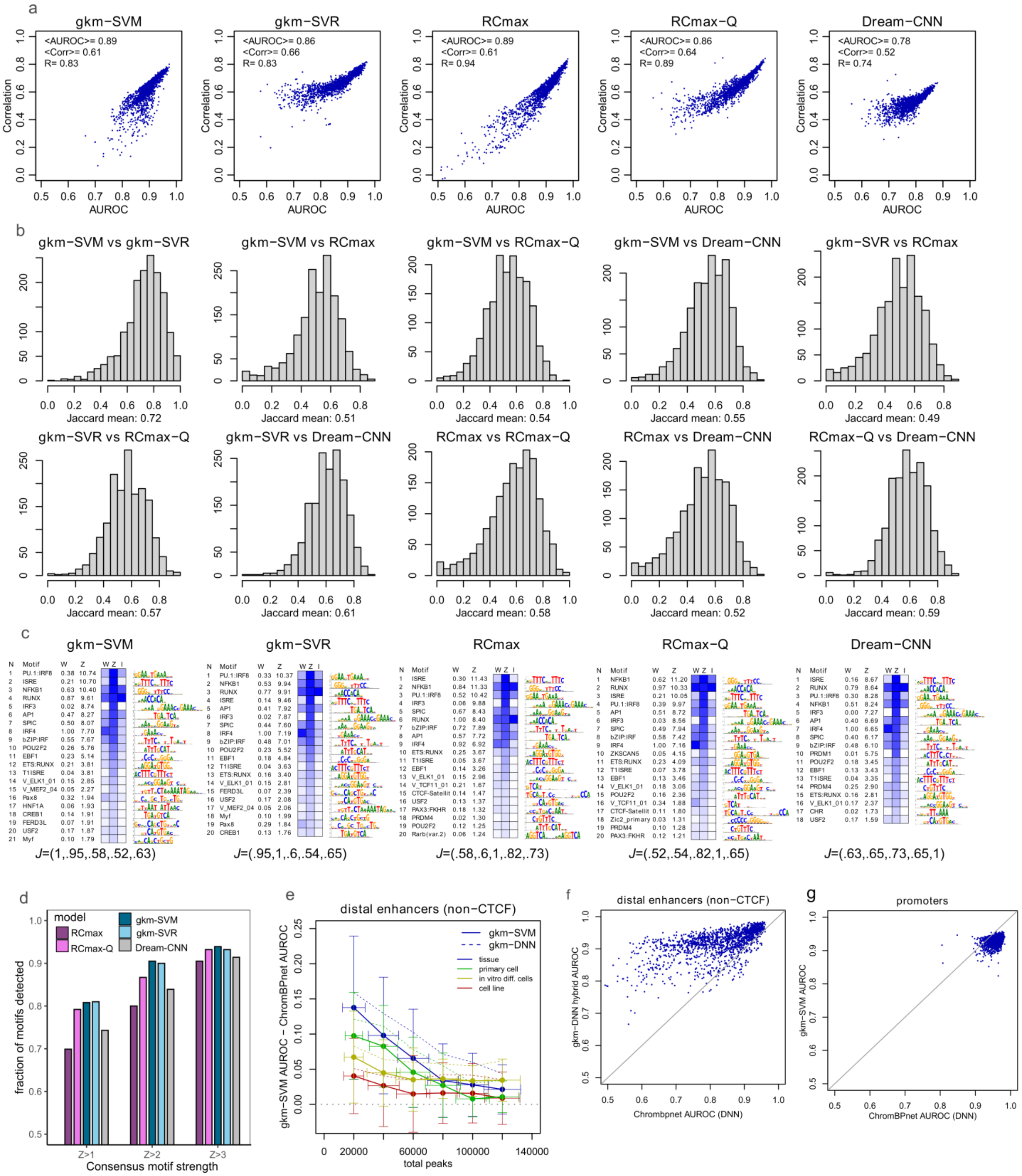



**Supplemental Figure S7: Comparisons of performance and motif detection by DNNs, and training on continuous scores. a)** We trained 5 models (gkm-SVM, gkm-SVR, RCmax, RCmax-Q, and Dream-CNN) and assess class prediction (AUROC) and quantitative signal prediction (Correlation) on all 1644 datasets. All models that achieve high AUROC also achieve high Correlation. **b)** We extracted motifs from each of these models and compare Jaccard Index of motif sets detected over all 1644 datasets (mean Jaccard Index shown below each histogram). **c)** gkmPWM extracted motifs for each model trained on GM12878 (DHS_553), and Jaccard indices compared to the other models, $J$, in the same order shown. Even for Jaccard index ~0.6, all models agree on all the strongest motifs. **d)** Over all 1644 datasets, consensus motifs, defined to be detected by 2 or more of the 5 methods (gkm-SVM, gkm-SVR, RCmax, RCmax-Q, and Dream-CNN), are most reliably detected by gkm-SVM, and all models detect ~90% of the strongest motifs ($Z>3$) **e)** Classification performance of 4 models (gkm-SVM, RCmax, gkm-DNN hybrid, and ChromBPNet (CBPnet) on all 1644 distal enhancer and promoter sets. ChromBPNet models have the lowest performance on distal enhancers, but compensate in overall performance on promoters, where DNase-seq and ATAC-seq signal is strongest, but where regulatory logic is not cell type specific. **f)** gkm-DNN hybrid outperforms ChromBPNet on distal enhancers. **g)** ChromBPNet outperforms gkm-SVM slightly on promoters, but on promoters both models do very well, and the performance differences on promoters are modest compared to the large performance differences on distal enhancers.

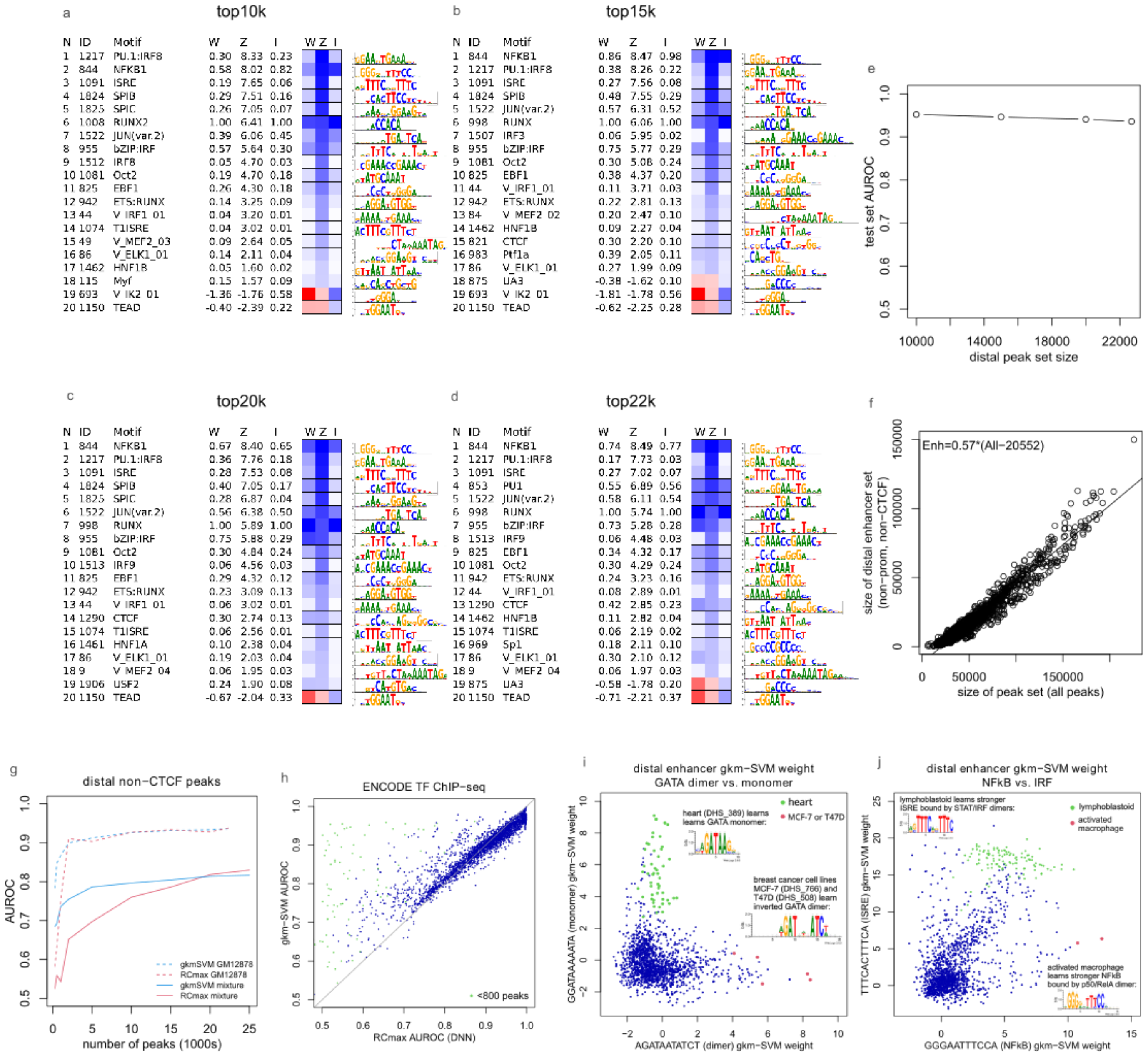

a top10k

| N | ID | Motif | W | Z | I |
|---|---|---|---|---|---|
| 1 | 1217 | PU.1:IRF8 | 0.30 | 8.33 | 0.23 |
| 2 | 844 | NFKB1 | 0.58 | 8.02 | 0.82 |
| 3 | 1091 | ISRE | 0.19 | 7.65 | 0.06 |
| 4 | 1824 | SPIB | 0.29 | 7.51 | 0.16 |
| 5 | 1825 | SPIC | 0.26 | 7.05 | 0.07 |
| 6 | 1008 | RUNX2 | 1.00 | 6.41 | 1.00 |
| 7 | 1522 | JUN(var.2) | 0.39 | 6.06 | 0.45 |
| 8 | 955 | bZIP:IRF | 0.57 | 5.64 | 0.30 |
| 9 | 1512 | IRF8 | 0.05 | 4.70 | 0.03 |
| 10 | 1081 | Oct2 | 0.19 | 4.70 | 0.18 |
| 11 | 825 | EBF1 | 0.26 | 4.30 | 0.18 |
| 12 | 942 | ETS:RUNX | 0.14 | 3.25 | 0.09 |
| 13 | 44 | V_IRF1_01 | 0.04 | 3.20 | 0.01 |
| 14 | 1074 | T1ISRE | 0.04 | 3.02 | 0.01 |
| 15 | 49 | V_MEF2_03 | 0.09 | 2.64 | 0.05 |
| 16 | 86 | V_ELK1_01 | 0.14 | 2.11 | 0.04 |
| 17 | 1462 | HNF1B | 0.05 | 1.60 | 0.02 |
| 18 | 115 | Myf | 0.15 | 1.57 | 0.09 |
| 19 | 693 | V_IK2_01 | -1.36 | -1.76 | 0.58 |
| 20 | 1150 | TEAD | -0.40 | -2.39 | 0.22 |

b top15k

| N | ID | Motif | W | Z | I |
|---|---|---|---|---|---|
| 1 | 844 | NFKB1 | 0.86 | 8.47 | 0.98 |
| 2 | 1217 | PU.1:IRF8 | 0.38 | 8.26 | 0.22 |
| 3 | 1091 | ISRE | 0.27 | 7.56 | 0.08 |
| 4 | 1824 | SPIB | 0.48 | 7.55 | 0.29 |
| 5 | 1522 | JUN(var.2) | 0.57 | 6.31 | 0.52 |
| 6 | 998 | RUNX | 1.00 | 6.06 | 1.00 |
| 7 | 1507 | IRF3 | 0.06 | 5.95 | 0.02 |
| 8 | 955 | bZIP:IRF | 0.75 | 5.77 | 0.29 |
| 9 | 1081 | Oct2 | 0.30 | 5.08 | 0.24 |
| 10 | 825 | EBF1 | 0.38 | 4.37 | 0.20 |
| 11 | 44 | V_IRF1_01 | 0.11 | 3.71 | 0.03 |
| 12 | 942 | ETS:RUNX | 0.22 | 2.81 | 0.13 |
| 13 | 84 | V_MEF2_02 | 0.20 | 2.47 | 0.10 |
| 14 | 1462 | HNF1B | 0.09 | 2.27 | 0.04 |
| 15 | 821 | CTCF | 0.30 | 2.20 | 0.10 |
| 16 | 983 | Ptf1a | 0.39 | 2.05 | 0.11 |
| 17 | 86 | V_ELK1_01 | 0.27 | 1.99 | 0.09 |
| 18 | 875 | UA3 | -0.38 | -1.62 | 0.10 |
| 19 | 693 | V_IK2_01 | -1.81 | -1.78 | 0.56 |
| 20 | 1150 | TEAD | -0.62 | -2.25 | 0.28 |

c top20k

| N | ID | Motif | W | Z | I |
|---|---|---|---|---|---|
| 1 | 844 | NFKB1 | 0.67 | 8.40 | 0.65 |
| 2 | 1217 | PU.1:IRF8 | 0.36 | 7.76 | 0.18 |
| 3 | 1091 | ISRE | 0.28 | 7.53 | 0.08 |
| 4 | 1824 | SPIB | 0.40 | 7.05 | 0.17 |
| 5 | 1825 | SPIC | 0.28 | 6.87 | 0.04 |
| 6 | 1522 | JUN(var.2) | 0.56 | 6.38 | 0.50 |
| 7 | 998 | RUNX | 1.00 | 5.89 | 1.00 |
| 8 | 955 | bZIP:IRF | 0.75 | 5.88 | 0.29 |
| 9 | 1081 | Oct2 | 0.30 | 4.84 | 0.24 |
| 10 | 1513 | IRF9 | 0.06 | 4.56 | 0.03 |
| 11 | 825 | EBF1 | 0.29 | 4.32 | 0.12 |
| 12 | 942 | ETS:RUNX | 0.23 | 3.09 | 0.13 |
| 13 | 44 | V_IRF1_01 | 0.06 | 3.02 | 0.01 |
| 14 | 1290 | CTCF | 0.30 | 2.74 | 0.13 |
| 15 | 1074 | T1ISRE | 0.06 | 2.56 | 0.01 |
| 16 | 1461 | HNF1A | 0.10 | 2.38 | 0.04 |
| 17 | 86 | V_ELK1_01 | 0.19 | 2.03 | 0.04 |
| 18 | 9 | V_MEF2_04 | 0.06 | 1.95 | 0.03 |
| 19 | 1906 | USF2 | 0.24 | 1.90 | 0.08 |
| 20 | 1150 | TEAD | -0.67 | -2.04 | 0.33 |

d top22k

| N | ID | Motif | W | Z | I |
|---|---|---|---|---|---|
| 1 | 844 | NFKB1 | 0.74 | 8.49 | 0.77 |
| 2 | 1217 | PU.1:IRF8 | 0.17 | 7.73 | 0.03 |
| 3 | 1091 | ISRE | 0.27 | 7.02 | 0.07 |
| 4 | 853 | PU1 | 0.55 | 6.89 | 0.56 |
| 5 | 1522 | JUN(var.2) | 0.58 | 6.11 | 0.54 |
| 6 | 998 | RUNX | 1.00 | 5.74 | 1.00 |
| 7 | 955 | bZIP:IRF | 0.73 | 5.28 | 0.28 |
| 8 | 1513 | IRF9 | 0.06 | 4.48 | 0.03 |
| 9 | 825 | EBF1 | 0.34 | 4.32 | 0.17 |
| 10 | 1081 | Oct2 | 0.30 | 4.29 | 0.24 |
| 11 | 942 | ETS:RUNX | 0.24 | 3.23 | 0.16 |
| 12 | 44 | V_IRF1_01 | 0.08 | 2.89 | 0.01 |
| 13 | 1290 | CTCF | 0.42 | 2.85 | 0.23 |
| 14 | 1462 | HNF1B | 0.11 | 2.82 | 0.04 |
| 15 | 1074 | T1ISRE | 0.06 | 2.19 | 0.02 |
| 16 | 969 | Sp1 | 0.18 | 2.11 | 0.10 |
| 17 | 86 | V_ELK1_01 | 0.30 | 2.10 | 0.12 |
| 18 | 9 | V_MEF2_04 | 0.06 | 1.97 | 0.03 |
| 19 | 875 | UA3 | -0.58 | -1.78 | 0.20 |
| 20 | 1150 | TEAD | -0.71 | -2.21 | 0.37 |



**Supplemental Figure S8: Comparisons of performance and motif detection by gkmSVM as training set size is increased. (a-d)** We trained gkm-SVM on increasingly deep GM12878 peak sets (top 10k, 15k, 20k, and 22k distal peaks) and extracted motifs with gkmPWM. **e)** With larger training sets, performance degrades only slightly, because some weak peaks are noisier. **f)** 34% of DHS/ATAC datasets do not have more than 10k distal enhancer peaks, as approximately 20k peaks are promoters, and approximately 43% of non-promoter peaks are CTCF binding sites (averaged over all ENCODE experiments). **g)** A possible explanation for the superior performance of gkm-SVM on most tissue samples is that complex tissues require more peaks to train an accurate model, as shown by a training on a synthetic mixture of 5 cell types. Dashed lines show performance vs. peak number for gkm-SVM and RCmax trained on GM12878. Solid lines show performance vs. peak number for gkm-SVM and RCmax trained on a mixture of 5 cell lines (GM12878, K562, HepG2, H1, and IMR-90). **h)** Comparison of AUROC for gkm-SVM and RCmax trained on ENCODE TF ChIP-seq datasets (n=2879). Performance is comparable, except that RCmax struggles when the number of peaks is low (green). **i)** Comparison of gapped kmer weights mapping to GATA monomers with stronger activity in heart, but mapping to inverted GATA dimers with stronger activity in breast cancer cell lines MCF-7 and T47D. Each point is one DHS/ATAC experiment. **j)** Comparison of gapped kmer weights with stronger activity of ISRE (tandem dimers of TTTC) when in lymphoblastoid cell lines, but stronger activity of NFkB binding sites recognized by the p50/RelA dimer in activated macrophages. Each point is one DHS/ATAC experiment.

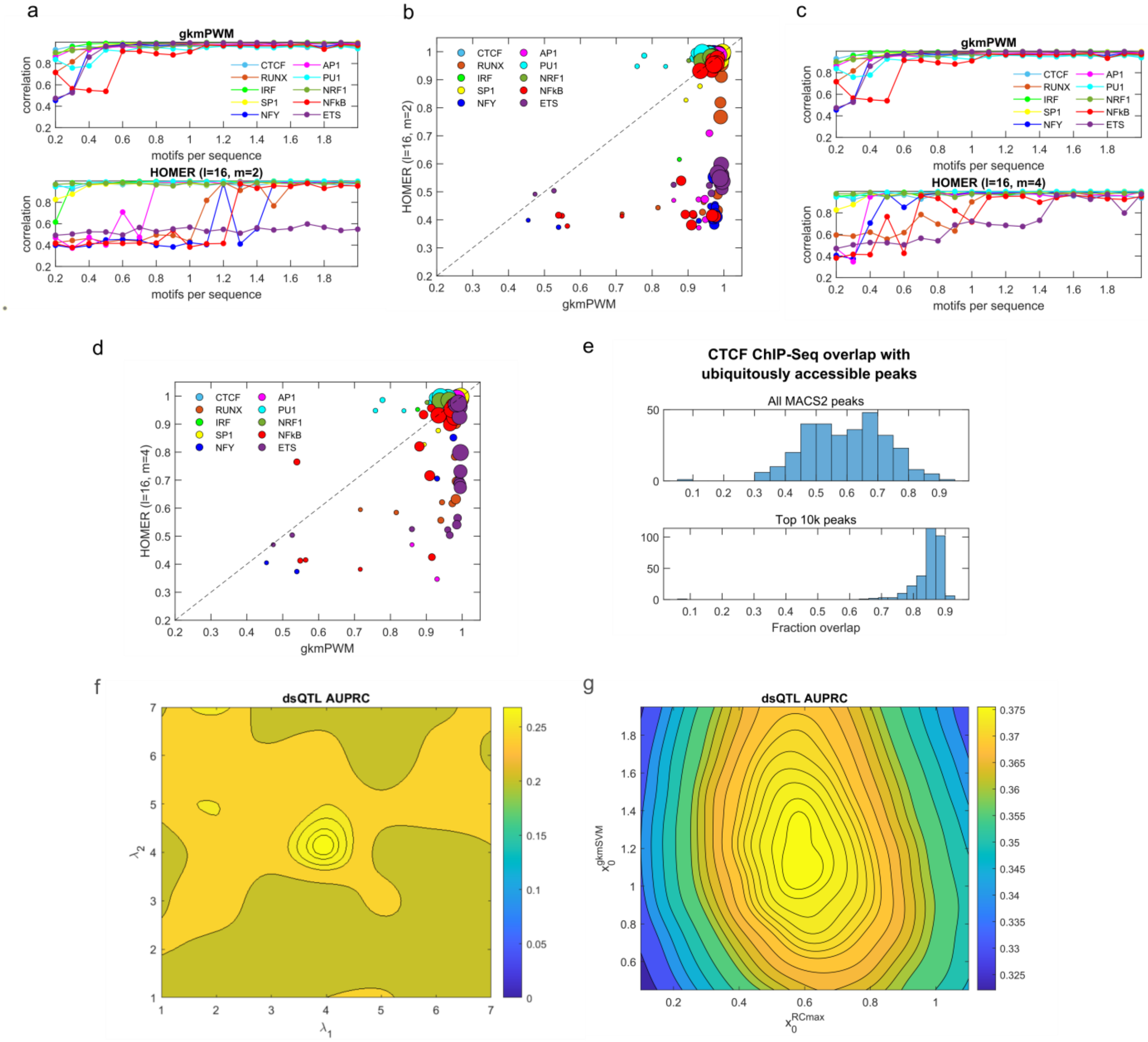


**Supplemental Figure S9: Sensitivity of gkmPWM to detect TFBS and DNN parameter optimization.** **a-d)** Performance of HOMER and gkmPWM when increasing the PWM length ($l$) from 12 (default) (**Fig. 2ce**) to 16 for HOMER (**a-b**). Circle sizes in **(b,d)** refer to seeded motif frequency as in Fig 2. HOMER loses sensitivity for short motifs when the PWM length is increased. Increasing the maximum number of mismatches ($m$) from 2 (default) to 4 slightly increases the sensitivity for short motifs **(c-d)**, but it does not obtain the sensitivity obtained for $l = 10$. **e)** A histogram of CTCF ChIP-Seq datasets by their overlap with ubiquitous DHS regions (contains a peak in > 30% of DHS datasets). Most CTCF ChIP-Seq datasets have a majority of their peaks in these ubiquitously accessible regions (top). The vast majority of the strongest peaks (top 10k) are in ubiquitously accessible regions (bottom). **f)** RCmax test set CV AUROC is quite insensitive to parameters, so parameters were optimized for dsQTL prediction AUPRC. Grid optimization of $\lambda_1$ and $\lambda_2$ is shown. **g)** Hybrid gkm-DNN parameters were also optimized for dsQTL AUPRC, optimization of $x_0^{RCmax}$ and $x_0^{gkmSVM}$ are shown.
