## Supplemental Note for "Systematic identification of cell-specific transcription factor activity and binding site mapping in 1644 human ENCODE chromatin accessibility datasets"

#### Contents

**1 Introduction** **1**

**2 Modelling the gapped kmer count distribution of a *cis*-regulatory element** **4**

**3 Mapping PWMs to gapped kmers** **5**

**4 Regression to learn the frequency of TFBSs** **8**

**5 Convex optimization with Lagrange multipliers to learn *de novo* PWMs** **10**

**6 Integrating sequence based models with gkmPWM** **14**

**7 Fast algorithms to calculate gapped kmer distributions** **16**

#### 1 Introduction

In multicellular organisms, including vertebrates and mammals, transcription factors (TFs) bind to short DNA sequences within *cis*-regulatory elements (CREs) to control gene expression. Although transcription factors can bind to any DNA sequence, especially in high concentrations, they have binding preferences to certain sequences. TFs bind to short sequences called kmers, which are strings of length $k$ that contain elements from the set of nucleotides $\{A, C, G, T\}$. For example, TFs such as BATF or Jun will bind to the 7mer $TGACTCA$. Typical lengths of the kmers that TFs bind tend to fall in the 6-12 bp range. When comparing the number of possible kmers to the size of the genome ($4^k < 3 \times 10^9$ for $6 \leq k \leq 12$), we see that for a given kmer, there are many occurrences through the genome. In addition, TFs bind to much more than a single kmer, which increases the number of potential binding sites into the millions. However, we know from ChIP-seq experiments that the number of binding sites for a TF falls in the order of $10^4$ to $10^5$. To increase the specificity of TF binding, transcription factors cooperatively bind to CREs. Thus, a predictive feature of a specific TF's binding is whether other active TFs bind near it. Therefore, identifying the combination of TFs that cooperatively bind is critical to predicting which regions of the genome have regulatory potential.

In a CRE, we expect there to be multiple transcription factor binding sites (TFBSs). As a result, if we count the kmers of many CREs, we would expect to see an enrichment of certain kmers with respect to the rest of the genome. For example, if Jun is an active TF, then we would see an enrichment of $TGACTCA$ in CREs. As a result, kmer frequency is a strong predictor of CREs. However, the difficulty with kmers is that the number of features, which is the number of unique kmers, increases exponentially with increasing $k$. In addition, the lengths of kmers to which TFs bind is non-uniform. Since shorter kmers are contained in longer kmers. For example, if we were to use 5mers, we would see an enrichment of $TGACT$, $GACTC$, and $ACTCA$. However, if we were to use 10mers, we would need a large number of sequences to see enrichment of the 10mers that contain $TGACTCA$. However, we are restricted by the number of actual CREs in the genome, which typically falls in the order of $10^5$ for most cell-types. The solution to this problem is to generalize the notion of kmers to “gapped kmers”. A gapped kmer is a string that is comprised of elements from the alphabet $\{A, C, G, T, –\}$. – are “gaps” in the string. We can define a $(l, k)$ gapped kmer to have $l$ total elements from the alphabet (i.e. the length of the string), and $l - k$ gaps. For example, $ACTC–C–G$ is a $(8, 6)$ gapped kmer. A“normal” kmer would be a $(k, k)$ gapped kmer. This allows us to use a large feature space, since the total number of gapped kmers is $4^k\binom{l}{k}$ while maintaining the statistical support of each feature as a $4^k$ sized feature space (note that each sequence contains $\binom{l}{k}$ times more counts than using length $l$ kmers). Likewise to normal kmers, certain gapped kmers should be enriched in CREs relative to the background. Indeed, using gapped kmers as predictive features of CREs yields superior performance to normal kmers (Ghandi et al., *Plos Comp Bio*, 2014). However, this creates another problem. There are hundreds of thousands, if not millions of gapped kmers to search for TFBSs. Also, many gapped kmers represent the same TFBS, making it incredibly difficult to interpret gapped kmers counts by eye. This document contains the mathematical derivation of our algorithm, **gkmPWM**, which learns the transcription factor binding motifs in a set of CREs using a vector of gapped kmer counts.

We will present a mathematical overview of the problem. Suppose that we had a large number of regulatory sequences. We are interested in observing the frequency of gapped kmer counts of this set of sequences relative to what we would observe in the background. For a given sequence, we can count all possible gapped kmers and store the counts in a large vector. Define $S$ as a set of sequences with regulatory activity (CREs) and bounded length, and let $\mathbf{G}(S)$ be the function that maps $S$ to its gapped kmer count vector, which contains the sum of gapped kmer counts of all sequences in $S$. When normalizing over the length of the average sequence in $S$, we obtain $E\left[\mathbf{G}(S)\right]$, the expected gapped kmers counts of $S$. We are interested in the gapped kmer that are significantly higher in frequency in $E\left[\mathbf{G}(S)\right]$ compared what we expect the in entire genome. These gapped kmers are indicative of transcription factor binding sites (TFBS). We could infer what TFs bind to them by quantitatively associating each gapped kmer to a TFBS. However, as the length $l$ of the gapped kmer becomes larger, the number of gapped kmers scales as $4^k\binom{l}{k}$. Thus, our goal is to computationally reduce the complexity of a gapped kmer distribution with larger pairings of $(l, k)$ into more compact representations of TFBSs. We call this algorithm **gkmPWM**, which learns the frequency of multiple TFBSs (in the form of position weight matrices) from the gapped kmer counts of a set of sequences. It can either utilize a collection of pretrained PWMs, or learn the PWMs *de novo*.

Here we give a brief description of the contents of each section.

Section 2: A derivation of $E\left[\mathbf{G}(S)\right]$ as a probabilistic model of a linear combination of the gapped kmer counts of individual TFBS models ($\theta$), .

Section 3: How to map each $\theta$ to a gapped kmer count vector. Our prime example will be a position weight matrix, but this model generalizes to a wide range of TFBS models as long as you can obtain a distribution of kmers from the model.

Section 4: We introduce gkmPWMlasso, which uses LASSO regression to learn the frequency of each TFBS in $E\left[\mathbf{G}(S)\right]$.

Section 5: An algorithm to learn the TFBSs that are in a set of regulatory elements *de novo*.

Section 6: A method to extract TFBS features from sequence-based models.

Section 7: Dynamic programming methods to count gapped kmers and map PWMs to their gapped kmer distributions efficiently.

Section 8: Mapping PWMs to sequence at nucleotide resolution by integrating gkm-SVM.

We include a table of commonly used variables here:

Table 1: List of commonly used variables

| **Variable** | **Description** |
| --- | --- |
| $g$ | A gapped kmer of length $l$ and $k$ ungapped positions. For example $ACA$—$T$ is a gapped kmer with $l = 6$ and $k = 4$. |
| $S$ | A set of sequences with regulatory activity. Sequences strings comprised of $A, C, G, T$. |
| $B$ | A set of sequences from background DNA. Sequences strings comprised of $A, C, G, T$. |
| $\mathbf{G}(S)$ | The total gapped kmer count vector of a set of sequences $S$. (Defined similarly for $B$ as $\mathbf{G}(B)$). This is a vector of length $4^k \binom{l}{k}$ |
| $E[\mathbf{G}(S)]$ | The expected (mean) gapped kmer counts of $S$. This is a vector of length $4^k \binom{l}{k}$. (Defined similarly for $B$). |
| $s_i$ | A unique element of $S$. |
| $b_i$ | A unique element of $B$. |
| $P(\mathbf{g} \vert S)$ or $P(\mathbf{g})$ | The distribution of gapped kmers in regulatory elements. This is a vector of length $4^k \binom{l}{k}$ that sums to one. Since every distribution is conditional on $S$, we remove for convenience and write $P(\mathbf{g} \vert S)$ as $P(\mathbf{g})$ |
| $P(\mathbf{g} \vert BG)$ | The distribution of gapped kmers in background DNA. This is a vector of length $4^k \binom{l}{k}$ that sums to one. |
| $E\,[\mathbf{g} \vert BG]$ | The expected gapped kmer counts of background DNA. This differs from $E[\mathbf{G}(B)]$, in that $E[\mathbf{G}(B)]$ is an estimate of $E\,[\mathbf{g} \vert BG]$. |
| $\theta$ | A model of the transcription factor binding preferences that generates a distribution of sequences. For this document, these refer to position weight matrices (PWMs). |
| $P(\mathbf{g} \vert \theta)$ | The distribution of gapped kmers in a TFBS model $\theta$. This is a vector of length $4^k \binom{l}{k}$ that sums to one. |
| $E\,[\mathbf{g} \vert \theta]$ | The expected gapped kmer counts from a TFBS model $\theta$ The normalization differs from $E\,[\mathbf{g} \vert S]$ and $E\,[\mathbf{g} \vert BG]$ since take the expectation over the length of the binding site model. |

### 2 Modelling the gapped kmer count distribution of a *cis*-regulatory element

In this section, we will show that the gapped kmer composition of a sequence set $S$ contains information about the frequency of TFBSs. If we sum the gapped kmer counts of all sequences in $S$ and normalize by the number of sequences $|S|$, we obtain the expected gapped kmer counts $E\left[\mathbf{G}(S)\right]$. We define $\{s_i\}$ to be the set of unique sequences in $S$, $\mathbf{G}(s_i)$ to be the gapped kmer count vector of $s_i$,and $P(s_i)$ to be the fraction of sequences equal to $s_i$ in $S$. (It may be odd to define a set of unique sequences, but it becomes clear why this is necessary in Section 6). We can write $E\left[\mathbf{G}(S)\right]$ as a linear combination of the $\mathbf{G}(S_i)$.

$$E\left[\mathbf{G}(S)\right] = \sum_{i=1}^{m} P(s_i)\mathbf{G}(s_i)$$

where $m = |s_i|$. $E\left[\mathbf{G}(S)\right]$ can be used as an estimate of the gapped kmer distribution of regulatory elements $P(\mathbf{g}|S)$ by scaling it by the mean the number of gapped kmers of each $s_i$, $\tilde{n} = \sum_{i}^{m} P(s_i)n_i$.

$$P(\mathbf{g}|S) = \frac{1}{\tilde{n}} E\left[\mathbf{G}(S)\right]$$

To learn individual features from $E\left[\mathbf{G}(S)\right]$, we will model the gapped kmer counts of $P(\mathbf{g}|S)$. We assume that regulatory elements are comprised of DNA from transcription factor binding sites or background DNA. If we randomly select an arbitrary gapped kmer from a regulatory element, it can only be picked from either from one of the individual binding site models $\theta_j$ or the background $BG$. The probability of picking an arbitrary gapped kmer from a TFBS $\theta_j$ is denoted as $P(\theta_j|S)$, and the probability of picking an arbitrary gapped kmer from the background is denoted as $P(BG|S)$. It follows that

$$P(BG|S) + \sum_{j=1} P(\theta_j|S) = 1 \tag{1}$$

For convenience, we will remove $|S$ from each probability distribution and expectation since everything is conditional on $S$. For example, $P(\mathbf{g}) = P(\mathbf{g}|S)$..

$$P(BG) + \sum_{j=1} P(\theta_j) = 1 \tag{2}$$

We can also express $P(\mathbf{g})$ as

$$P(\mathbf{g}) = P(\mathbf{g}, BG) + \sum_{j} P(\mathbf{g}, \theta_j)$$

$$P(\mathbf{g}) = P(BG)P(\mathbf{g}|BG) + \sum_{j} P(\theta_j)P(\mathbf{g}|\theta_j) \tag{3}$$

Substituting (1) into (2) yields

$$\begin{aligned}
P(\mathbf{g}) &= P(BG)P(\mathbf{g}|BG) + \sum_{j} P(\theta_j)P(\mathbf{g}|\theta_j) \\
&= \left(1 - \sum_{j} P(\theta_j)\right) P(\mathbf{g}|BG) + \sum_{j} P(\theta_j)P(\mathbf{g}|\theta_j) \\
&= P(\mathbf{g}|BG) + \sum_{j} P(\theta_j)\left(P(\mathbf{g}|\theta_j) - P(\mathbf{g}|BG)\right)
\end{aligned}$$

$$P(\mathbf{g}) - P(\mathbf{g}|BG) = \sum_{j} P(\theta_j)\left(P(\mathbf{g}|\theta_j) - P(\mathbf{g}|BG)\right)$$

The difference of gapped kmers distributions between regulatory elements and the background is a linear combination of the differences of the gapped kmer distributions of the individual binding site models $\theta_j$ and the background. We can bring this to a more workable form. Multiplying both sides by $\tilde{n}$,

$$E[\mathbf{G}(S)] - \tilde{n}P(\mathbf{g}|BG) = \tilde{n}\sum_{j=1} P(\theta_j)\left(P(\mathbf{g}|\theta_j) - P(\mathbf{g}|BG)\right)$$

We can use the same arguments for $E[\mathbf{G}(S)]$ to get an estimate of the gapped kmer distribution of background DNA. We call $B$ the set of sequences sampled from the background and $b_i$ to be an element of $B$. We then have $E[\mathbf{G}(B)] = \sum_i P(b_i)\mathbf{G}(b_i) = \tilde{n}P(\mathbf{g}|BG)$.

$$E[\mathbf{G}(S)] - E[\mathbf{G}(B)] = \tilde{n}\sum_{j=1} P(\theta_j)\left(P(\mathbf{g}|\theta_j) - P(\mathbf{g}|BG)\right) \tag{4}$$

We will use the left hand to estimate the gapped kmer counts directly from data. The right hand will be used to computationally reduce the complexity of the left hand to individual TFBS models. Note that the form of (3) is a regression problem.

$$y - \tilde{y} = \sum_i w_i(x_i - \tilde{x_i})$$

Each $P(\mathbf{g}|\theta_j)$ is a feature (independent variables), $E[g|\mathbf{G}(S)]$ is the dependent variable, and $E[\mathbf{G}(B)]$ and $P(\mathbf{g}|BG)$ behave like “means”. The $P(\theta_j)$ are the regression weights. Thus, if we model $P(\mathbf{g}|\theta_j)$, we can use linear regression techniques to learn the $P(\theta_j)$ to give us the frequency of each TFBS in the set of regulatory elements. However, we must still choose a sequence generating TFBS model to obtain $P(\mathbf{g}|\theta_j)$. Luckily, the simplest model, the position weight matrix (PWM), has very convenient properties that allow for easy and fast calculation despite the number of gapped kmers with which we must work.

### 3 Mapping PWMs to gapped kmers

In this section, we will describe how to obtain gapped kmer distributions from position weight matrices. The position weight matrix is a TFBS model that contains the frequencies of each nucleotide at every position. The rows are indexed by the nucleotides $A, C, G, T$ and the columns are indexed by the position. The entries in each column sum to one. A key property of the PWM is that it assumes that the columns are conditionally independent, i.e. a 0th order Markov model. Thus, calculating the probability of a kmer being generated by the PWM is merely multiplying the correct entry in each position. For example, consider the following PWM.

$$\theta = \begin{matrix} A \\ C \\ G \\ T \end{matrix} \begin{bmatrix} 0.2 & 0.1 & 0.1 & 1 & 0.1 \\ 0.2 & 0.7 & 0.8 & 0 & 0 \\ 0.3 & 0.1 & 0 & 0 & 0 \\ 0.3 & 0.1 & 0.1 & 0 & 0.9 \end{bmatrix}$$

The probability of generating the kmer $ACCAA$ is

$$P(ACCAA|\theta) = (0.2)(0.7)(0.8)(1)(0.1) = 0.0112$$

To calculate the probability of generating a gapped kmer, we sum over all the probabilities of generating the full kmers that contain that gapped kmer and normalize by the number of gapped kmers contained in a full kmer $\binom{l}{k}$. Because of the distributive property, summing over the probabilities can be done by ignoring the gapped positions because we can factor out the ungapped positions, and what remains sums to one. For example,

$$
\begin{aligned}
P(AC\text{–}AA|\theta) &= \frac{P(ACAAA|\theta) + P(ACCAA|\theta) + P(ACGAA|\theta) + P(ACTAA|\theta)}{\binom{5}{4}} \\
&= \frac{(0.2)(0.7)(0.1)(1)(0.1) + (0.2)(0.7)(0.8)(1)(0.1) + (0.2)(0.7)(0)(1)(0.1) + (0.2)(0.7)(0.1)(1)(0.1)}{5} \\
&= \frac{(0.2)(0.7)(0.1 + 0.8 + 0 + 0.1)(1)(0.1)}{5} \\
&= \frac{(0.2)(0.7)(1)(1)(0.1)}{5} = 0.0028
\end{aligned}
$$

This holds even if there are multiple gapped positions.

Our calculations so far assume that the length of the gapped kmer, $l$, is equal to the number of columns $L$ for a given PWM. This is often not the case. We do need to consider cases where $l > L$ because we extend the PWM on the right and left by $l - 1$ to match genomic background. This maximizes the amount of information we can obtain by the PWM. Contributions to the gapped kmer counts by the flanking $l - 1$ parts are eliminated by $P(\mathbf{g}|BG)$ in (3). Thus we will always run into the case where $l < L$. Full length kmers contain smaller full length kmers (e.g. $ACCAA$ contains $ACCA$ and $CCAA$). Therefore, to calculate $P(\mathbf{g}|\theta)$ for $l < L$, we need to break up $\theta$ into $L - l + 1$ subPWMs $\phi_j$ of length $l$. Each $\phi_j$ is a moving window of $\theta$ in steps of one. We then calculate $P(\mathbf{g}|\phi_j)$ over all $j$, sum, and normalize.

$$
P(\mathbf{g}|\theta) = \frac{1}{L - l + 1} \sum_{j=1}^{L-l+1} P(\mathbf{g}|\phi_j)
$$

For example, to calculate $P(AC\text{–}A|\theta)$

$$
\phi_1 = \begin{matrix} A \\ C \\ G \\ T \end{matrix}
\begin{bmatrix}
0.2 & 0.1 & 0.1 & 1 \\
0.2 & 0.7 & 0.8 & 0 \\
0.3 & 0.1 & 0 & 0 \\
0.3 & 0.1 & 0.1 & 0
\end{bmatrix}
\qquad
\phi_2 = \begin{matrix} A \\ C \\ G \\ T \end{matrix}
\begin{bmatrix}
0.1 & 0.1 & 1 & 0.1 \\
0.7 & 0.8 & 0 & 0 \\
0.1 & 0 & 0 & 0 \\
0.1 & 0.1 & 0 & 0.9
\end{bmatrix}
$$

$$
P(AC\text{–}A|\theta) = \frac{1}{5 - 4 + 1} \sum_{j=1}^{5-4+1} P(AC\text{–}A|\phi_j)
$$

$$
P(AC\text{–}A|\phi_1) = \frac{(0.2)(0.7)(1)}{\binom{4}{3}} = 0.035
$$

$$
P(AC\text{–}A|\phi_2) = \frac{(0.1)(0.8)(0.1)}{\binom{4}{3}} = 0.002
$$

$$
P(AC\text{–}A|\theta) = \frac{0.035 + 0.002}{2} = 0.0185
$$

We will go over how to calculate $P(\mathbf{g}|BG)$ computationally. We estimate the dinucleotide frequency in genomic background by hard counting. We use the dinucleotide distribution because the frequency of the $CG$ dinucleotide is much lower than expected. This yields a matrix of dinucelotide frequencies where the rows index the first position and the columns index the second. When calculating $P(\mathbf{g}|BG)$, we are interested in the probability of generating the second nucleotide given the first, so we normalize the rows to sum to one.

$$
M = \begin{matrix} \\ A \\ C \\ G \\ T \end{matrix}
\begin{matrix}
\begin{matrix} A & \quad C & \quad G & \quad T \end{matrix} \\
\begin{bmatrix}
0.30 & 0.20 & 0.28 & 0.22 \\
0.35 & 0.27 & 0.05 & 0.33 \\
0.27 & 0.22 & 0.27 & 0.24 \\
0.18 & 0.23 & 0.29 & 0.30
\end{bmatrix}
\end{matrix}
$$

We model this as a first order Markov process where the probability of the next nucleotide only depends on the previous nucleotide. We denote the specific positions of each nucleotide as $N_i$ where $N_1$ is the first position, $N_2$ is the second, etc. Thus, $P(ACAA|BG)$ is

$$P(ACAA|BG) = P(N_1 = A|BG)P(N_2 = C|N_1 = A, BG)P(N_3 = A|N_2 = C, BG)P(N_4 = A|N_3 = A, BG)$$

The first term $P(N_1 = A|BG)$ can be obtained by the GC content of background DNA. For enhancers, it is around 0.46, which yields an $A$ content of 0.27.

$$\begin{aligned}
P(ACAA|BG) &= P(N_1 = A|BG)P(N_2 = C|N_1 = A, BG)P(N_3 = A|N_2 = C, BG)P(N_4 = A|N_3 = A, BG) \\
&= (0.27)(0.20)(0.35)(0.3) = 0.00567
\end{aligned}$$

To incorporate gaps, we must use the matrix $M^j + 1$ for the number of gaps, $j$, between two ungapped positions. This sums over all possible paths from $N_i$ to $N_{i+j+1}$ Like for $P(\mathbf{g}|\theta)$, we also must normalize by $\binom{l}{k}$. For example,

$$M^2 = \begin{array}{c} \\ A \\ C \\ G \\ T \end{array}
\begin{array}{c}
\begin{array}{cccc} A & C & G & T \end{array} \\
\begin{bmatrix}
0.27 & 0.23 & 0.24 & 0.26 \\
0.27 & 0.23 & 0.22 & 0.28 \\
0.27 & 0.23 & 0.23 & 0.27 \\
0.26 & 0.23 & 0.23 & 0.28
\end{bmatrix}
\end{array}$$

$$\begin{aligned}
P(AC\text{–}A|BG) &= \frac{P(N_1 = A|BG)P(N_2 = C|N_1 = A, BG)P(N_4 = A|N_2 = C, BG)}{\binom{4}{3}} \\
&= \frac{(0.27)(0.20)(0.27)}{4} = 0.003645
\end{aligned}$$

With $P(\mathbf{g}|\theta_j)$ and $P(\mathbf{g}|BG)$, we now can calculate every term on the right hand of (3) except for $P(\theta_j)$. We will do some algebraic manipulation to obtain a more convenient form. When summing over the entire sequence, the expectation of the background is

$$E\left[\mathbf{g}|BG\right] = \binom{l}{k}(\tilde{L} - l + 1)P(\mathbf{g}|BG)$$

where $\tilde{L}$ is the average length of the sequences in $S$. The expectation of a PWM is summed over the number of length $l$ kmers, and NOT over the sequence.

$$E\left[\mathbf{g}|\theta_j\right] = \binom{l}{k}(L_{\theta_j} - l + 1)P(\mathbf{g}|\theta_j)$$

where $L_{\theta_j}$ is the length of PWM $\theta_j$.

We can compute $\tilde{n}$ as $\tilde{n} = \binom{l}{k}(\tilde{L} - l + 1)$. Thus, (3) becomes

$$\begin{aligned}
E[\mathbf{G}(S)] - E[\mathbf{G}(B)] &= \tilde{n}\sum_{j=1} P(\theta_j)\left(P(\mathbf{g}|\theta_j) - P(\mathbf{g}|BG)\right) \\
&= \binom{l}{k}(\tilde{L} - l + 1)\sum_{j=1} P(\theta_j)\left(\frac{E\left[\mathbf{g}|\theta_j\right]}{\binom{l}{k}(L_{\theta_j} - l + 1)} - \frac{E\left[\mathbf{g}|BG\right]}{\binom{l}{k}(\tilde{L} - l + 1)}\right) \\
&= \sum_{j=1} \frac{\tilde{L} - l + 1}{L_{\theta_j} - l + 1}P(\theta_j)\left(E\left[\mathbf{g}|\theta_j\right] - \frac{L_{\theta_j} - l + 1}{\tilde{L} - l + 1}E\left[\mathbf{g}|BG\right]\right)
\end{aligned}$$

We define two more terms for convenience.

$$F(\mathbf{g}|\theta_j, BG) = E\left[\mathbf{g}|\theta_j\right] - \frac{L_{\theta_j} - l + 1}{\tilde{L} - l + 1}E\left[\mathbf{g}|BG\right] \qquad f(\theta_j) = \frac{\tilde{L} - l + 1}{L_{\theta_j} - l + 1}P(\theta_j)$$

$$E[\mathbf{G}(S)] - E[\mathbf{G}(B)] = \sum_{j=1} f(\theta_j) F(\mathbf{g}|\theta_j, BG) \tag{5}$$

$F(\mathbf{g}|\theta_j, BG)$ is the difference of gapped kmers counts that you would expect in a particular TFBS compared to the background. $f(\theta_j)$ is the average number of times a TFBS appears per sequence. (Recall that $P(\theta_j)$ is the probability of picking any gapped kmer from TFBS $j$). Calculating $F(\mathbf{g}|\theta_j, BG)$ is easier since we avoid much unnecessary normalization when calculating $P(\mathbf{g}|\theta_j)$ and $P(\mathbf{g}|BG)$. To calculate the gapped kmer distribution of a PWM, you must find $P(\mathbf{g}|\theta)$ for all possible gapped kmers. This seems like a computationally difficult task, but with dynamic programming, vectorization, and proper indexing, the gapped kmer distribution for a PWM can be calculated in approximately a tenth of a second.

### 4 Regression to learn the frequency of TFBSs

As stated earlier, equation (5) is in the form of a regression problem. The left hand is determined by directly counting the gapped kmers from two set of sequences $S$ and $B$. $F(\mathbf{g}|\theta_j, BG)$ serves as our features, and $f(\theta_j)$ are the regression weights, which must be learned. If we want to learn the frequencies of $J$ total PWMs, we have the basic form of a regression model. To proceed, we convert equation (5) into its matrix form:

$$\mathbf{y} = \mathbf{X}\mathbf{w} \tag{6}$$

$\mathbf{y}$ is a $4^k \binom{l}{k}$ by 1 vector of observed gapped kmer counts, $(E[\mathbf{G}(S)] - E[\mathbf{G}(B)])$. $\mathbf{X}$ is a $4^k \binom{l}{k}$ by $J$ matrix whose columns are the expected gapped kmer counts, $(F(\mathbf{g}|\theta_j, BG))$; the rows are indexed by individual gapped kmers, and the columns are indexed by $\theta_j$. $\mathbf{w}$ is a $J$ by 1 vector of the $f(\theta_j)$. We have two types of problems that we can solve.

1. $\mathbf{y}$ and $\mathbf{X}$ are known quantities, and only $\mathbf{w}$ must be learned.
2. Only $\mathbf{y}$ is known, and we must learn both $\mathbf{X}$ and $\mathbf{w}$.

We will discuss case 2 in the next section, where we show how to create *de novo* PWMs with convex optimization techniques. In this section, we will go over case 1, the easier of the two.

Let's suppose that we have a collection of PWMs that are already trained, and therefore know $\mathbf{X}$. Under most circumstances, we will be using values of $(l, k)$ where $J << 4^k \binom{l}{k}$, Typically, we will have hundreds of thousands of gapped kmers, compared to 2000 different TFs and only a few hundred significantly different binding motifs. Combinations of $l$ and $k$ that work the best will put $4^k \binom{l}{k} > 10^5$, since it requires many unique gapped kmers to parse multiple binding sites. Therefore, if we were to use the simplest regression technique, ordinary least squares, the regression will be prone to overfitting, especially when $J$ is large. Thus, when working with larger numbers of $J$, we must use regularization. We choose to use LASSO regression because it forces many of the weights to zero. We observe kmers mapping to a limited set of TFBS (typically around 5-20) enriched in the tail of the gkm-SVM weight vector when trained on cell/tissue specific distal enhancers. There are a few ways to pick the best regularization parameter $\lambda$. We start with a large $\lambda$ and decrease its value until the MSE begins to plateau (find the “knee” in the error). You can also find a $\lambda$ that identifies a set number of PWMs with non-zero weight, say 30 or so, and remove each feature and observing the increase in error. PWMs, when removed, that result in a large increase in error are considered to be important to fitting $\mathbf{y}$. Our last method requires utilizing sequence-based models which will be explained in the sixth section.

There is one more detail that must be discussed. There are many different PWM databases available, all of which contain slightly different motifs for the same TFs. Furthermore, many TFs contain the same binding domain (e.g. GATA1 and GATA2). Whether the similar motifs are derived from different experiments on the same factor, or different factors within a family, these similar motif features are strongly correlated, nearly linearly dependent, and cause singular matrices and numerical instability in the LASSO algorithm. Thus, we must cluster the PWMs to prevent linear dependence and either combine PWMs in the same cluster into the same feature, or select one to represent the entire cluster. We opt to do the latter, but from our experience either works well.

We call this method gkmPWMlasso. It usually takes only a few minutes to run. However, it depends on the completeness and the quality of the collection of pretrained PWMs. Thus, it would be beneficial to learn the PWMs alongside the respective motif frequencies.

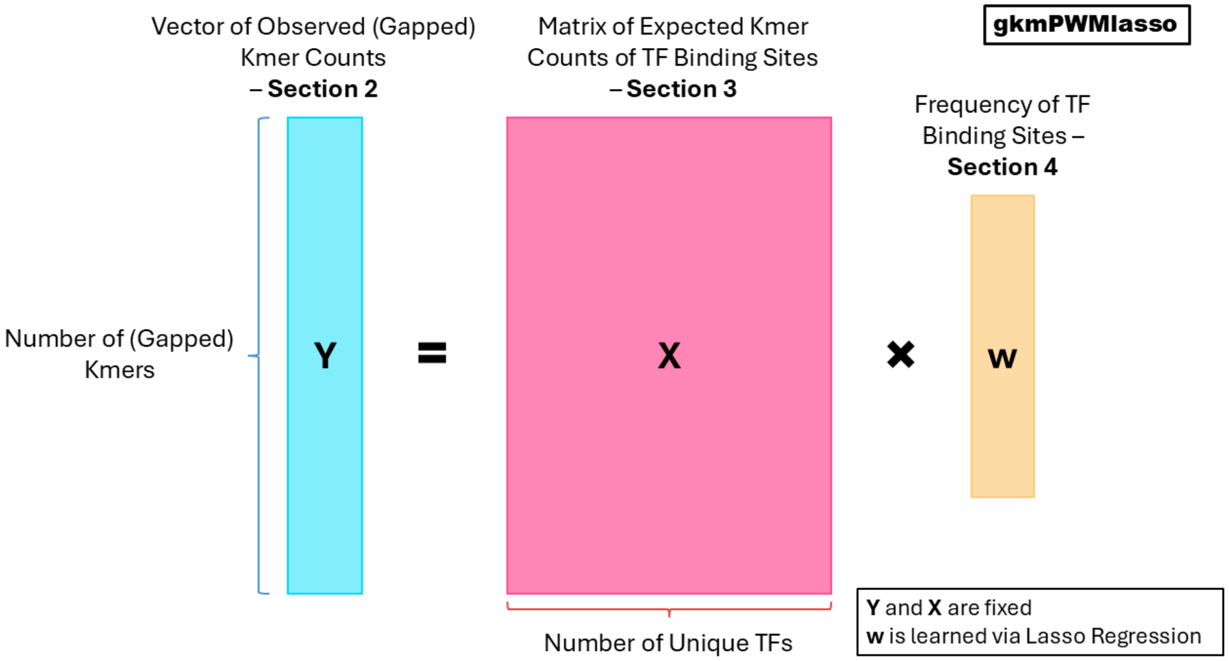

Figure 1: Schematic of gkmPWMlasso regression task. $Y$ is the observed gapped-kmer weight vector from the trained gkm-SVM model. The right hand side, $X \cdot w$, generates the gapped-kmer counts from the PWM model. The regression task finds the PWM weights, or frequencies, $w$, and the columns of the matrix $X$ generate the gapped-kmer weights produced by each PWM.

### 5 Convex optimization with Lagrange multipliers to learn *de novo* PWMs

In this section, we will show how to create PWMs *de novo* with convex optimization techniques. To preview, we will train the PWMs themselves by iteratively optimizing each column of the PWMs and occasionally updating the PWM frequencies. We will show that solution space of the optimal column is convex and derive the exact solution using Lagrange Multipliers.

We begin by observing a mathematical property of PWMs. This is easiest to see by using an example. We take the PWM in the third section and replace the third column with unknowns.

$$
\theta = \begin{matrix} A \\ C \\ G \\ T \end{matrix} \begin{bmatrix} 0.2 & 0.1 & p_A & 1 & 0.1 \\ 0.2 & 0.7 & p_C & 0 & 0 \\ 0.3 & 0.1 & p_G & 0 & 0 \\ 0.3 & 0.1 & p_T & 0 & 0.9 \end{bmatrix}
$$

We are interested in the contributions of the $p_N$ to the gapped kmer distribution of $\theta$. We will use $(l, k) = (3, 2)$ to reduce the total number of gapped kmers to a more manageable number to fit in a document. There are 3 subPWMs of length 3.

$$
\phi_1 = \begin{matrix} A \\ C \\ G \\ T \end{matrix} \begin{bmatrix} 0.2 & 0.1 & p_A \\ 0.2 & 0.7 & p_C \\ 0.3 & 0.1 & p_G \\ 0.3 & 0.1 & p_T \end{bmatrix} \qquad
\phi_2 = \begin{matrix} A \\ C \\ G \\ T \end{matrix} \begin{bmatrix} 0.1 & p_A & 1 \\ 0.7 & p_C & 0 \\ 0.1 & p_G & 0 \\ 0.1 & p_T & 0 \end{bmatrix} \qquad
\phi_3 = \begin{matrix} A \\ C \\ G \\ T \end{matrix} \begin{bmatrix} p_A & 1 & 0.1 \\ p_C & 0 & 0 \\ p_G & 0 & 0 \\ p_T & 0 & 0.9 \end{bmatrix}
$$

For convenience, we will look at $P(\mathbf{g}|\theta)$ only for gapped kmers of the form $\text{–}NN$ since there are 48 total $(3, 2)$ gapped kmers, which is still a bit unmanageable.

$$
P(\mathbf{g}|\theta) = \frac{P(\mathbf{g}|\phi_1) + P(\mathbf{g}|\phi_2) + P(\mathbf{g}|\phi_3)}{\binom{3}{2}}
$$

$$
3P(\mathbf{g}|\theta) = \begin{matrix} \text{–}AA \\ \text{–}AC \\ \text{–}AG \\ \text{–}AT \\ \text{–}CA \\ \text{–}CC \\ \text{–}CG \\ \text{–}CT \\ 6202\text{–}GA \\ \text{–}GC \\ \text{–}GG \\ \text{–}GT \\ \text{–}TA \\ \text{–}TC \\ \text{–}TG \\ \text{–}TT \end{matrix} \begin{bmatrix} 0.1p_A \\ 0.1p_C \\ 0.1p_G \\ 0.1p_T \\ 0.7p_A \\ 0.7p_C \\ 0.7p_G \\ 0.7p_T \\ 0.1p_A \\ 0.1p_C \\ 0.1p_G \\ 0.1p_T \\ 0.1p_A \\ 0.1p_C \\ 0.1p_G \\ 0.1p_T \end{bmatrix}
\quad + \quad
\begin{matrix} \text{–}AA \\ \text{–}AC \\ \text{–}AG \\ \text{–}AT \\ \text{–}CA \\ \text{–}CC \\ \text{–}CG \\ \text{–}CT \\ \text{–}GA \\ \text{–}GC \\ \text{–}GG \\ \text{–}GT \\ \text{–}TA \\ \text{–}TC \\ \text{–}TG \\ \text{–}TT \end{matrix} \begin{bmatrix} p_A \\ 0 \\ 0 \\ 0 \\ p_C \\ 0 \\ 0 \\ 0 \\ p_G \\ 0 \\ 0 \\ 0 \\ p_T \\ 0 \\ 0 \\ 0 \end{bmatrix}
\quad + \quad
\begin{matrix} \text{–}AA \\ \text{–}AC \\ \text{–}AG \\ \text{–}AT \\ \text{–}CA \\ \text{–}CC \\ \text{–}CG \\ \text{–}CT \\ \text{–}GA \\ \text{–}GC \\ \text{–}GG \\ \text{–}GT \\ \text{–}TA \\ \text{–}TC \\ \text{–}TG \\ \text{–}TT \end{matrix} \begin{bmatrix} 0.1 \\ 0 \\ 0 \\ 0.9 \\ 0 \\ 0 \\ 0 \\ 0 \\ 0 \\ 0 \\ 0 \\ 0 \\ 0 \\ 0 \\ 0 \\ 0 \end{bmatrix}
$$

We can separate this vector into the form $\mathbf{Ap}+\mathbf{b}$ where $\mathbf{p} = [p_A \; p_C \; p_G \; p_T]^T$. $\mathbf{A}$ is a $\binom{l}{k}4^k$ by 4 matrix that stores the contribution of each $p_N$ to $P(\mathbf{g}|\theta)$. $b$ is a $\binom{l}{k}4^k$ length vector of constants.

$$
3P(\mathbf{g}|\theta) =
\begin{matrix}
-AA \\ -AC \\ -AG \\ -AT \\ -CA \\ -CC \\ -CG \\ -CT \\ -GA \\ -GC \\ -GG \\ -GT \\ -TA \\ -TC \\ -TG \\ -TT
\end{matrix}
\begin{bmatrix}
1.1p_A \\ 0.1p_C \\ 0.1p_G \\ 0.1p_T \\ 0.7p_A + p_C \\ 0.7p_C \\ 0.7p_G \\ 0.7p_T \\ 0.1p_A + p_G \\ 0.1p_C \\ 0.1p_G \\ 0.1p_T \\ 0.1p_A + p_T \\ 0.1p_C \\ 0.1p_G \\ 0.1p_T
\end{bmatrix}
+
\begin{bmatrix}
0.1 \\ 0 \\ 0 \\ 0.9 \\ 0 \\ 0 \\ 0 \\ 0 \\ 0 \\ 0 \\ 0 \\ 0 \\ 0 \\ 0 \\ 0 \\ 0
\end{bmatrix}
=
\begin{bmatrix}
1.1 & 0 & 0 & 0 \\
0 & 0.1 & 0 & 0 \\
0 & 0 & 0.1 & 0 \\
0 & 0 & 0 & 0.1 \\
0.7 & 1 & 0 & 0 \\
0 & 0.7 & 0 & 0 \\
0 & 0 & 0.7 & 0 \\
0 & 0 & 0 & 0.7 \\
0.1 & 0 & 1 & 0 \\
0 & 0.1 & 0 & 0 \\
0 & 0 & 0.1 & 0 \\
0 & 0 & 0 & 0.1 \\
.0.1 & 0 & 0 & 1 \\
0 & 0.1 & 0 & 0 \\
0 & 0 & 0.1 & 0 \\
0 & 0 & 0 & 0.1
\end{bmatrix}
\begin{bmatrix}
p_A \\ p_C \\ p_G \\ p_T
\end{bmatrix}
+
\begin{bmatrix}
0.1 \\ 0 \\ 0 \\ 0.9 \\ 0 \\ 0 \\ 0 \\ 0 \\ 0 \\ 0 \\ 0 \\ 0 \\ 0 \\ 0 \\ 0 \\ 0
\end{bmatrix}
$$

$\mathbf{p}$ contributes linearly to $P(\mathbf{g}|\theta)$ (and therefore $E\,[\mathbf{g}|\theta]$). Since $E\,[\mathbf{g}|\theta_j] = \binom{l}{k}(L_{\theta_i} - l + 1)P(\mathbf{g}|\theta_j)$, we will just absorb $\binom{l}{k}(L_{\theta_i} - l + 1)$ into $\mathbf{A}$ and $\mathbf{b}$. This generalizes to all combinations of $(l, k)$. We can do a bit of algebra to show that (4) can also be written as an linear function of a column $\mathbf{p}$ for a given $\theta_i$.

$$E[\mathbf{G}(S)] - E[\mathbf{G}(B)] = \sum_{j} f(\theta_j)F(\mathbf{g}|\theta_j, BG)$$

$$E[\mathbf{G}(S)] - E[\mathbf{G}(B)] - \sum_{j \neq i} f(\theta_j)F(\mathbf{g}|\theta_j, BG) = f(\theta_i)F(\mathbf{g}|\theta_j, BG)$$

$$E[\mathbf{G}(S)] - E[\mathbf{G}(B)] - \sum_{j \neq i} f(\theta_j)F(\mathbf{g}|\theta_j, BG) = f(\theta_i)\left(E\,[\mathbf{g}|\theta_j] - \frac{L_{\theta_i} - l + 1}{\tilde{L} - l + 1}E\,[\mathbf{g}|BG]\right)$$

$$E[\mathbf{G}(S)] - E[\mathbf{G}(B)] - \sum_{j \neq i} f(\theta_j)F(\mathbf{g}|\theta_j, BG) + \frac{L_{\theta_i} - l + 1}{\tilde{L} - l + 1}f(\theta_i)E\,[\mathbf{g}|BG] = f(\theta_i)E\,[\mathbf{g}|\theta_j]$$

$$E[\mathbf{G}(S)] - E[\mathbf{G}(B)] - \sum_{j \neq i} f(\theta_j)F(\mathbf{g}|\theta_j, BG) + \frac{L_{\theta_i} - l + 1}{\tilde{L} - l + 1}f(\theta_i)E\,[\mathbf{g}|BG] = f(\theta_i)(\mathbf{Ap} + \mathbf{b})$$

$$\frac{1}{f(\theta_i)}\left(E[\mathbf{G}(S)] - E[\mathbf{G}(B)] - \sum_{j \neq i} f(\theta_j)F(\mathbf{g}|\theta_j, BG)\right) + \frac{L_{\theta_i} - l + 1}{\tilde{L} - l + 1}E\,[\mathbf{g}|BG] - \mathbf{b} = \mathbf{Ap}$$

If we hold everything constant except for $\mathbf{p}$, the left hand side becomes a $4^k\binom{l}{k}$ length vector of constant, which we will denote as $\mathbf{r}$.

$$\mathbf{r} = \mathbf{Ap}$$

Once again, we have a regression problem, where we must solve for a single column of a single PWM. However, since $\mathbf{p}$ is a probability distribution, we must impose two constraints. We now have the following optimization problem.

$$
\begin{array}{ll}
\text{minimize} & \frac{1}{2}||\mathbf{Ap} - \mathbf{r}||^2 \\
\text{subject to} & \mathbb{1}^T\mathbf{p} = 1 \\
 & \mathbf{p} \succeq 0
\end{array}
$$

The first constraint ensures $\mathbf{p}$ sums to one ($\mathbb{1}$ is the vector of all ones). The second ensures $\mathbf{p}$ is strictly non-negative. We do not need to impose $p_N \leq 1$ because these two constraints in combination guarantee that all $p_N$ will be no greater than 1.

This is a convex optimization problem. This allows us to worry about the inequality constraint only if our optimal solution does not lie within the boundaries. For now, we only need to impose the equality constraint. We proceed with Lagrange multipliers to find $\mathbf{p}^*$, the optimal $\mathbf{p}$ .

$$L = ||\mathbf{A}\mathbf{p} - \mathbf{r}||^2 - \lambda \mathbb{1}^T \mathbf{p} = 0$$

$$\frac{dL}{\mathbf{dp}} = \mathbf{A}^T(\mathbf{A}\mathbf{p} - \mathbf{r}) - \lambda \mathbb{1} = 0$$

$$\mathbf{A}^T\mathbf{A}\mathbf{p}^* = \mathbf{A}^T\mathbf{r} + \lambda \mathbb{1}$$

$$\mathbf{p}^* = (\mathbf{A}^T\mathbf{A})^{-1}\mathbf{A}^T\mathbf{r} + \lambda(\mathbf{A}^T\mathbf{A})^{-1}\mathbb{1}$$

$$\mathbb{1}^T\mathbf{p}^* = \mathbb{1}^T(\mathbf{A}^T\mathbf{A})^{-1}\mathbf{A}^T\mathbf{r} + \lambda \mathbb{1}^T(\mathbf{A}^T\mathbf{A})^{-1}\mathbb{1}$$

$$1 = \mathbb{1}^T(\mathbf{A}^T\mathbf{A})^{-1}\mathbf{A}^T\mathbf{r} + \lambda \mathbb{1}^T(\mathbf{A}^T\mathbf{A})^{-1}\mathbb{1}$$

$$\lambda = \frac{1 - \mathbb{1}^T(\mathbf{A}^T\mathbf{A})^{-1}\mathbf{A}^T\mathbf{r}}{\mathbb{1}^T(\mathbf{A}^T\mathbf{A})^{-1}\mathbb{1}}$$

$$\mathbf{p}^* = (\mathbf{A}^T\mathbf{A})^{-1}\mathbf{A}^T\mathbf{r} + \frac{(1 - \mathbb{1}^T(\mathbf{A}^T\mathbf{A})^{-1}\mathbf{A}^T\mathbf{r})(\mathbf{A}^T\mathbf{A})^{-1}\mathbb{1}}{\mathbb{1}^T(\mathbf{A}^T\mathbf{A})^{-1}\mathbb{1}} \tag{7}$$

If the solution to (6) lies outside of our inequality constraints, then we must check all combinations of $p_N = 0$. Normally, we would have an exponential increase in the number of combinations, but since there are only 4 nucleotides, we only need to check at most $2^4 - 1 = 15$ cases. Furthermore, we can just use (6) repeatedly for each combination since we are forcing certain $p_N$ to be zero.

The solution to (6) is guaranteed to decrease the mean squared error more than any other allowable combination of $p_N$ because our error function is still convex. Therefore, we can create PWMs *de novo* by iteratively optimizing through each column of every PWM. We call this algorithm gkmPWM. Below is the pseudocode of gkmPWM

**procedure** GKMPWM($S, B, J$)

- **for** $j = 1, \ldots, J$ **do**
  - Initialize PWM $\theta_j$
- $E[\mathbf{G}(S)] \leftarrow \displaystyle\sum_{i=1}^{m} P(s_i)\mathbf{G}(s_i)$
- $E[\mathbf{G}(B)] \leftarrow \displaystyle\sum_{i=1}^{m} P(b_i)G(b_i)$
- $\mathbf{y} \leftarrow E[\mathbf{G}(S)] - E[\mathbf{G}(B)]$
- $E\left[\mathbf{g}|BG\right] \leftarrow \dbinom{l}{k}\left(\tilde{L} - l + 1\right)P\left(g|BG\right)$
- $F\left(\overrightarrow{\theta}, BG\right), f\left(\overrightarrow{\theta}\right) \leftarrow \text{C\small{OMPUTE}\normalsize{W}\small{EIGHT}}(\overrightarrow{\theta}, E\left[\mathbf{g}|BG\right], \mathbf{y})$
- $\epsilon \leftarrow$ MEAN SQUARED ERROR($\mathbf{y}, (\sum_{j=1}^{J} f\left(\theta_j\right) F\left(\theta_j, BG\right))$
- **while** $\epsilon$ not converge **do**
  - **for** $j = 1, \ldots, J$ **do**
    - **for** $h = 1, \ldots, L_{\theta_j}$ **do**
      - $\theta_{jh} \leftarrow \theta_j$ with $h$th column being unknown

14: $\mathbf{A}, \mathbf{b} \leftarrow \text{MAP PWM TO GAPPED KMERS}(\theta_{jh})$

15: $\mathbf{p}^* \leftarrow \text{LAGRANGEALGO}(F(\overrightarrow{\theta}, BG), f(\overrightarrow{\theta}), E[\mathbf{g}|BG], \mathbf{y}, \mathbf{A}, \mathbf{b})$

16: $\theta_j \leftarrow \theta_j$'s $h$th column updated with $\mathbf{p}^*$

17: $F\left(\overrightarrow{\theta}, BG\right), f\left(\overrightarrow{\theta}\right) \leftarrow \text{COMPUTEWEIGHT}(\overrightarrow{\theta}, E[\mathbf{g}|BG], \mathbf{y})$

18: $\epsilon \leftarrow \text{MEAN SQUARED ERROR}(\mathbf{y}, (\sum_{j=1}^{J} f(\theta_j) F(\theta_j, BG))$

19: **return** PWM $\theta_1, \ldots, \theta_J$

1: **function** $\text{COMPUTEWEIGHT}(\overrightarrow{\theta}, E[\mathbf{g}|BG], \mathbf{y})$

2: **for** $j = 1, \ldots, J$ **do**

3:
$$E[\mathbf{g}|\theta_j] \leftarrow \binom{l}{k} \left(L_{\theta_j} - l + 1\right) P(g|\theta_j)$$

4:
$$F(\theta_j, BG) \leftarrow \left(E[\mathbf{g}|\theta_j] - \frac{L_{\theta_j} - l + 1}{\tilde{L} - l + 1} E[g|BG]\right)$$

5:
$$f\left(\overrightarrow{\theta}\right) \leftarrow \text{ORDINARY LEAST SQUARES}(\mathbf{X} = F(\overrightarrow{\theta}|BG), \mathbf{y})$$

6: **return** $F\left(\overrightarrow{\theta}, BG\right), f\left(\overrightarrow{\theta}\right)$

1: **function** $\text{LAGRANGEALGO}(F(\overrightarrow{\theta}, BG), f(\overrightarrow{\theta}), E[\mathbf{g}|BG], \mathbf{y}, \mathbf{A}, \mathbf{b})$

2:
$$\mathbf{r} \leftarrow \frac{1}{f(\theta_j)} \left(\mathbf{y} - \sum_{q=1, q \neq j}^{J} f(\theta_q) F(\theta_q, BG)\right) + \frac{L_{\theta_j} - l + 1}{\tilde{L} - l + 1} E[\mathbf{g}|BG] - \mathbf{b}$$

3:
$$\mathbf{p}^* \leftarrow (\mathbf{A}^T \mathbf{A})^{-1} \mathbf{A}^T \mathbf{r} + \frac{\left(1 - \mathbb{1}^T (\mathbf{A}^T \mathbf{A})^{-1} \mathbf{A}^T \mathbf{r}\right) (\mathbf{A}^T \mathbf{A})^{-1} \mathbb{1}}{\mathbb{1}^T (\mathbf{A}^T \mathbf{A})^{-1} \mathbb{1}}$$

4: **if** $\mathbf{p}^* \not\succeq 0$ **then**

5: **for** $\forall I \mid I \subset \{A, C, G, T\} \wedge I \neq \emptyset$ **do**

6: **for** $N = 1, ..., |I|$ **do**

7: $p^*_{I(N)} = 0$

8: Remove $N$th column of $\mathbf{A}$

9: $\mathbf{p}^*_I \leftarrow (\mathbf{A}^T \mathbf{A})^{-1} \mathbf{A}^T \mathbf{r} + \frac{\left(1 - \mathbb{1}^T (\mathbf{A}^T \mathbf{A})^{-1} \mathbf{A}^T \mathbf{r}\right) (\mathbf{A}^T \mathbf{A})^{-1} \mathbb{1}}{\mathbb{1}^T (\mathbf{A}^T \mathbf{A})^{-1} \mathbb{1}}$

10: $\mathbf{p}^*_I \leftarrow \min\limits_{\mathbf{p}^*_I \succeq 0} ||\mathbf{A}\mathbf{p}^*_I - \mathbf{r}||$

11: **return** $\mathbf{p}^*$

In line 9 of LAGRANGEALGO, we are assigning the elements $\mathbf{p}^*$ that were not set to zero in line 6.

The primary advantage of gkmPWM over gkmPWMlasso is that it requires no prior knowledge of motifs. As a result, we also do not need to perform regularization. It also needs much less memory to run, since it doesn't need to calculate $F(\mathbf{g}|\theta_j, BG)$ for a large number of PWMs. It does have one weakness, which is that it can get stuck in a local minimum. However, when seeding enough motifs, this problem goes away.

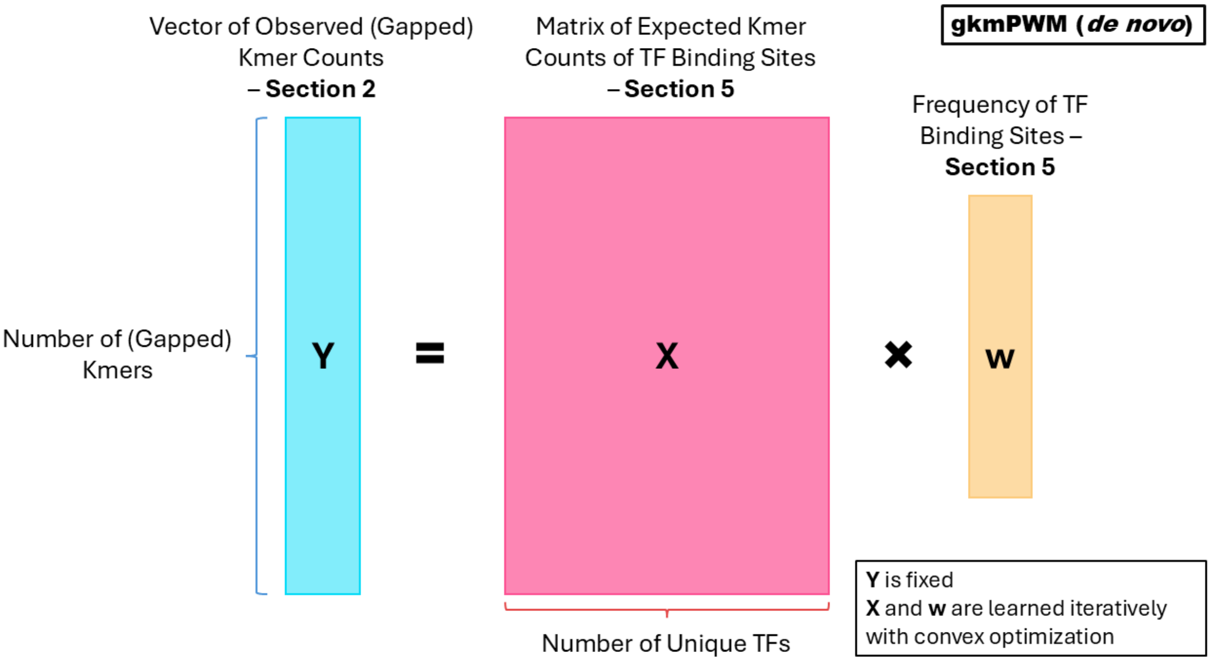

Figure 2: Schematic of gkmPWM regression task. $Y$ is the observed gapped-kmer weight vector from the trained gkm-SVM model. The right hand side, $X \cdot w$, generates the gapped-kmer counts from the PWM model. In this case the regression task finds both the PWM weights, or frequencies, $w$, and simultaneously modifies the columns of the matrix $X$ by changing the probabilities in each PWM model, under the constraints that each probability sums to one and is between zero and one.

### 6 Integrating sequence based models with gkmPWM

Many sequence-based models have been developed to predict regulatory elements. Because multiple TFs bind cooperatively to the same regulatory elements, these models must be capable of learning multiple binding sites simultaneously to achieve high predictive performance. As a result the complexity of the models must be high, making them difficult to biologically interpret. In this section, we will demonstrate how to use gkmPWM and gkmPWMlasso to extract PWM features from support vector machines (gkm-SVM) and other machine learning methods.

We will use our estimate of the expected gapped kmer counts of sequences for regulatory elements $S$ and background DNA $B$.

$$E\left[\mathbf{G}(S)\right] = \sum_{i=1}^{m} P(s_i)\mathbf{G}(s_i) \qquad\qquad E\left[\mathbf{G}(B)\right] = \sum_{i=1}^{m} P(b_i)\mathbf{G}(b_i)$$

To extract features from machine learning models, we will use the models to define $P(s_i)$ and $P(b_i)$ for a given $S$ and $B$ and create an estimate of $E\left[\mathbf{G}(S)\right] - E\left[\mathbf{G}(B)\right]$. We can then run gkmPWM or gkmPWMlasso to learn PWMs.

We begin with a model developed by our lab, gkm-SVM, which uses gapped kmer counts as features to predict regulatory elements. gkm-SVM takes $S$ as the positive class and $B$ as the negative class and learns a linear function to classify sequences. The decision function of the SVM is $h(\mathbf{x=}sign(\mathbf{w}^T\mathbf{x} + b)$. $x$ is the gapped kmer count vector of the input sequence. $w$ is the vector of weights assigned to each gapped kmer, which the SVM learns. Gapped kmers that are predictive of the positive class are given larger positive weights, and gapped kmers that predictive of the negative class are given negative weights. gkm-SVM requires hundreds of thousands of gapped kmers to have high predictive performance, which makes interpreting the weight vector difficult. We will show that we can directly interpret $w$ with gkmPWM. The dual problem of the SVM is a convex optimization problem.

$$
\begin{array}{ll}
\text{maximize} & \sum_i \alpha_i - \frac{1}{2} \sum_i \sum_j \alpha_i \alpha_j y_i y_j \mathbf{x}_i^T \mathbf{x}_j \\
\text{subject to} & 0 \leq \alpha_i \leq C \\
& \sum_i \alpha_i y_i = 0
\end{array}
$$

$\mathbf{x}_i$ is the gapped kmer count vector of training sequence $i$ (like $\mathbf{G}(S_i)$), $y_i$ is class of sequence $i$ (either $-1$ or $1$), and $\alpha_i$ is the Lagrange multiplier of sequence $i$. In terms of these variables, the SVM weight vector is $\mathbf{w} = \sum_i \alpha_i y_i \mathbf{x}_i$. We can split $w$ into positive class ($y_i = 1$) and negative class ($y_i = -1$) parts. Define $\mathbf{1}_A(y)$ as the indicator function, which outputs 1 if $y \in A$ and 0 otherwise.

$$
\mathbf{w} = \sum_i \alpha_i y_i \mathbf{x}_i = \sum_i \mathbf{1}_1(y_i) \alpha_i \mathbf{x}_i - \sum_i \mathbf{1}_{-1}(y_i) \alpha_i \mathbf{x}_i
$$

Note that $\alpha_i$ are all non-negative, which forces positive class sequences to contribute positive or zero values to the weight vector, and opposite for negative class sequences. We will similarly split the second constraint $\sum_i \alpha_i y_i = 0$ as $\sum_i \mathbf{1}(y_i = 1)\alpha_i = \sum_i \mathbf{1}(y_i = -1)\alpha_i$. We define $\rho = \sum_i \mathbf{1}(y_i = 1)\alpha_i = \sum_i \mathbf{1}(y_i = -1)\alpha_i$ and can make estimates for $E\left[\mathbf{G}(S)\right]$ and $E\left[\mathbf{G}(B)\right]$

$$
E\left[\mathbf{G}(S)\right] = \sum_i^m P(s_i)\mathbf{G}(s_i) = \sum_{i|y_i=1} \frac{\alpha_i}{\rho} \mathbf{x}_i
$$

$$
E\left[\mathbf{G}(B)\right] = \sum_i^m P(b_i)\mathbf{G}(b_i) = \sum_{i|y_i=-1} \frac{\alpha_i}{\rho} \mathbf{x}_i
$$

As mentioned earlier, $\mathbf{G}(S_i) = \mathbf{x}_i$. We now define $P(s_i) = \alpha_i/\rho$. $\rho$ is a normalization term that allows us too treat the $\alpha_i$ as probabilities. Therefore, $\mathbf{w} = \rho(E\left[\mathbf{G}(S)\right] - E\left[\mathbf{G}(B)\right])$, which allows us to make a direct interpretation of gkm-SVM with gkmPWM.

We can also extract features from other machine learning models as long as they give a real valued score to each test sequence. Simple estimates of $P(s_i)$ and $P(b_i)$ can be obtained by normalizing the scores appropriately depending on whether they are positive or negative. However, a more preferred method is to derive estimates of the average contribution of each gapped kmer to a positive or negative score. First, if the output of the machine learning method is a probability, it should be mapped to an unbounded score by using the inverse of a logistic function $f(p) = \ln\left(\frac{p}{1-p}\right)$. (The constant term $k$ of $f(x) = \frac{1}{1+e^{-kx}}$ can be ignored since we will normalize later.) We now use support vector regression with gapped kmers (gkmSVR) to learn the contributions of each gapped kmer. We will see that this works just as nicely as gkm-SVM. gkmSVR uses the same features as gkm-SVM, except it learns continuous values $y_i$. Its decision function is also linear $\mathbf{w}^T\mathbf{x} + b$ which tolerates deviations in error up to some $\epsilon$, $|y_i - \left(\mathbf{w}^T\mathbf{x} + b\right)| \leq \epsilon$. It has a very similar dual problem to gkm-SVM, except that there are two Lagrange multipliers per sequence $\alpha_i$ and $\alpha_i^*$.

$$
\begin{array}{ll}
\text{minimize} & \epsilon \sum_i (\alpha_i + \alpha_i^*) + \sum_i y_i(\alpha_i^* - \alpha_i) + \frac{1}{2} \sum_i \sum_j (\alpha_i - \alpha_i^*)(\alpha_j - \alpha_j^*)\mathbf{x}_i^T \mathbf{x}_j \\
\text{subject to} & 0 \leq \alpha_i \leq C \\
& 0 \leq \alpha_i^* \leq C \\
& \sum_i (\alpha_i - \alpha_i^*) = 0
\end{array}
$$

The solution to the weight vector is given by $\mathbf{w} = \sum_i (\alpha_i - \alpha_i^*)\, \mathbf{x}_i$. We can use the same trick from earlier by splitting the sequences into two sets $\{s_i | (\alpha_i - \alpha_i^*) > 0\}$ and $\{s_i | (\alpha_i - \alpha_i^*) < 0\}$. Using the last constraint,

$$
\sum_i \mathbf{1}_{x>0}((\alpha_i - \alpha_i^*))\,(\alpha_i - \alpha_i^*) = \sum_i \mathbf{1}_{x<0}((\alpha_i - \alpha_i^*))\,(\alpha_i^* - \alpha_i)
$$

We can define $\rho = \sum_{i}^{x>0} \mathbf{1}((\alpha_i - \alpha_i^*))\,(\alpha_i - \alpha_i^*)$ and make estimates for $E[\mathbf{G}(S)]$ and $E[\mathbf{G}(B)]$ as

$$E[\mathbf{G}(S)] = \sum_{i}^{m} P(s_i)\mathbf{G}(s_i) = \sum_{i|(\alpha_i - \alpha_i^*)>0} \frac{\alpha_i - \alpha_i^*}{\rho}\mathbf{x}_i$$

$$E[\mathbf{G}(B)] = \sum_{i|}^{m} P(b_i)\mathbf{G}(b_i) = \sum_{i|(\alpha_i - \alpha_i^*)<0} \frac{\alpha_i^* - \alpha_i}{\rho}\mathbf{x}_i$$

We once again have $\mathbf{G}(S_i) = \mathbf{x}_i$ and define $P(s_i) = \frac{|\alpha_i - \alpha_i^*|}{\rho}$. Again, $\mathbf{w} = \rho(E[\mathbf{G}(S)] - E[\mathbf{G}(B)])$. Thus, we still interpret the weight vector of gkmSVR in a similar manner to gkm-SVM.

### 7 Fast algorithms to calculate gapped kmer distributions

In this section, we will show efficient ways to calculate $E[\mathbf{G}(S)] - E[\mathbf{G}(B)]$ and $F(\theta, BG)$. $E[\mathbf{G}(S)] - E[\mathbf{G}(B)]$ are determined by the gapped kmer counts of sequences, and $F(\theta, BG)$ are derived from TFBS and background models.

#### 7.1 Counting gapped kmers in a set of sequences

We begin with a sequence $s$ of length $L$. $s$ contains $L - l + 1$ full kmers (no gaps) of length $l$. Each full kmer contains $\binom{l}{k}$ gapped kmers. First, we create an index list for the set of gapped kmers (create a bijection between $1, ..., \binom{l}{k}$ and the $4^k\binom{l}{k}$ gapped kmers). The index of a gapped kmer is determined 1: by the nucleotides in the ungapped positions and 2: the position of the gaps.

1. We order the gapped kmers by the positions of their gaps. The $4^k$ gapped kmers with the same gaps are contained in a ”block” (e.g. $AAA\text{–}, AAC\text{–}, AAG\text{–}, ..., TTT\text{–}$). The order of the blocks will be discusses later, but for calculating $E[\mathbf{G}(S)] - E[\mathbf{G}(B)]$, the order of the blocks with respect to each other is not important. We then assign each unique block an integer $i$ from $\{0, 1, ..., \binom{l}{k}\}$.

2. Within each block, we order the gapped kmers using base 4 indexing. Since the gaps are the same within the same block, we can ignore the gaps. For the ungapped positions, we define a map $M : \{A, C, G, T\} \rightarrow \mathbb{Z}_4$ where $M(A) = 0 \quad M(C) = 1 \quad M(G) = 2 \quad M(T) = 3$. We then apply $M$ to the ungapped positions to obtain a vector $\mathbf{g}_I \in \mathbb{Z}_4^k$, where the first entry corresponds to the first ungapped position, the second entry corresponds to the 2nd, etc. We take the inner product of $\mathbf{g}_I$ and $[4^0 \;\; 4^1 \;\; ... \;\; 4^{k-2} \;\; 4^{k-1}]$ and add one. In order words, $\mathbf{g}_I$ is the coefficients of the base 4 representation of a unique integer in $\{0, 1, ..., 4^k - 1\}$. For consistency with the rest of the document, We add one to maintain one-indexing to obtain a value in $\{1, ..., 4^k\}$

The index of a given gapped kmer is the sum of the result of 2 and $4^i$ from 1. This completely spans the integers from 1 to $4^k\binom{l}{k}$.

For each full kmer, we create a $4^l$ by $\binom{l}{k}$ matrix, $E$, that stores the indices of the $\binom{l}{k}$ gapped kmers that are contained in the full kmer. The rows index the full kmers using the same transformation in 2 (base 4 indexing). Once this matrix is created, we can apply $M$ from 2 to the entire sequence and map each full kmer to its index. We can then use $E$ to add one to the proper indices in the gapped kmer count vector.

We use this format of indexing for two reasons. First, it's faster than a hashtable. Second, it conveniently works with our next algorithm to get $F(\theta, BG)$.

#### 7.2 Computing the gapped kmer distribution of a PWM

For a given PWM, we take advantage of the fact that the columns are conditionally independent. To generate all expected gapped kmer counts, we apply a series of $k - 1$ tensor multiplications to the columns that correspond to ungapped positions (recall that we can ignore gapped positions for PWMs). We must apply this to all combinations of gapped positions. The expected gapped kmer count vector will be indexed in the same manner as 7.1. Let $p_{ij}$ be an entry in $\theta$ where $i$ is the nucleotide and $j$ is the $j$th ungapped position. We define $\mathbf{t}^j$ recursively, where $\mathbf{t}^1 = [p_{A1} \;\; p_{C1} \;\; p_{G1} \;\; p_{T1}]^T$ and $\mathbf{t}^j = \mathbf{t}^{j-1} \otimes [p_{Aj} \;\; p_{Cj} \;\; p_{Gj} \;\; p_{Tj}]^T$. We arrange $\mathbf{t}^j$ as

$$\mathbf{t}^j = \begin{bmatrix} p_{Aj}\mathbf{t}^{j-1} \\ p_{Cj}\mathbf{t}^{j-1} \\ p_{Gj}\mathbf{t}^{j-1} \\ p_{Tj}\mathbf{t}^{j-1} \end{bmatrix}$$

This preserves the indexing constructed above (base 4 indexing). We apply this recursion for all combinations of gapped positions and concatenate the resulting vectors in the order as in 1. However, unlike in 7.1, we can use the order of the blocks to speed up computation.

Consider two arrangements of ungapped positions: $[1 \;\; 2 \;\; 3 \;\; 4 \;\; 5 \;\; 6]$ and $[1 \;\; 2 \;\; 3 \;\; 4 \;\; 5 \;\; 7]$. The $\mathbf{t}^{j-1}$ are the same for both arrangements until the sixth position. Thus, if we save $\mathbf{t}^5$ from the computation of $\mathbf{t}^6$ $[1 \;\; 2 \;\; 3 \;\; 4 \;\; 5 \;\; 6]$, we only need to apply one tensor multiplication to get $\mathbf{t}^6$ for $[1 \;\; 2 \;\; 3 \;\; 4 \;\; 5 \;\; 7]$. We can index the blocks to minimize the number of multiplications by placing blocks with similar consecutive ungapped positions. For example:

$$\mathbf{t}^j = \begin{bmatrix} 1 & 2 & 3 & 4 & 5 & 6 \\ 1 & 2 & 3 & 4 & 5 & 7 \\ 1 & 2 & 3 & 4 & 6 & 7 \\ 1 & 2 & 4 & 5 & 6 & 7 \\ 2 & 3 & 4 & 5 & 6 & 7 \end{bmatrix}$$

Thus, we use this indexing of the blocks for both 7.1 and 7.2.

To obtain the expected gapped kmer counts of the background, we use brute force the computation over the length of the gapped kmer, $l$. This needs to be computed only once, so despite its lack of efficiency, it does not take much time at all.

#### 7.3 Seeding PWMs for *de novo* motif discovery

Seeding PWMs near their optimal value helps gkmPWM run more quickly and can potentially increase specificity. To accomplish this, gkmPWM uses kmer weights to crudely construct PWMs. Ungapped Kmers are scored using “gkmpredict” from the lsgkm package to obtain their SVM weights (see the gkmPWM github README.md for a tutorial. PWMs for both positive and negative features are seeded.

For PWMs associated with positive features, the kmers are sorted from highest to lowest by their SVM weights. The top kmer is the first seed. Until the desired number of seeds are obtained, the next kmer on the list is evaluated based on its similarity to other seeded kmers. If it is similar to a seeded kmer, which is determined by the number of mismatches of the best alignment, it is assigned to that seed. If it is determined to be different, it becomes the seed for another PWM. Once the number of seeds are reached, PWMs are constructed using the kmers assigned to each seed by merging them based on the optimal alignment. For example, suppose we wish to merge the kmers $AACCTT$ $ACCTTG$ $AAGCTT$ with weights 1, 0.75, 0.5 respectively. These kmers would be aligned as
$AACCTT-$
$-ACCTTG$
$AAGCTT-$
To construct the values of the PWMs, each kmer contributes its kmer weight to each position. This results

in the following PWM

$$
\begin{matrix} A \\ C \\ G \\ T \end{matrix}
\begin{bmatrix}
1+0.5 & 1+0.75+0.5 & 0 & 0 & 0 & 0 & 0 \\
0 & 0 & 1+0.75 & 1+0.75+0.5 & 0 & 0 & 0 \\
0 & 0 & 0.5 & 0 & 0 & 0 & 0.75 \\
0 & 0 & 0 & 0 & 1+0.75+0.5 & 1+0.75+0.5 & 0
\end{bmatrix}
$$

$$
= \begin{matrix} A \\ C \\ G \\ T \end{matrix}
\begin{bmatrix}
1.5 & 2.25 & 0 & 0 & 0 & 0 & 0 \\
0 & 0 & 1.75 & 2.25 & 0 & 0 & 0 \\
0 & 0 & 0.5 & 0 & 0 & 0 & 0.75 \\
0 & 0 & 0 & 0 & 2.25 & 2.25 & 0
\end{bmatrix}
$$

Normalizing the rows yields

$$
\begin{matrix} A \\ C \\ G \\ T \end{matrix}
\begin{bmatrix}
1 & 1 & 0 & 0 & 0 & 0 & 0 \\
0 & 0 & 0.\overline{7} & 1 & 0 & 0 & 0 \\
0 & 0 & 0.\overline{2} & 0 & 0 & 0 & 1 \\
0 & 0 & 0 & 0 & 1 & 1 & 0
\end{bmatrix}
$$

Since these PWMs can extend indefinitely, I only take the columns with which the first kmer that seeded the PWM aligns. In this case, that is $AACCTT$, which means I only take the first 6 columns.

$$
\begin{matrix} A \\ C \\ G \\ T \end{matrix}
\begin{bmatrix}
1 & 1 & 0 & 0 & 0 & 0 \\
0 & 0 & 0.\overline{7} & 1 & 0 & 0 \\
0 & 0 & 0.\overline{2} & 0 & 0 & 0 \\
0 & 0 & 0 & 0 & 1 & 1
\end{bmatrix}
$$

The sorted kmer list is then flipped upside down, and the seeding process is repeated for PWMs for negative features.

We give an example of the PWMs that we seed for GM12878 DHS distal enhancers below.

| N | Motif | R |
|---|---|---|
| 1 | SpiB | 0.92 |
| 2 | PU.1:IRF8 | 0.96 |
| 3 | NF-kappaB | 0.97 |
| 4 | NFkB | 0.86 |
| 5 | JUNB | 0.98 |
| 6 | RUNX1 | 0.86 |
| 7 | IRF:BATF | 0.92 |
| 8 | RUNX1 | 0.90 |
| 9 | EBF1 | 0.97 |
| 10 | OCT-C | 0.96 |
| 11 | RUNX | 0.90 |
| 12 | IRF6 | 0.81 |
| 13 | MEF2A | 0.95 |
| 14 | RUNX1 | 0.83 |
| 15 | TCF11 | 0.74 |
| 16 | ETV4 | 0.76 |
| 17 | Tcfap2e | 0.77 |
| 18 | Lhx5 | 0.71 |
| 19 | CDX4 | 0.71 |
| 20 | STAT5A | 0.67 |
| 21 | Hoxd13 | 0.68 |
| 22 | CP2 | 0.66 |
| 23 | RBPJ | 0.72 |
| 24 | Sox3 | 0.69 |

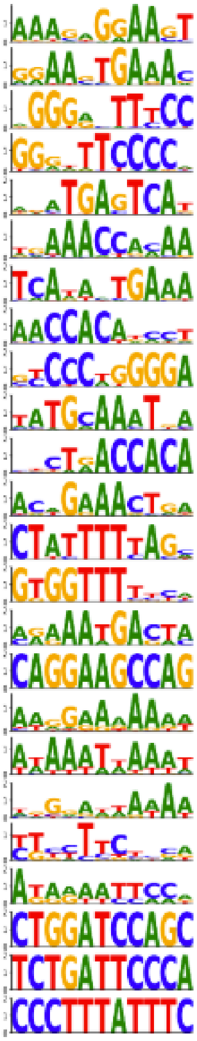

Figure 3: Seeded PWMs for gkmPWM. The gkm-SVM model weights were from GM12878 DNase-seq distal enhancers

The output of gkmPWM de novo is presented below for reference.

| N | Motif | R | W | Z | I |
|---|---|---|---|---|---|
| 1 | PU.1:IRF8 | 0.96 | 0.26 | 9.95 | 0.64 |
| 2 | IRF4 | 0.91 | 0.36 | 9.19 | 0.53 |
| 3 | RUNX | 0.94 | 0.64 | 8.79 | 1.00 |
| 4 | SpiB | 0.95 | 0.25 | 8.68 | 0.54 |
| 5 | NFKB1 | 0.96 | 0.28 | 8.32 | 0.56 |
| 6 | NFkB | 0.83 | 0.21 | 7.91 | 0.30 |
| 7 | BATF | 0.92 | 0.19 | 7.36 | 0.29 |
| 8 | Etv2 | 0.95 | 0.39 | 6.39 | 0.56 |
| 9 | FOS | 0.84 | 0.33 | 5.04 | 0.28 |
| 10 | EBF1 | 0.92 | 0.26 | 4.95 | 0.36 |
| 11 | POU2F3 | 0.96 | 0.32 | 4.88 | 0.46 |
| 12 | RUNX1 | 0.91 | 0.38 | 3.78 | 0.34 |
| 13 | Tbet | 0.81 | 0.41 | 3.57 | 0.35 |
| 14 | IRF2 | 0.73 | 0.27 | 3.47 | 0.22 |
| 15 | Mef2c | 0.94 | 0.53 | 3.04 | 0.40 |
| 16 | Pax8 | 0.76 | 1.00 | 1.98 | 0.55 |
| 17 | ETS1 | 0.73 | -0.96 | -0.81 | 0.55 |
| 18 | SPIB | 0.70 | -0.48 | -1.21 | 0.27 |
| 19 | PRDM1 | 0.63 | -0.45 | -1.48 | 0.23 |
| 20 | Hoxd10 | 0.66 | -0.66 | -1.63 | 0.67 |
| 21 | TEAD | 0.83 | -0.71 | -2.26 | 0.49 |
| 22 | UA3 | 0.83 | -0.51 | -2.83 | 0.54 |
| 23 | NFATC2 | 0.75 | -0.63 | -3.23 | 0.38 |
| 24 | IK2 | 0.70 | -0.43 | -3.24 | 0.32 |

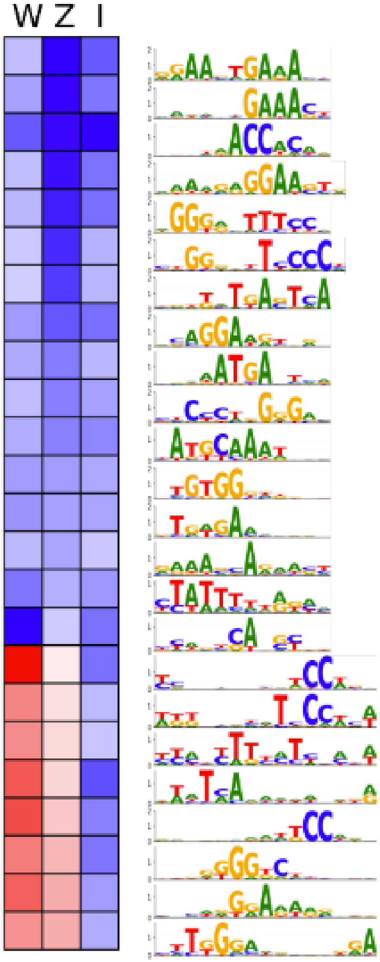

Figure 4: gkmPWM de novo motifs for GM12878 DNase-seq distal enhancers

### 8 Mapping TFBSs to sequences at nucleotide resolution using features from gkm-SVM/SVR

In this section, we provide a detailed overview of our methods to map TFBSs to precise locations within sequences using sequence features from gkm-SVM. While the motifs from gkmPWM can be utilized with current PWM-based methods (such as PWM scanning), there are a couple advantages to using kmer based machine learning sequence models for motif mapping.

1. Identifying segments of a sequence that have predictive power can help reduce the number of false positives.
2. The nucleotide position independence of PWMs may not hold for some TFs. gkm-SVM can learn these as long as the distance between position dependent nucleotides falls within the length of a gapped kmer.
3. because of the high AUROC of our gkm-SVM trained models, in practice all ATAC-seq and DNase-seq peaks get multiple non-overlapping TFBS predictions. In other words, weak binding motifs that do not occlude stronger sites are predicted, which is exactly how we expect cooperative binding to contribute to the

cell-specific activity of enhancers. This method thus makes combinations of TFBS predictions in each high scoring DNase-seq or ATAC-seq peak.

Since gkm-SVM scores gapped kmers (and thereby full ungapped kmers by summing the scores of the contained gapped kmers), we chose a kmer based framework. The model will begin at the first kmer in the sequence, move in steps of 1 bp, and identify which segments of sequence 1) have high predictive power from gkm-SVM (i.e. high gkm-SVM kmer weight) and 2) fit a motif from gkmPWM. Kmer scores from gkm-SVM can be a bit noisy when plotted along a sequence, and thus adding an additional constraint that the sequence is a good fit to a PWM reduces deltaSVM false positives. The Markov chain is an ideal structure for this purpose. We can propagate through the sequence and assign each kmer to a background or specific TF state. This requires defining two probability scores, one for background vs. motif, and one for each TF motif in the non-background state.

The motivation for this section is to assign TFBS locations within specific CREs at nucleotide resolution. One approach is to use the PWMs learned from gkmPWM and to perform motif scans. This requires a cut-off score for each motif to determine binding versus not binding, which is not a trivial task. An alternative is to use sequence-based model features to identify nucleotides predictive of regulatory activity. However, gkm-SVM assigns weights to gapped kmers, so instead of working with single nucleotides, we work with ungapped kmers. We can define the ungapped kmer score as the sum of the weights from the gapped kmers contained in a given kmer. Also, we can define a straight-forward bijection between single nucleotides in a sequence to the kmers of length $l$ in that sequence, allowing us to work with objects that are more convenient for gkm-SVM.

#### 8.1 Converting gkm-SVM gapped kmer weights to kmer probabilities

We use the gkm-SVM weight vector to identify high scoring regions of the sequence, and insert the best TF model into that position. The first step is to make a kmer probability distribution using a gkm-SVM model. The bulk of the distribution of the gapped kmer weights is approximately normal, with an informative high weight tail. Likewise, the kmer weight distribution is approximately normal. Once again, the ungapped kmer weight is the sum of the weights of gapped kmers that are contained in the ungapped kmer. Each kmer weight is transformed into a probability by fitting a Gaussian model to the ungapped kmer weight distribution and taking the cumulative distribution as the probability of a kmer contributing to regulatory activity.

Specifically, we can obtain the ungapped kmer weight distribution/vector by running gkmpredict. For details, please see Generating weight files for deltaSVM section of lsgkm README (https://github.com/Dongwon-Lee/lsgkmgenerating- weight-files-for-deltasvm).

Since we will only be working with the ungapped kmer weight vector, we will denote it as $\mathbf{w}$, with mean $\mu$ and standard deviation $\sigma$. The kmer distribution of weights closely follows a normal distribution $\mathcal{N}(\mu, \sigma)$. For a given sequence $s$ of length $L$, there are $L - l + 1$ kmers of length $l$. From left to right, denote the $xth$ kmer as $s(x)$. Then the probability of kmer $s(x)$ having predictive power of the positive set is defined to be

$$p(s(x)) = \frac{1}{\sqrt{2\pi}\sigma} \int_{-\infty}^{\mathbf{w}(s(x))} e^{-\frac{(a-\mu)^2}{2\sigma^2}} da$$

Therefore, the probability of kmer $s(x)$ having predictive power of the negative set is $1 - p(s(x))$. A Markov Chain with just this term would classify all kmers with $p(s(x)) > 0.5$ to be a positive regulator. Thus, we need to ensure consecutive kmers with high $p(s(x))$ fit a gkmPWM motif that was trained on the same gkm-SVM models used for $\mathbf{w}$. The rest of this section will show how to find the best combination of PWM alignments within a sequence.

#### 8.2 Finding the best kmer alignment to PWMs

We call each gkmPWM motif $\theta_i$. From section 3, we showed how to break up a PWM $\theta_i$ into subPWMs of length $l$, which we will call $\phi_{i,j}$.

The range of the kmer probability distribution from a PWM depends on the information content. For example, a PWM with only ones and zeros yields a distribution that ranges from 0 to 1, and a completely flat PWM can only yield a distribution with value $(1/4)^l$. This is not a problem when working with one PWM at a time, but it does complicate comparisons of kmer probabilities between two or more PWMs. For example, when working with PWMs of constant length, short PWMs with length $< l$ need to be extended by adding flat columns right and left side. A longer PWM that doesn't need to be extended will normally have much more information than the shorter PWMs. Therefore, fitting PWMs to kmers requires normalization. Using the example from Section 3:

$$
\theta = \begin{matrix} A \\ C \\ G \\ T \end{matrix} \begin{bmatrix} 0.2 & 0.1 & 0.1 & 1 & 0.1 \\ 0.2 & 0.7 & 0.8 & 0 & 0 \\ 0.3 & 0.1 & 0 & 0 & 0 \\ 0.3 & 0.1 & 0.1 & 0 & 0.9 \end{bmatrix}
$$

The max normalized matrix $\overline{\theta}$ would be (divide each column by the largest number in that column):

$$
\overline{\theta} = \begin{matrix} A \\ C \\ G \\ T \end{matrix} \begin{bmatrix} 0.\overline{6} & 0.\overline{142857} & 0.125 & 1 & 0.\overline{1} \\ 0.\overline{6} & 1 & 1 & 0 & 0 \\ 1 & 0.\overline{142857} & 0 & 0 & 0 \\ 1 & 0.\overline{142857} & 0.125 & 0 & 1 \end{bmatrix}
$$

To systematically map kmers to PWMs, we must overcome another hurdle. The lengths of the PWMs are typically not the same length as the length of the kmer with which we are working. There are two cases: 1. the length of the PWM is less than $l$, and 2. the length of the PWM is greater than $l$. For case 1, we simply add columns of flat distributions to the flanks of a PWM until we get a PWM of sufficient length. For case 2, we must break the PWM down into subPWMs of length $l$ as we did in Section 3. Using the same example and $l = 4$

$$
\overline{\phi_1} = \begin{matrix} A \\ C \\ G \\ T \end{matrix} \begin{bmatrix} 0.\overline{6} & 0.\overline{142857} & 0.125 & 1 \\ 0.\overline{6} & 1 & 1 & 0 \\ 1 & 0.\overline{142857} & 0 & 0 \\ 1 & 0.\overline{142857} & 0.125 & 0 \end{bmatrix}
\qquad
\overline{\phi_2} = \begin{matrix} A \\ C \\ G \\ T \end{matrix} \begin{bmatrix} 0.\overline{142857} & 0.125 & 1 & 0.\overline{1} \\ 1 & 1 & 0 & 0 \\ 0.\overline{142857} & 0 & 0 & 0 \\ 0.\overline{142857} & 0.125 & 0 & 1 \end{bmatrix}
$$

Note: In practice, short PWMs are padded to be longer than $l$, so they will also need to be broken down into subPWMs. For example, take $l = 11$ and the motif GATAA. The kmers beginning and ending with $GATAA$ ($GATAANNNNNN$ and $NNNNNNGATAA$) will both have high weights. Thus, the PWM should be extended by 6 columns on each side to ensure those two types of kmers can be assigned to the PWM. This results in a $6 + 5 + 6 = 17$ length PWM, which requires $17 - 11 + 1 = 7$ subPWMs. Additionally, long motifs such as SPI1 and CTCF can have kmers that only partially overlap the motif, but still have somewhat high weights. Thus, even PWMs with length greater than $l$ are extended as well (default for mapTF is to extend at least 4 columns).

#### 8.3 Dynamic programming to find the best alignment

In this section, we will describe a dynamic programming method to find the best alignment of kmers to PWMs. This is not quite a hidden Markov model, but the algorithm to find the best alignment can be considered in the class of Viterbi algorithms.

After the processing in the previous section, each normalized PWM $\overline{\theta_i}$ will have a collection of subPWMs $\overline{\phi_{i,j}}$, where $i$ is the PWM it belongs to and $j$ is the index of its appearance in $\overline{\theta_i}$ from left to right. Define $N$ to be the total number of $\overline{\theta_i}$, and $L_i$ to be the number of subPWMs contain in $\overline{\theta_i}$. We now need to define the states, and the possible transitions. The states are defined by all possible $\overline{\phi_{i,j}}$ (for a total of $\sum_{i=1}^{N} L_i$

and a background state (no motif). To initialize, the leftmost kmer can enter any of the subPWMs $\overline{\phi_{i,1}}$, which is the start of a PWM, or the background state. If a kmer is in state $\overline{\phi_{i,j}}$, with $j \neq L_i$, it can only transition to the next subPWM $\overline{\phi_{i,j+1}}$. If a kmer is in the background state or a $\overline{\phi_{i,L_i}}$ state (at the end of a PWM), it can enter the background or one of the $\overline{\phi_{i,1}}$ states. In other words, a kmer can only enter a PWM state at the beginning of the PWM, and if it is in a subPWM state, the next kmer must enter the adjacent subPWM state until reaching the end of the PWM.

We will now define permissible transitions. We use a normalized PWM score for each kmer by summing the PWM scores of the gapped kmers contained in $s(x)$ (from Section 3). For each $\overline{\phi_{i,j}}$, we first define a function $f(s(x)|\overline{\phi_{i,j}})$ to be

$$f(s(x)|\overline{\phi_{i,j}}) = \sum_{g \in s(x)} P(g|\overline{\phi_{i,j}})$$

$P(g|\overline{\phi_{i,j}})$ is calculated just like $P(g|\phi_1)$ in Section 3, except with the maximum normalized columns (we will demonstrate with an example later).

To normalize this ungapped kmer PWM score to the interval $[0, 1]$, we translate all scores to set the minimum value at zero, and then normalize by the max value. The minimum and maximum values are defined over all possible ungapped kmers $u$, not just the kmers restricted to $s$.

$$M(s(x)|\overline{\phi_{i,j}}) = \frac{f(s(x)|\overline{\phi_{i,j}}) - \min f(u|\overline{\phi_{i,j}})}{\max f(u|\overline{\phi_{i,j}}) - \min f(u|\overline{\phi_{i,j}})}$$

Note that this is a probability of matching the PWM, not a probability of generating the kmer. A perfect match ($M(s(x)|\overline{\phi_{i,j}}) = 1$) is only possible if $s(x)$ aligns with the maximum values at each position. The worst match, where the nucleotides align with the lowest values at each column, are sent to zero. The probability of matching rather than generating the kmer is used because we already use a probability score for having regulatory activity $p(s(x))$. We will demonstrate this with an example. Let's suppose we want to calculate $M(ACAA|\overline{\phi_1})$.

$$\overline{\phi_1} = \begin{matrix} A \\ C \\ G \\ T \end{matrix} \begin{bmatrix} 0.\overline{6} & 0.\overline{142857} & 0.125 & 1 \\ 0.\overline{6} & 1 & 1 & 0 \\ 1 & 0.\overline{142857} & 0 & 0 \\ 1 & 0.\overline{142857} & 0.125 & 0 \end{bmatrix}$$

We first need to calculate $\max f(u|\overline{\phi_1})$ and $\min f(u|\overline{\phi_1})$. Any kmer that aligns with the maximum value at each column can be used ($GCCA$ or $TCCA$). Assuming we are working with an ungapped kmer of length 4 and gapped kmer of length 3:

$$\begin{aligned}
\max f(u|\overline{\phi_1}) &= f(GCCA|\overline{\phi_1}) \\
&= P(GCC-|\overline{\phi_1}) + P(GC-A|\overline{\phi_1}) + P(G-CA|\overline{\phi_1}) + P(-CCA|\overline{\phi_1}) \\
&= \frac{(1)(1)(1)}{4} + \frac{(1)(1)(1)}{4} + \frac{(1)(1)(1)}{4} + \frac{(1)(1)(1)}{4} \\
&= 1
\end{aligned}$$

Likewise, any kmer that aligns with the minimum values at each column can be used. We will use $AAAC$.

$$\begin{aligned}
\min f(u|\overline{\phi_1}) &= f(AAAC|\overline{\phi_1}) \\
&= P(AAA-|\overline{\phi_1}) + P(AA-C|\overline{\phi_1}) + P(A-CA|\overline{\phi_1}) + P(-AAC|\overline{\phi_1}) \\
&= \frac{(0.\overline{6})(0.\overline{142857})(0.125)}{4} + \frac{(0.\overline{6})(0.\overline{142857})(0)}{4} + \frac{(0.\overline{6})(0.125)(0)}{4} + \frac{(0.\overline{142857})(0.125)(0)}{4} \\
&= 0.00113378684
\end{aligned}$$

To find $f(ACAA|\overline{\phi_1}$,

$$
\begin{aligned}
f(ACAA|\overline{\phi_1}) &= P(ACA-|\overline{\phi_1}) + P(AC-A|\overline{\phi_1}) + P(A-AA|\overline{\phi_1}) + P(-CAA|\overline{\phi_1}) \\
&= \frac{(0.\overline{6})(1)(0.125)}{4} + \frac{(0.\overline{6})(1)(1)}{4} + \frac{(0.\overline{6})(0.125)(1)}{4} + \frac{(1)(0.125)(1)}{4} \\
&= 0.23958333333
\end{aligned}
$$

We can now calculate $M(ACAA|\overline{\phi_1})$,

$$
\begin{aligned}
M(ACAA|\overline{\phi_{i,j}}) &= \frac{f(ACAA)|\overline{\phi_{i,j}}) - \min f(u|\overline{\phi_{i,j}})}{\max f(u|\overline{\phi_{i,j}}) - \min f(u|\overline{\phi_{i,j}})} \\
&= \frac{0.23958333333 - 0.00113378684}{1 - 0.00113378684} \\
&= 0.23872020431
\end{aligned}
$$

Finally, we define the probability of a kmer being in state $ij$ as $P(s(x)|\overline{\phi_{i,j}})$. This is simply the product of having regulatory activity $p(s(x))$ with the probability of matching $\phi_{i,j}$, , $M(s(x)|\overline{\phi_{i,j}})$.

$$P(s(x)|\overline{\phi_{i,j}}) = p(s(x))M(s(x)|\overline{\phi_{i,j}})$$

Recall that transitions between $\phi_{i,j}$ and $\phi_{i,j+1}$ are forced, Thus the probability of matching the whole PWM is $\sum_{j=1^{L_i}} p(s(x+j-1))M(s(x+j-1)|\overline{\phi_{i,j}})$. In order for that stretch of kmers to be assigned to that PWM, $\sum_{j=1^{L_i}} p(s(x+j-1))P(s(x+j-1)|\overline{\phi_{i,j}})$ must be greater than the scores over all other paths.

For a given sequence, we want to map kmers to PWMs using this Markov chain. We can use the Viterbi algorithm, a dynamic programming method for calculating the optimal path. We need to calculate the probability of the best path up to $x$ ending at some state. Call this probability $v(x, \phi_{i,j})$ for paths ending in a PWM state. For paths ending in the background, we call it $v(x, BG)$. We need to save $v($ for a total of $1 + \sum_{i=1}^{N} L_i$ states. Call this vector $V(x = 1, \{\phi_{i,j}, BG\})$.

Initialization: Starting at $x = 1$, we define $v(1, \phi_{i,j})$ as $P(s(1)|\overline{\phi_{i,j}})$ . We define $v(1, BG)$ as $P(s(1)|BG) = 1 - p(s(1))$.

Calculating the probability vector up to $x$. $V(x, \{\phi_{i,j}, BG\})$ and the path vector $\pi(x, \{\phi_{i,j}, BG\})$; To get $V(x, \{\phi_{i,j}, BG\})$, we only need information from $V(x-1, \{\phi_{i,j}, BG\})$, since the state at $x$ is dependent only on the previous state $x-1$. For $\phi_{i,j}$ with $j \neq 1$, the transition is forced from $\phi_{i,j-1}$. For the remaining states $(BG, \phi_{i,1})$, we need to find the maximum value of $V(x-1, \{\phi_{i,j}, BG\})$ where $j = L_i$ for any $i$, or BG. This is because we are free to enter a PWM or the background if we are at the end of PWM or in the background. This max value is selected to create $V(x, \{\phi_{i,1}, BG\})$, and it's index in $V(x-1, \{\phi_{i,j}, BG\})$. We store these indices in the vector $\pi((x, \{\phi_{i,L_i}, BG\})$. For all the remaining subPWM states, where $j/neq1$, there is only one permissible transition, so $\pi(x, \{\phi_{i,j}, BG\})$ can only point to the previous subPWM.

Finding the optimal path: Once $x$ reaches the end of the sequence, we backtrack to find the optimal path with $\pi(x, \{\phi_{i,j}, BG\})$ starting with the state that produced the maximum value in $V(x = end, \{\phi_{i,j}, BG\})$.

We now have a path that aligns subPWMs to the sequence of interest. It is straightforward to convert the alignment of kmers to the alignment to single nucleotides. There is one final (optional) step to ensure quality of the alignments.

#### 8.4 Filtering with variant effects

mapTF will calculate deltaSVM variant effect scores from the ungapped kmer weight vector $\mathbf{w}$ in subsection 8.1. It compares these scores to the estimated scores from the aligned PWMs for every variant within the alignment. The only variants that are considered are ones that overlap the original PWM and not the ones that overlap the columns that were added in the flanks in section 8.2. The total number of variants within a PWM is 3 times the number of columns. For a given nucleotide $b$ (for base pair), in $s$ that is mapped to a PWM $\theta$. Because $b$ can lie on the edges of $\theta$, we add $l-1$ flat columns to the flanks of $\theta$, which we call $\theta_e$. Now, there are guaranteed to be $l$ subPWMs $\{\phi_1, \phi_2, ..., \phi_l\}$ that overlap $\theta_e$. There are $l$ kmers that overlap $b$. Denote these kmers as $\{s(x), s(x+1), ..., s(x_l-1)\}$. When we induce a variant $b \rightarrow \tilde{b}$, these kmers will change to $l-1$, which we call $\{\tilde{s}(x), \tilde{s}(x+1), ..., \tilde{s}(x_l-1)\}$. Define the function $f(u|\phi_i)$ from section 8.2 similarly, except that we are using the unnormalized subPWM (from section 3). The estimated variant effect of $b \rightarrow \tilde{b}$ is defined as

$$\sum_{j=0}^{l-1} f(\tilde{s}(x+j)|\phi_{j+1}) - \sum_{j=0}^{l-i} f(s(x+j)|\phi_{j+1})$$

One may wonder why we do not just use traditional way of estimating PWM variants (subtract the PWM scores of the alternate and the reference. This is to keep the method to estimate variant effects consistent with the gapped kmer kernel in gkm-SVM. Once all variants are obtained, their Pearson correlation with deltaSVM scores is calculated. If the correlation isn't above some threshold (0.6 is default), then that alignment is removed.
